# ANKRD17 mediates widespread nascent polypeptide–dependent mRNA decay (NPMD)

**DOI:** 10.64898/2026.12.12.773547

**Authors:** Charlie Y. Shi, Arash Latifkar, David P. Bartel, Michael E. Greenberg

**Affiliations:** Department of Neurobiology, Harvard Medical School, Boston, MA, USA; Howard Hughes Medical Institute, Cambridge, MA, USA; Department of Biology, Massachusetts Institute of Technology, Cambridge, MA, USA; Whitehead Institute for Biomedical Research, Cambridge, MA, USA

## Abstract

Translation influences the decay of many mRNAs. For Fos, whose transcript has one of the shortest half-lives among mammalian mRNAs, this translation-dependent decay was previously attributed to a nucleotide-sequence determinant in its coding region. Here, we show that this determinant is instead encoded in the nascent polypeptide. A genome-wide CRISPR screen and biochemical capture of factors associated with the translating Fos mRNA reveal involvement of ANKRD17 in this decay pathway. This ankyrin-repeat protein, whose heterozygous loss causes Chopra–Amiel–Gordon syndrome, engages the FOS nascent polypeptide as it emerges from the ribosome and recruits the CCR4–NOT deadenylase complex to promote decay of the associated transcript. Hundreds of mRNAs are clients of this pathway, although mRNAs encoding secreted and ER proteins are disfavored. Accordingly, targeting nascent FOS to the ER by appending a signal sequence protects its mRNA from ANKRD17-mediated decay. Thus, ANKRD17-mediated nascent polypeptide–dependent mRNA decay (NPMD) is a broadly acting mechanism of mRNA decay wherein the sequence and accessibility of a nascent protein modify the lifetime of its message.

## Introduction

The timing and duration of gene expression shape how cells acquire their identities during development and how they respond to their environment [1, 2]. Growth factor signaling in fibroblasts and neuronal activity both trigger rapid expression of immediate-early genes [3–5]. In the hippocampus, for example, transcription factors induced in this early wave support spatial learning and memory [5]. One such factor is encoded by *Fos*, whose transient expression in serum-stimulated mouse fibroblasts reflects both a brief pulse of transcription [6] and an mRNA half-life of about 15 minutes [7]. *Fos* mRNA, among the shortest-lived of more than 8,000 transcripts surveyed [8], has long served as a model for rapid mRNA decay [7, 9].

Studies of human *FOS* mRNA identified two signals for its rapid decay—an AU-rich element (ARE) in the 3′ untranslated region (UTR) and a coding-region determinant (CRD) [7, 10]. The presence of the CRD explained why an expressed *FOS* transcript remained short-lived after deletion of the ARE [7]. Indeed, the full *FOS* coding region, like the ARE, was sufficient to direct rapid poly(A) tail shortening and decay of an otherwise stable β-globin reporter [7, 9].

Unlike the ARE, the CRD lost its destabilizing activity when translation of the reporter was selectively inhibited [11]. This dependence on translation raised the question of whether the signal for decay resided in the RNA or in the nascent polypeptide it encoded. A precedent for the latter possibility comes from studies of tubulin autoregulation, which mapped a signal for mRNA decay to the first four amino acids of nascent β-tubulin [12, 13]. When soluble tubulin is in excess, TTC5 recognizes this tetrapeptide as it emerges from the ribosome and recruits the CCR4–NOT deadenylase complex through the adaptor SCAPER, initiating decay of the mRNA being translated [14, 15].

Earlier studies of *FOS*, however, favored recognition of the RNA. In β-globin reporters bearing all or part of the *FOS* coding region, a +1 frameshift substantially altered the encoded polypeptide while leaving both the RNA sequence and the rate of decay largely unchanged. This result was taken to suggest that the native polypeptide was dispensable for CRD activity in those reporters [16]. To explain why translation was nevertheless required, subsequent studies proposed that a passing ribosome disrupts an mRNA-bound protein complex linking the CRD to the poly(A) tail, thereby triggering deadenylation [17, 18]. Here we revisited the mechanism of CRD-mediated *Fos* destabilization and uncovered a widespread phenomenon of nascent polypeptide–dependent mRNA decay (NPMD).

## Results

### Translation accelerates the decay of *Fos* mRNA

We first asked whether ongoing translation contributes to the rapid decline in endogenous *Fos* mRNA after serum stimulation. Like other immediate-early genes (IEGs), *Fos* can be induced without new protein synthesis [19, 20], allowing us to inhibit translation from the outset. We used RNA-seq to follow the response of mouse NIH-3T3 fibroblasts to serum alone or in the presence of either emetine or anisomycin, two inhibitors of translation elongation (Fig. S1A). With serum alone, *Fos* mRNA rose 87-fold by 30 min, the largest increase among the 169 IEGs we identified (Methods). From 30 min to 4 h, *Fos* mRNA fell nearly to baseline in these cells but rose a further fourfold with emetine and ninefold with anisomycin (Fig. S1B). This superinduction of *Fos* [21] has been attributed both to prolonged transcription and to slower decay of its mRNA [22, 23].

To examine decay directly, we blocked transcription with actinomycin D (ActD) 30 min after serum stimulation and estimated apparent decay rates from log-linear fits to RNA abundance over the next 90 min (Methods). Adding anisomycin at shutoff reduced the apparent decay rate of *Fos* mRNA about 21-fold, from 2.73 to 0.13 h^−1^. Anisomycin also stabilized other RNAs to varying extents, in agreement with earlier studies of translation elongation inhibitors [3, 23, 24, 25, 26]. In particular, the median decrease in apparent decay rate was 0.45 h^−1^ for the 80 IEGs with decay measurements, compared with 0.15 h^−1^ for other protein-coding genes and 0.03 h^−1^ for long noncoding RNAs (Fig. S1C).

Rapid poly(A)-tail shortening precedes degradation of the *Fos* mRNA body [9, 10], and mRNAs whose tails shorten more rapidly tend to have shorter lifetimes in mouse fibroblasts [27]. We therefore asked whether the pronounced stabilization of IEG mRNAs by anisomycin was accompanied by slower deadenylation. In the 30 min after shutoff, the median poly(A)-tail length across the 93 IEGs with sufficient tail reads fell from 166 to 88 nt with ActD alone but only to 129 nt with ActD plus anisomycin (Fig. S1D, left). When we compared median tail lengths gene by gene, anisomycin had a greater effect on IEGs than on late-response genes (LRGs) or other protein-coding genes (Fig. S1D, right). Together, the decay and tail measurements suggest that ongoing translation promotes deadenylation of IEG mRNAs and may thereby hasten their decay.

Because anisomycin inhibits translation throughout the cell, we next asked whether selectively reducing translation of an mRNA bearing the *FOS* coding region would also slow its decay. In the stably integrated BFB reporter, β-globin untranslated regions flank the coding exons and intervening introns of human *FOS* [7, 9, 28]. This arrangement isolates CRD activity from that of the native 3′-UTR ARE. The control reporter BBB carries the β-globin coding region between the same UTRs (Fig. S1E). The native *FOS* promoter drove transcription of both reporters. To generate a pulse of each mRNA, we added serum to starved fibroblasts and blocked transcription 45 min later with ActD. Three hours after shutoff, nearly all of the BBB mRNA but only about 4% of the BFB mRNA remained (Fig. S1F). To inhibit translation initiation on BFB mRNA, we introduced a hairpin into its 5′ UTR. The hairpin reduced ribosome loading (Fig. S1G) and largely prevented the rapid decay of BFB mRNA (Fig. S1F), in agreement with earlier studies [11, 18].

Earlier studies implicated two parts of the *FOS* coding region in rapid mRNA decay. Deleting exon 2 slowed decay in one reporter [28], as did removing the first 87 nt of the central CRD in another [29]. To compare the two deletions directly, we removed exon 2 in BFBΔ2 and the mapped 87-bp segment of exon 3 in BFBΔ3 (Fig. 1A). Sequencing of BFBΔ3 cDNA showed that most transcripts skipped exon 3 altogether, joining exon 2 directly to exon 4 (Methods). Both mutant mRNAs declined more slowly than wild-type (WT) BFB mRNA. The larger effect in BFBΔ3 (Fig. 1B) led us to focus on exon 3, which encodes the entire basic DNA-binding domain of FOS and the first three residues of its leucine zipper [30].

**Figure 1.**
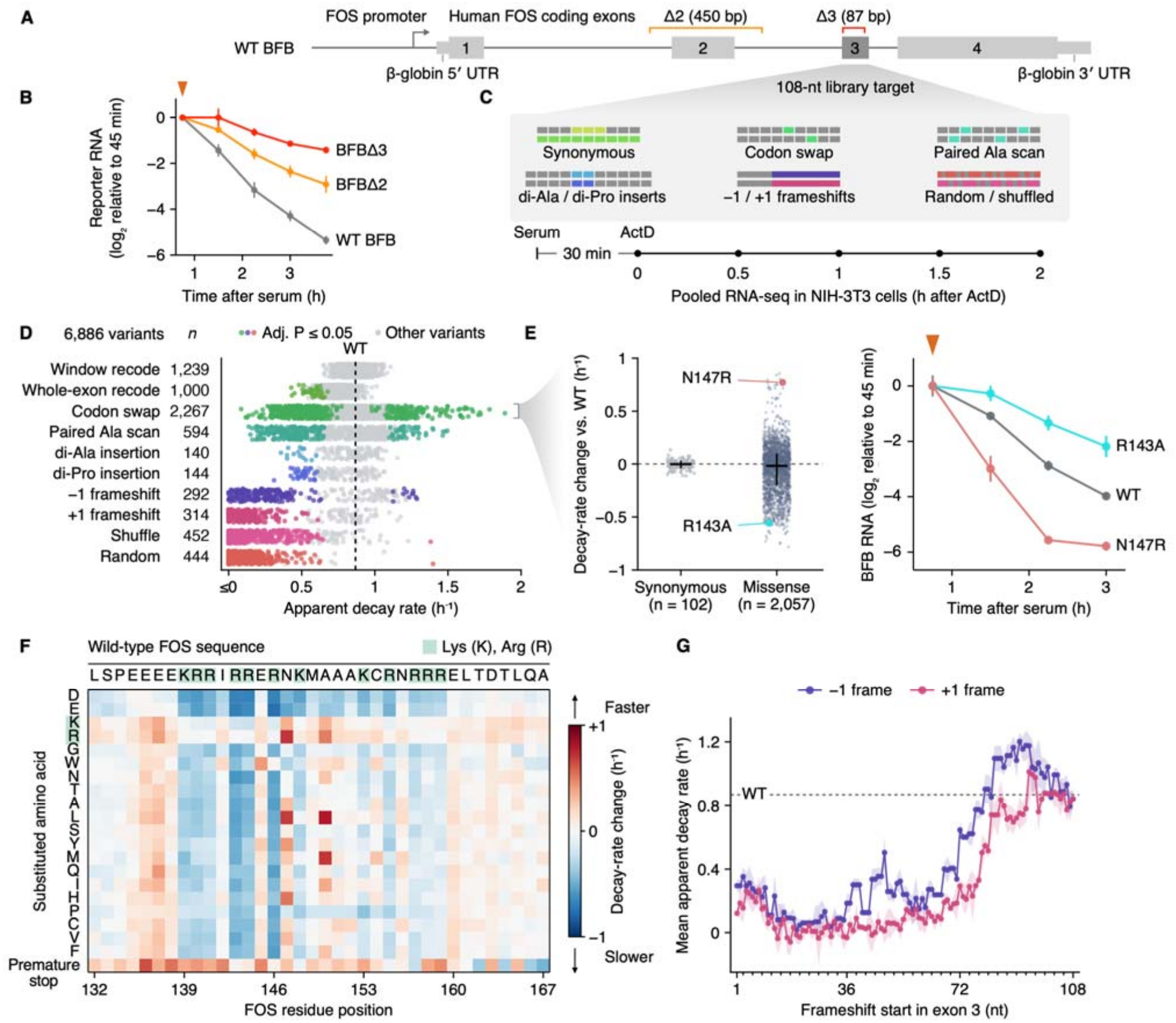
Basic residues encoded by *FOS* exon 3 accelerate reporter mRNA decay. **(A)** In wild-type (WT) BFB, the human *FOS* promoter drives transcription of the four *FOS* coding exons flanked by human β-globin 5′ and 3′ untranslated regions. Brackets mark the deletions. BFBΔ2 lacks exon 2 (252 bp) and flanking intronic sequence (450 bp total). BFBΔ3 lacks 87 of the 108 bp of exon 3. **(B)** WT BFB, BFBΔ2 and BFBΔ3 were expressed separately. All three lack the native *FOS* 3′ UTR. Total reporter RNA was measured by RT–qPCR every 45 min after serum stimulation and normalized to *Malat1* and each reporter’s 45-min value within each harvest. The orange arrow marks the addition of actinomycin D (ActD) 45 min after serum stimulation. Points and bars show the mean and SEM of log_2_ relative RNA abundance (*n* = 3 biological replicates). **(C)** The pooled BFB library contained variants spanning all 108 nt of exon 3 (FOS residues 132–167). NIH-3T3 cells received ActD 30 min after serum stimulation. RNA was sequenced at shutoff and 0.5, 1, 1.5 and 2 h later. For each variant, the apparent decay rate was estimated as the negative slope of ln(spike-normalized RNA abundance) against time. **(D)** Apparent decay rates of 6,886 variants. *n* denotes the number of variants plotted in each class. Each sequence is counted once. The dashed line marks WT (0.868 h^−1^). Of 6,885 non-WT variants, 2,009 decayed more slowly and 211 faster than WT (Benjamini–Hochberg adjusted *P* ≤ 0.05). These variants are colored by design class. Other points are gray. The 198 negative mean rates are plotted at zero (≤0). The codon-swap row includes WT, the 2,159 substitutions in E and 107 variants with a premature stop codon. **(E)** (Left) Changes in apparent decay rate for 102 synonymous and 2,057 missense single-codon substitutions, calculated relative to WT within each culture and then averaged. Black marks show the median and interquartile range across designs. (Right) Time courses for WT BFB and the two highlighted variants, R143A and N147R (*n* = 1 biological replicate per reporter). ActD was added 45 min after serum stimulation (orange arrow). Reporter RNA was normalized to *Malat1* and each construct’s 45-min value. Bars show 95% technical intervals from duplicate RT–qPCR wells, with the baseline held fixed. **(F)** At each position, changes in apparent decay rate relative to WT were averaged across codons for each amino acid and separately across premature stop codons. Mint marks lysine and arginine in the WT sequence above the heatmap. Positive values indicate faster RNA loss. **(G)** Apparent decay rates by start position of −1 and +1 frameshifts in exon 3. Lines and shading show the mean and sample SD across distinct designs for each reading frame and position. A sequence compatible with more than one frameshift start position was counted at each such position. The dashed line marks WT.

Earlier work in mouse fibroblasts implicated the CCR4–NOT deadenylase complex in the decay of a β-globin reporter carrying the 87-nt segment of exon 3 deleted in BFBΔ3 [18]. To ask whether decay of intact BFB mRNA also depended on CCR4–NOT, we fused a degron to the complex’s scaffold subunit, CNOT1. Addition of dTAG-13 then targeted CNOT1 for rapid proteasomal degradation [31]. In serum-stimulated fibroblasts, CNOT1 depletion largely prevented the loss of WT BFB mRNA after transcriptional shutoff but had little effect on BFBΔ3 mRNA (Fig. S1H). Endogenous *Fos* mRNA was also stabilized (Fig. S1I), consistent with the effect of CNOT1 depletion in human cells [32]. Because BFB mRNA decay depends on translation, we compared ribosome loading on the three mRNAs in control and CNOT1-depleted cells. Two hours after serum stimulation, a larger fraction of both WT BFB and endogenous *Fos* mRNAs sedimented with heavy polysomes in CNOT1-depleted cells than in controls. BFBΔ3 mRNA was already concentrated in these fractions in control cells, and its distribution changed little upon CNOT1 depletion (Fig. S1J). Thus, exon 3 promotes CNOT1-dependent decay of BFB mRNA and limits its accumulation on heavy polysomes.

The RNA-binding protein CSDE1 had been proposed to link exon 3 of *FOS* mRNA to the decay machinery [17, 18]. CSDE1 bound the 87-nt segment in vitro, and its depletion modestly slowed decay of the β-globin reporter carrying that segment [18]. When we targeted *Csde1* by CRISPR interference in our fibroblasts, however, intact BFB mRNA still declined rapidly, as it did in control cells (Fig. S1N). How exon 3 coupled translation to decay thus remained unclear.

### Basic residues encoded by *FOS* exon 3 promote mRNA decay

The increased stability of BFBΔ3 mRNA could reflect the loss of the exon 3 RNA sequence, the 36 amino acids it encodes, or both. To identify the features of exon 3 that destabilize BFB mRNA during translation, we constructed a library of otherwise WT BFB reporters with changes spanning all 108 nucleotides of exon 3 (Fig. 1C). First, the library included every possible single-codon substitution.

Second, to vary longer stretches of RNA without changing the encoded peptide, we tested all synonymous codon combinations in each of the 34 overlapping three-codon windows. We also selected 1,000 synonymous recodes of the entire exon, each differing from WT at 49 of 108 nucleotides, the maximum possible without altering the peptide. Third, variants that altered the peptide included paired alanine substitutions, Ala–Ala and Pro–Pro insertions, and +1 and −1 frameshifts designed to avoid premature stops. Finally, to sample sequences of yet greater diversity, we replaced exon 3 with shuffled or random sequences lacking in-frame stops.

To measure the effects of these changes on mRNA decay, we used a massively parallel reporter assay (MPRA) in NIH-3T3 cells (Fig. 1C). After inducing the stably integrated library with serum, we blocked transcription with ActD and sequenced exon 3 cDNA amplicons at shutoff and every 30 min thereafter for 2 h. Only reads matching both the designed insert and the expected exon 3–exon 4 splice junction were counted. This yielded apparent decay rates for 6,886 BFB variants, including WT (Fig. 1D). As in the individual assay (Fig. 1B), WT BFB mRNA decayed rapidly. Its apparent half-life of 48 min (decay rate, 0.87 h^−1^) was comparable to the 35 min reported for a related BFB reporter [17].

Most reporter mRNAs carrying shuffled or random exon 3 sequences decayed significantly more slowly than WT (Fig. 1D), confirming that rapid decay depends on the sequence of exon 3. We next asked whether synonymous recoding, which preserves the encoded peptide, also slowed decay. Surprisingly, none of the three-codon recodes differed significantly from WT. Even the whole-exon recodes showed only a modest shift toward slower decay, with 38 of 1,000 decaying significantly more slowly than WT (Figs. 1D and S2A).

Given this tolerance for local synonymous recoding, we compared synonymous and missense substitutions at individual codons. Premature stops had mixed effects and were considered separately because they can also elicit nonsense-mediated decay. None of the 102 synonymous substitutions significantly altered BFB mRNA decay. By contrast, changing a single amino acid could significantly slow or accelerate decay (Fig. 1D,E). Among the 2,057 missense variants, R143A was among the most stabilizing and N147R among the most destabilizing. Relative to WT, R143A decreased the apparent decay rate 2.8-fold, whereas N147R increased it 1.9-fold. The same pattern held when we assayed the two reporters individually (Fig. 1E).

R143A removed a positively charged arginine from the DNA-binding domain of FOS, whereas N147R introduced one. To ask whether positive charge generally favored rapid decay, we examined all single amino acid substitutions in exon 3, averaging across synonymous codons for each substitution. Introducing either arginine or lysine increased the mean decay rate at all 24 sites occupied by nonbasic residues in the WT peptide. Conversely, replacing a basic residue with a nonbasic one almost invariably slowed decay (213 of 216 substitutions, Fig. 1F). This effect was most pronounced for aspartate and glutamate, which generally slowed decay even at nonbasic positions.

The contribution of basic residues to rapid decay was also apparent when we replaced pairs of amino acids with alanine (Fig. S2B). Across 4,250 stop-free variants, mRNAs encoding more positively charged exon 3 peptides tended to decay faster, although decay rates varied substantially among variants with the same net charge (Fig. S2C). For example, Ala–Ala and Pro–Pro insertions preserved the peptide’s net charge, yet either could reduce the apparent decay rate of BFB mRNA by about half. The effect of Ala–Ala was strongest within the first of two basic clusters and weaker in the second, whereas Pro–Pro slowed decay at sites both within and between the clusters (Fig. S2D).

This positional dependence suggests that the spacing of the basic residues or the local secondary structure of the peptide may also contribute to rapid decay. Frameshifting allowed us to alter much of the exon 3 peptide with only minor changes to the RNA. To confine the peptide changes to exon 3, we converted premature stops to sense codons and restored the native reading frame at the junction with exon 4. Shifting the reading frame in either direction often stabilized BFB mRNA about as much as replacing the entire exon with a random sequence (Fig. 1D). In both the +1 and −1 series, frameshifts introduced early in exon 3 replaced much of the native peptide and conferred the greatest stabilization, whereas those introduced near the end of the exon altered only a few residues and had little effect on mRNA stability (Fig. 1G).

These findings seemed at odds with the earlier report that a central fragment of the *FOS* coding region destabilized β-globin mRNA to much the same extent in the native and +1 reading frames [16]. In that reporter, however, the frameshift extended into exon 4, where it was predicted to generate a new basic stretch within the fragment tested (Supplementary Note S1, panel A). This stretch could have compensated for the loss of the native basic domain.

The two substitutions that first suggested a role for positive charge also raised a question about codon choice. R143A eliminated a CGA codon, whereas N147R introduced one. In a model proposed for human cells, tRNAs that decode CGA, CGG or AGG favor recruitment of the CCR4–NOT subunit CNOT3 when they occupy the ribosomal P site [33]. If this mechanism, termed P-site tRNA-mediated mRNA decay (PTMD), explained our observations, these three codons should promote faster decay than the other arginine codons. At R143, however, all five alternative arginine codons yielded decay rates near WT, and at N147 all six arginine codons accelerated decay (individual codon measurements underlying Fig. 1E,F). Likewise, across 1,306 reporters encoding the WT exon 3 peptide, the combined number of CGA, CGG and AGG codons bore little relation to decay (Pearson *r* = 0.020, Fig. S2E). Each reporter retained at least four of these codons. To test whether any were required, we encoded all nine exon 3 arginines with CGU in one FLAG–BFB reporter and AGA in another. Both mRNAs still decayed rapidly (Fig. S2F), arguing against a major contribution of PTMD at exon 3 arginine codons. Together, our mutagenesis experiments identify the basic residues encoded by *FOS* exon 3 as determinants of rapid BFB mRNA decay.

### ANKRD17 mediates BFB mRNA decay

How might translation of the FOS basic domain hasten decay of the mRNA encoding it? We designed a genome-wide CRISPR screen to identify genes whose disruption increased the amount of BFB mRNA remaining in individual cells after a pulse of transcription. A doxycycline-inducible promoter allowed us to uncouple BFB induction from the mitogenic and stress signals that converge on the native *FOS* promoter [34]. Because low BFB mRNA abundance after doxycycline washout could reflect either poor induction or rapid decay, we selected a clone in which doxycycline induced BFB expression throughout the population (Fig. S3A). Fluorescence in situ hybridization coupled to flow cytometry (Flow-FISH) [35] showed that BFB mRNA decayed more rapidly than BFBΔ3 mRNA, in agreement with RT–qPCR (Fig. S3B–E).

For the screen, we transduced Cas9-expressing cells carrying the inducible reporter with a library of single-guide RNAs (sgRNAs) targeting 19,674 mouse genes. On days 5 and 7 after transduction, BFB expression was induced with a 90-min pulse of doxycycline. Four hours after washout, we fixed the cells, used Flow-FISH to sort those with the highest and lowest ratios of BFB mRNA to *Malat1* RNA and sequenced the guides in each fraction (Fig. 2A,B). A joint analysis of the two sorts with MAGeCK [36] identified 558 genes whose guides were enriched in the BFB-high fraction relative to the BFB-low fraction (false discovery rate [FDR] < 0.05, Fig. 2C). As expected from the dependence of BFB mRNA decay on translation and CNOT1, the screen identified genes encoding ribosomal proteins and CCR4–NOT subunits.

**Figure 2.**
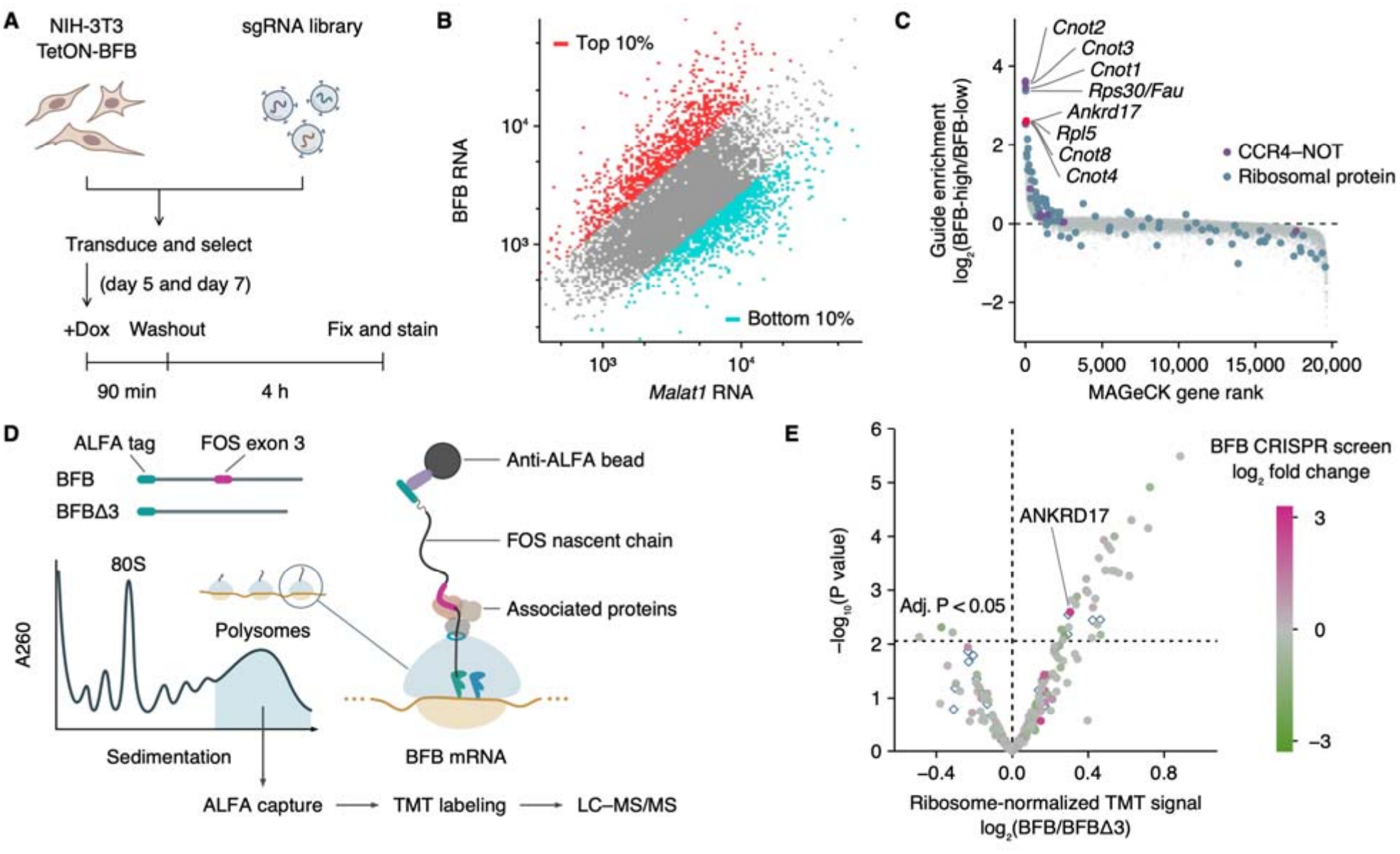
A genome-wide screen and nascent-chain capture implicate ANKRD17 in BFB mRNA decay. **(A)** Flow-FISH CRISPR screen in NIH-3T3 cells carrying inducible BFB, Cas9 and the Brie sgRNA library [37]. On days 5 and 7, cells were fixed 4 h after a 90-min pulse of doxycycline (Dox) and sorted by the ratio of BFB mRNA to *Malat1* RNA. Differences in BFB mRNA abundance after the chase can reflect changes in synthesis or decay. **(B)** Flow-FISH gates for the upper (red) and lower (cyan) 10% of cells by BFB-to-*Malat1* signal ratio. **(C)** Guide enrichment, log_2_(BFB-high/BFB-low), in a combined analysis of the day-5 and day-7 sorts, versus MAGeCK positive-selection rank for all 19,674 genes. The plot highlights CCR4–NOT subunits, cytosolic ribosomal proteins and *Ankrd17* (four guides, gene FDR = 2.1 × 10^−5^). **(D)** Nascent-chain capture from cells expressing doxycycline-induced ALFA–XTEN80–BFB or ALFA–XTEN80–BFBΔ3 and catalytically inactive CNOT7. Teal marks the N-terminal ALFA tag and magenta the exon 3 peptide. Shading in the schematic polysome profile indicates the heavy fractions used for capture. Anti-ALFA immunoprecipitation (IP) recovered tagged nascent chains and associated proteins for quantitative mass spectrometry. **(E)** Each point represents one of 212 proteins tested in matched BFB and BFBΔ3 pulldowns (*n* = 4 biological replicates). The x axis shows the mean log_2_(BFB/BFBΔ3) ratio after normalization to 70 cytosolic ribosomal proteins. The y axis shows −log_10_ *P* from a two-sided moderated *t* test (limma) accounting for pairing by experiment. Above the horizontal line (Benjamini–Hochberg adjusted *P* < 0.05), 34 proteins were enriched on BFB polysomes and three on BFBΔ3 polysomes. Color indicates the mean of the MAGeCK log_2_ fold changes estimated separately for days 5 and 7. Open diamonds mark 24 proteins without screen scores. For ANKRD17, the log_2_ fold change was 0.305 (*P* = 0.0025, adjusted *P* = 0.023).

We complemented the genetic screen with an independent biochemical approach to distinguish proteins that might recognize nascent FOS from those that affected BFB mRNA abundance indirectly. CNOT1 depletion had stabilized BFB mRNA and increased the fraction that sedimented with heavy polysomes (Fig. S1H,J). We reasoned that if BFB mRNA were preferentially degraded on heavy polysomes, the factors mediating its decay might be enriched in the corresponding gradient fractions. Because a translating ribosome transiently links an mRNA to the polypeptide it encodes, a protein that recognizes the basic domain of nascent FOS should copurify more readily with polysomes translating BFB mRNA than with those translating BFBΔ3 mRNA. To capture these polysomes, we placed an epitope tag at the N terminus of each reporter so that it would emerge early in translation (Fig. 2D). Relative to other RNAs, reporter mRNA was enriched on the anti-ALFA beads but showed little enrichment in the 3×FLAG eluate (Fig. S4A). We therefore used the ALFA tag to isolate polysomes translating each reporter and identified the associated proteins by quantitative mass spectrometry.

Because rapid turnover of BFB mRNA might limit recovery of a decay factor, we coexpressed each reporter with a catalytically inactive form of CNOT7, a deadenylase subunit of CCR4–NOT. In cells expressing inactive CNOT7, endogenous *Fos* mRNA decayed more slowly after transcriptional shutoff, and both reporter mRNAs persisted after doxycycline washout (Fig. S4B,C). To account for differences in polysome recovery, we normalized the abundance of each copurifying protein to the mean signal from cytosolic ribosomal proteins. Of the 212 proteins tested, 34 were enriched on BFB relative to BFBΔ3 polysomes (adjusted *P* < 0.05, Fig. 2E). Three of the 34 were encoded by genes identified in the screen. Among these genes, *Ankrd17* showed the greatest guide enrichment in the BFB-high fraction (about sixfold, FDR = 2.1 × 10^−5^, Fig. 2C). The encoded ankyrin-repeat protein, ANKRD17, was enriched on BFB polysomes in all four pulldown pairs (1.24-fold overall, adjusted *P* = 0.023, Fig. 2E). The agreement between the two approaches led us to focus on ANKRD17.

### ANKRD17 promotes decay directed by the *FOS* coding region

To test directly whether loss of ANKRD17 slowed BFB mRNA decay, we tagged endogenous ANKRD17 in NIH-3T3 cells with the FKBP12(F36V) degron, allowing its acute depletion with the small molecule dTAG-13 [31] (Fig. S5A). After serum stimulation, we blocked transcription with triptolide, another transcriptional inhibitor. BFB mRNA decayed much more slowly in ANKRD17-depleted cells than in controls. In the reciprocal reporter BBF, the *FOS* 3′ UTR directed rapid decay of an mRNA encoding β-globin even after ANKRD17 depletion (Fig. 3A). Expression of WT human ANKRD17 in depleted cells restored rapid BFB mRNA decay (Fig. 3B).

**Figure 3.**
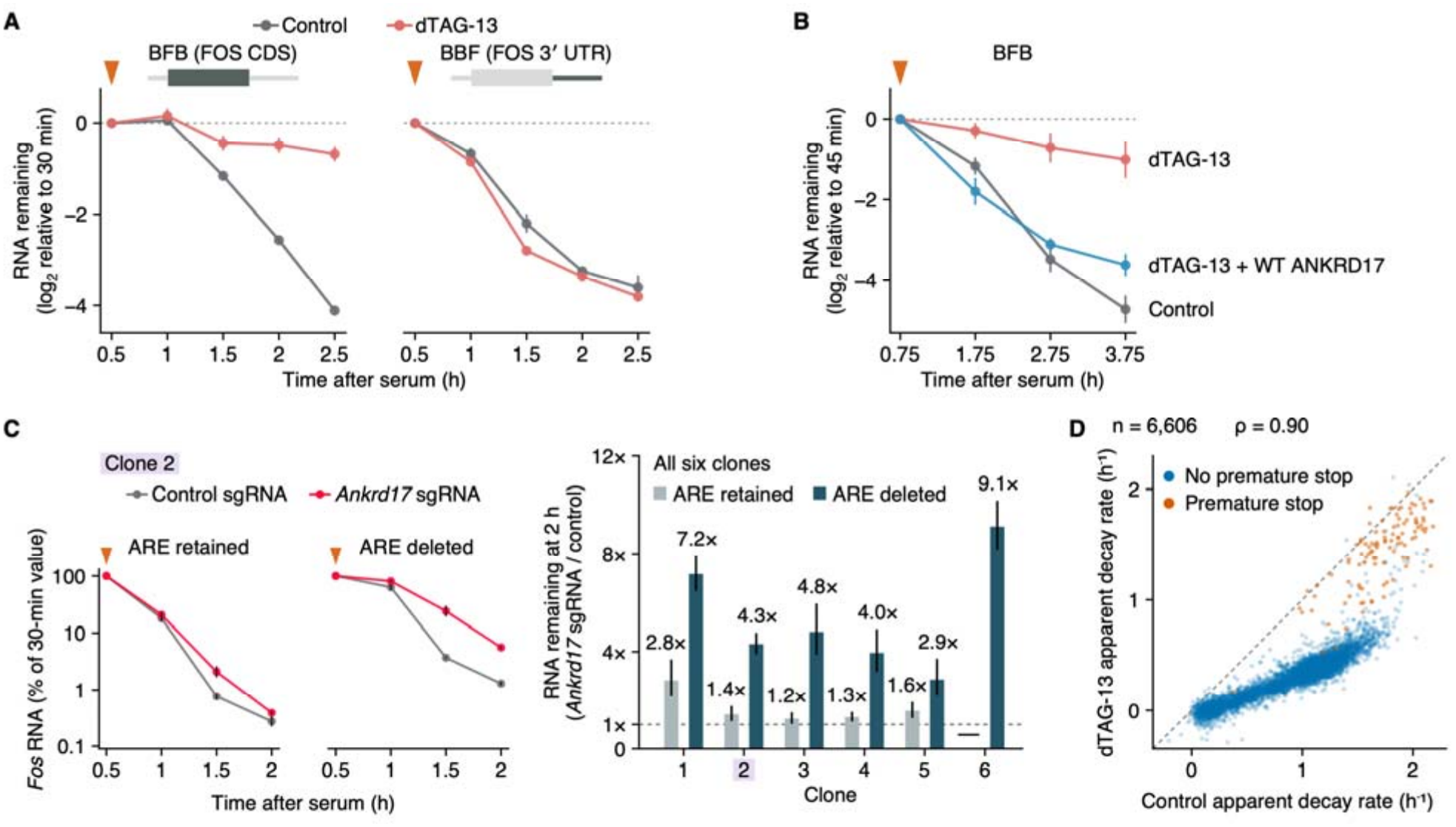
ANKRD17 promotes decay of BFB and endogenous *Fos* mRNAs. **(A)** BFB and BBF carry the *FOS* coding region and 3′ UTR, respectively (dark segments), in a β-globin background (light segments). Cells expressing FKBP12(F36V)-tagged ANKRD17 received dTAG-NEG (inactive control) or dTAG-13 30 min before serum stimulation (Fig. S5A). RNA was sampled at triptolide addition (30 min after serum) and every 30 min for 2 h. Orange arrows in A–C indicate triptolide addition. RT–qPCR measurements were normalized to *Malat1* and each condition’s 30-min value (*n* = 1 biological replicate per reporter and treatment). Bars show technical SD propagated from duplicate target and reference wells, including baseline uncertainty. **(B)** BFB mRNA decay in cells with doxycycline-inducible WT human ANKRD17, sorted for high mCherry fluorescence. Cells received dTAG-13 alone, dTAG-13 with doxycycline or neither drug (Control). BFB RNA was measured at triptolide addition (45 min after serum) and hourly for 3 h and normalized to *Malat1* and the matched shutoff value within each harvest. Points and bars show the mean and SEM on the log_2_ scale (*n* = 3 biological replicates). **(C)** Decay of endogenous *Fos* transcripts retaining the 3′-UTR AU-rich element (ARE) or carrying a 133-nt deletion encompassing it. Clones expressing an sgRNA targeting *Rosa26* (control) or *Ankrd17* were sampled at 0.5, 1, 1.5 and 2 h after serum stimulation. Triptolide was added at 0.5 h. Allele-selective RT–qPCR measurements were normalized to *Malat1* and the matched 30-min value. (Left) Clone 2 had the median response of the ARE-deleted transcript among the five clones expressing both transcripts. (Right) Bars show the ratio (*Ankrd17* sgRNA/control sgRNA) of the fractions remaining 90 min after triptolide. The dashed line indicates equal retention. Whiskers show one technical SD propagated on the log_2_ scale and converted back to ratios. *n* = 1 biological replicate per clone and guide at each time point. Only ARE-deleted RNA was detected in clone 6 (—). Fig. S5D shows all six clones and the additional *Cnot1* guide. **(D)** Apparent decay rates of 6,606 non-WT reporters with 108-nt inserts from the BFB exon 3 library shown in Fig. 1C. Rates fitted to spike-normalized RNA abundance at five time points over 0–3 h after triptolide were averaged across two plate series per treatment (*n* = 2 biological replicates from one transfected population). Rates were lower with dTAG-13 than with dTAG-NEG (Control) for 6,580 reporters. The 107 reporters with a premature stop codon are shown in orange. The diagonal indicates equal rates. Spearman’s ρ compares the two sets of rates.

Because inhibiting translation of BFB mRNA slowed its decay (Fig. S1F,G), we considered whether a general reduction in translation might account for its stabilization upon ANKRD17 depletion. However, depletion had little effect on the bulk polysome profiles or on the accumulation of heavy polysomes during the first 2 h after serum stimulation (Fig. S5B). ANKRD17 itself was detectable in polysome fractions from control cells (Fig. S5C).

Endogenous *Fos* mRNA contains both the CRD and the 3′-UTR ARE. Given the rapid decay of BBF mRNA even in ANKRD17-depleted cells, we reasoned that the ARE might mask the contribution of ANKRD17 to *Fos* mRNA decay. We therefore examined six fibroblast clones carrying a deletion encompassing the ARE at the endogenous *Fos* locus. Five clones also retained the ARE on at least one allele, allowing us to compare the decay of the two transcripts within the same cells by allele-selective RT–qPCR. Targeting *Ankrd17* increased the fraction of *Fos* mRNA remaining 90 min after transcriptional shutoff by 1.2- to 2.8-fold for transcripts retaining the ARE and by 2.9- to 9.1-fold for those lacking it. In each of the five clones expressing both transcripts, the effect was greater in the absence of the ARE (Figs. 3C and S5D).

The extent to which the ARE masks the contribution of ANKRD17 might depend on cellular context. Neuronal activity, for example, prolongs the half-life of endogenous *Fos* mRNA and stabilizes reporter mRNAs bearing certain AU-rich 3′ UTR sequences [38]. We therefore examined *Fos* mRNA decay in depolarized primary cortical neurons. Each of two shRNAs targeting *Ankrd17* slowed the decay of endogenous *Fos* mRNA relative to a scrambled control (Fig. S5E, *n* = 1 time course per shRNA).

These results suggest that ANKRD17 promotes the decay of endogenous *Fos* mRNA in both fibroblasts and neurons. In fibroblasts, deletion of the ARE revealed a larger contribution from ANKRD17, consistent with its selective effect on decay directed by the coding region.

We returned to the exon 3 library (Fig. 1C) to ask whether ANKRD17 could account for the wide range of decay rates among BFB variants. If so, its depletion should preferentially stabilize the most rapidly decaying reporters. We therefore repeated the MPRA in control and ANKRD17-depleted fibroblasts. Depletion lowered the apparent decay rate of 6,580 of the 6,606 reporters with 108-nt inserts, reducing the median rate from 1.07 to 0.35 h^−1^ (Fig. 3D). As predicted, reporters that decayed more rapidly in control cells generally exhibited greater reductions in decay rate upon ANKRD17 depletion (Spearman ρ = 0.76, Methods). Across the library, depletion reduced the variance in decay rates by two-thirds while largely preserving the rank order of the reporters (Fig. 3D). These findings indicate that ANKRD17 mediates much of the effect of exon 3 sequence on mRNA stability.

### The basic residues that favor rapid decay of BFB mRNA also favor its association with ANKRD17

We next asked whether ANKRD17 associated with BFB mRNA and the four endogenous *Fos*-family mRNAs (*Fos*, *Fosb*, *Fosl1* and *Fosl2*) during translation. Earlier proteomic studies in human cells had identified ANKHD1 as a potential binding partner of its paralog ANKRD17 [39, 40]. To avoid recovering mRNAs indirectly through ANKHD1, we performed the initial RNA immunoprecipitation (RIP) experiments in *Ankhd1*-knockout fibroblasts. After depletion of endogenous ANKRD17, either ALFA-tagged human ANKRD17 or ALFA-tagged blue fluorescent protein (BFP) served as the bait. Enrichment over input was 30-fold greater with ANKRD17 than with BFP for WT BFB mRNA and 9- to 39-fold greater for the four endogenous mRNAs (Fig. 4A).

**Figure 4.**
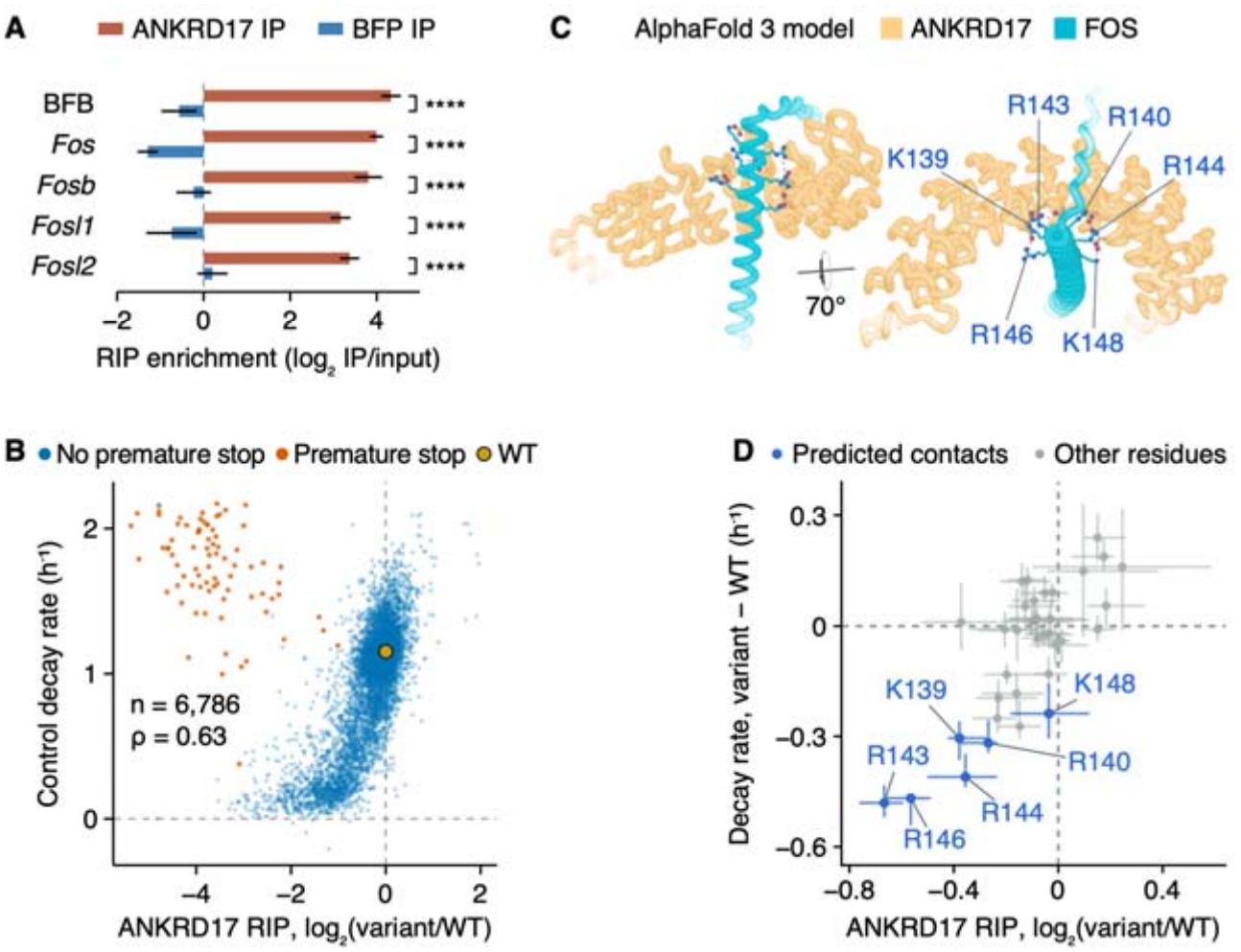
FOS residues that favor rapid mRNA decay cluster at the predicted interface with ANKRD17. **(A)** RNA immunoprecipitation (RIP) of WT BFB and the four endogenous *Fos*-family mRNAs in *Ankhd1*-knockout fibroblasts. ALFA-tagged human ANKRD17 or ALFA-tagged BFP was immunoprecipitated after depletion of endogenous mouse ANKRD17 with dTAG-13. Bars show log_2_(IP/input) with 95% Wald confidence intervals (*n* = 3 matched input–eluate pairs per bait). Counts were normalized using endogenous mouse genes. Four asterisks indicate *P* < 0.0001 (two-sided Wald test comparing baits, Holm-adjusted across five RNAs). **(B)** Apparent decay rate in cells treated with the control compound dTAG-NEG versus ANKRD17 RIP enrichment in untreated cells for 6,786 reporter variants. Rates were averaged (*n* = 2 biological replicates from one transfected population), as in Fig. 3D. Enrichment relative to WT was averaged over 1 and 2 h after serum stimulation. The 80 variants with a premature stop codon are shown in orange, the other variants in blue and the separate WT reference in gold. Dashed lines indicate WT enrichment and zero decay. **(C)** The two views of the top-ranked AlphaFold 3 model of full-length mouse ANKRD17 and mouse FOS differ by approximately 70°. Labels mark FOS residues at the predicted interface (Fig. S6F,G). **(D)** ANKRD17 RIP enrichment in untreated cells and the difference in apparent decay rate (variant minus WT) in a separate actinomycin D chase. Points and bars show the mean and interquartile range across 19 amino acid replacements per position, weighting codon variants equally within each replacement. Rates were fitted separately (*n* = 4 biological replicates from two days) using all five time points (0–2 h after shutoff). The six positions labeled in C are shown in blue.

To ask whether association with ANKRD17 predicted sensitivity to its depletion, we compared RIP enrichment in untreated cells with decay rates for 6,786 exon 3 variants, including those bearing insertions. The more strongly a reporter mRNA was enriched with ANKRD17, the faster it generally decayed in control cells (Spearman ρ = 0.63, Fig. 4B) and the more its decay slowed upon ANKRD17 depletion (ρ = 0.66, Fig. S6C). Reporters bearing premature stop codons were a notable exception. Many decayed rapidly despite weak association with ANKRD17 and showed little response to its depletion (Figs. 4B and S6C,D), consistent with a contribution from nonsense-mediated decay.

If ANKRD17 recognized an mRNA through its nascent chain, releasing the chain from the ribosome with puromycin should separate ANKRD17 from the mRNA. In separate RIP experiments, depletion of endogenously tagged ANKRD17 with dTAG-13 provided a measure of background RNA recovery.

Puromycin reduced recovery of WT BFB and each of the four endogenous *Fos*-family mRNAs to less than 4% of control levels, compared with less than 2% upon ANKRD17 depletion (Fig. S6A). Among the 6,586 reporters with 108-nt inserts and sufficient coverage, median spike-normalized recovery (IP/input) fell to 3.4% of untreated levels after puromycin treatment and to 1.1% after ANKRD17 depletion (Fig. S6B).

The puromycin experiments suggested that ANKRD17 associated with BFB mRNA through the nascent chain but left open whether ANKRD17 contacted FOS directly. To identify potential sites of contact, we used AlphaFold 3 [41] to model mouse FOS in complex with mouse ANKRD17. All five models of the full-length proteins placed the basic DNA-binding domain of FOS against the same acidic surface on the first ankyrin-repeat array of ANKRD17 (Figs. 4C and S6E). Although the predicted aligned errors left some uncertainty as to the precise pairing of individual side chains (Fig. S6F, left), every interchain contact that met our distance and confidence criteria mapped to this interface (Fig. S6G).

Because the 36 amino acids encoded by exon 3 are identical in mouse and human FOS, we could compare the predicted contacts with the effects of substitutions in BFB. Of the 12 basic residues in this segment, the five at which substitutions most diminished association with ANKRD17 were also those at which substitutions most slowed mRNA decay (Figs. 1F and 4D). Reporters bearing nonbasic substitutions at these positions were the least sensitive to ANKRD17 depletion (Fig. S6H). All five residues were among the six that the models consistently placed within salt-bridging distance of glutamate side chains in ANKRD17 (Fig. S6F, right). This correspondence suggests that electrostatic interactions between ANKRD17 and nascent FOS contribute to the faster decay of reporters encoding more positively charged peptides (Fig. S2C).

### ANKRD17 enrichment tracks the position of the basic leucine zipper (bZIP) domain across the FOS family

To increase the positional resolution of the RIP assay, we used micrococcal nuclease to digest the exposed mRNA between ribosomes before immunoprecipitation. Sequencing the ribosome-protected fragments (footprints) revealed which regions of each mRNA were being translated by ribosomes that copurified with ANKRD17 (Fig. 5A). In this form of selective ribosome profiling (SeRP) [42, 43], footprints from all four *Fos*-family mRNAs were enriched over input in both experiments (Fig. S7A). More generally, mRNA enrichment in RIP correlated positively with footprint enrichment in SeRP (Spearman ρ = 0.30 across 6,965 genes, Fig. S7B).

**Figure 5.**
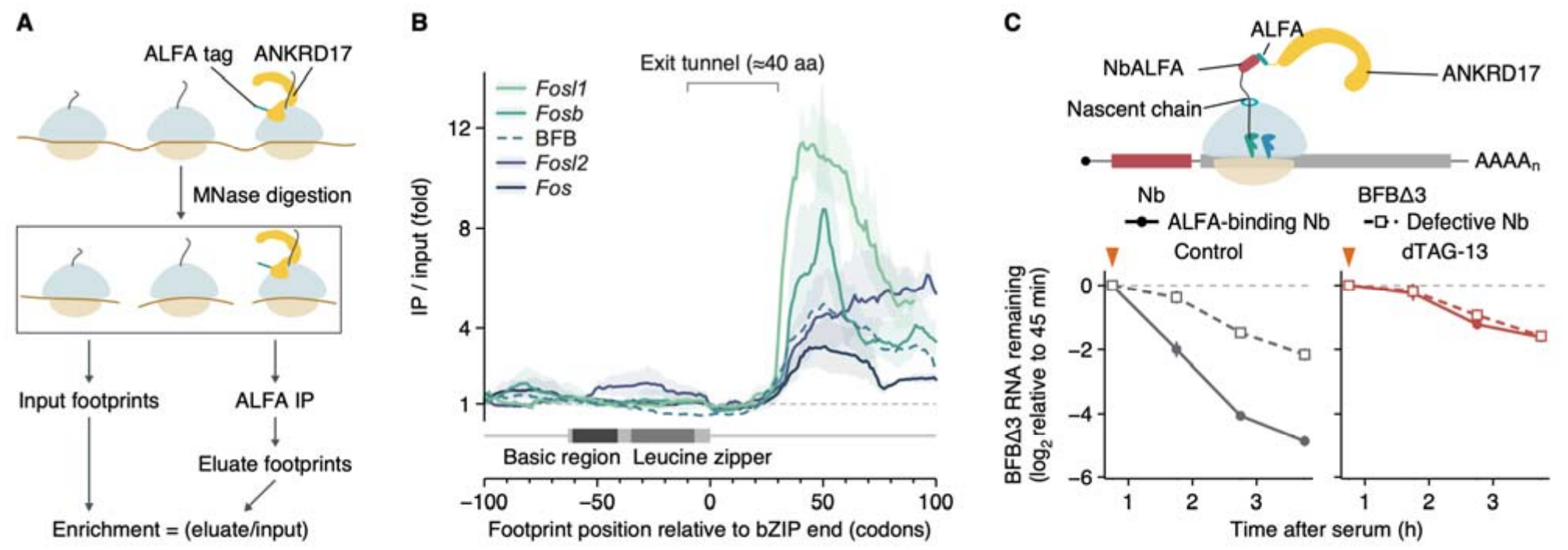
Recruiting ANKRD17 to the nascent chain is sufficient to accelerate reporter mRNA decay. **(A)** Selective ribosome profiling of ALFA-tagged ANKRD17. After digestion with micrococcal nuclease (MNase), ribosome footprints from the input and anti-ALFA eluate were sequenced. **(B)** Enrichment of ribosome footprints (ANKRD17 IP/input) on *Fos*, *Fosb*, *Fosl1*, *Fosl2* and BFB mRNAs. Footprint midpoints were counted in sliding 31-codon windows aligned to the last codon of each basic leucine zipper (bZIP) domain (0). The schematic shows the positions of the basic DNA-binding domain and leucine zipper in mouse FOS (UniProt P01101). For endogenous mRNAs, solid curves and shading show the geometric mean and range (*n* = 2 biological replicates, Fig. S7A). The dashed curve shows BFB (*n* = 1 biological replicate). The horizontal dashed line marks equal recovery after normalization to reads mapping to the coding regions of nuclear-encoded mRNAs. The bracket (−10 to +30 codons) approximates the length of nascent chain in the ribosomal exit tunnel [43, 46]. **(C)** BFBΔ3 reporters carried either an N-terminal nanobody that binds ALFA-tagged ANKRD17 or a binding-defective mutant of the nanobody. Cells expressing ALFA- and FKBP12(F36V)-tagged ANKRD17 received dTAG-NEG (Control) or dTAG-13. Triptolide was added 45 min after serum stimulation (orange arrows). Reporter RNA was normalized to *Malat1* and to the 45-min value for each series. Points and bars show the mean and SEM on the log_2_ scale (*n* = 3 biological replicates). Fig. S8A shows the T2A and C-terminal fusion controls.

The mRNA encoding ALFA-tagged ANKRD17 itself provided an internal positive control for the positional analysis. Because the ribosomal exit tunnel accommodates approximately 30–40 residues of the nascent chain, we expected little enrichment until the N-terminal tag emerged far enough to bind the anti-ALFA resin. Indeed, footprint enrichment was less than twofold over the first 40 codons and rose to approximately 80-fold near codon 200 (Fig. S7C). When cellular mRNAs were aligned at their start codons, the geometric mean of spike-normalized footprint recovery with ANKRD17 rose gradually to a plateau near codon 200 (Fig. S7D). Such a rise would be expected if ANKRD17 recognized a variety of peptide sequences and thus had more opportunities to bind as the nascent chain emerged from the ribosome.

On the four *Fos*-family mRNAs, however, enrichment rose abruptly at positions ranging from approximately codon 200 in *Fosl1* to codon 250 in *Fosb* (Fig. S7E). Strikingly, when the profiles were aligned at the last codon of the bZIP domain, the rise occurred about 30 codons downstream in all four cases (Fig. 5B). Because the basic DNA-binding domain precedes the leucine zipper, it should have emerged fully from the ribosomal exit tunnel by this point. Enrichment rose at a similar position on BFB mRNA. The BBF reporter mRNA, which encodes β-globin, showed no comparable peak (Fig. S7F). On both endogenous *Fos* and BFB mRNAs, spike-normalized footprint recovery with ANKRD17 peaked about 50 codons downstream of the bZIP domain, with a much smaller increase in the BFP control (Fig. S7G).

### Tethering ANKRD17 to the nascent chain accelerates mRNA decay even in the absence of exon 3

Together with our mutational analysis, the footprint profiles suggested that the basic domain encoded by exon 3 recruits ANKRD17 to nascent FOS. If so, tethering ANKRD17 to the nascent chain might bypass the requirement for exon 3 and restore rapid decay of BFBΔ3 mRNA. To test this prediction, we fused a high-affinity ALFA-binding nanobody [44] to the N terminus of BFBΔ3 in cells expressing ALFA-tagged endogenous ANKRD17. Because another nanobody can bind its antigen while still attached to a ribosome in vitro [45], we reasoned that the N-terminal nanobody could fold and recruit ANKRD17 before translation of BFBΔ3 mRNA was complete. BFBΔ3 mRNA decayed substantially faster when it encoded the nanobody than when it encoded a binding-defective mutant. Both mRNAs decayed slowly after ANKRD17 depletion (Fig. 5C).

To determine whether the nanobody had to remain attached to the growing chain, we inserted a ribosome-skipping T2A sequence between the nanobody and BFBΔ3. Skipping at this site should release the nanobody while the same ribosome continues translating BFBΔ3 mRNA. This insertion largely abolished the difference in decay between the reporters, whereas mutating the skipping site partially restored it. With either nanobody fused to the C terminus of intact BFB, the mRNA decayed rapidly (Fig. S8A). Thus, recruiting ANKRD17 to the nascent chain was sufficient to accelerate BFB mRNA decay even without exon 3.

### ANKRD17 retains its mRNA selectivity upon mutation of its CCR4–NOT interaction motif

Because depletion of either ANKRD17 or CNOT1 stabilized BFB mRNA (Figs. 3A and S1H), we asked whether ANKRD17 might couple recognition of the nascent chain to mRNA decay by recruiting CCR4–NOT. Several CCR4–NOT subunits copurified with ANKRD17 (Fig. S8B), consistent with proximity-labeling studies in human cells [32, 39]. In a previous study, replacing the short linear motif PIGTER with six alanines reduced the amounts of CNOT1, CNOT2 and CNOT3 that copurified with a C-terminal fragment of ANKRD17 [47]. We therefore introduced the same substitutions into full-length human ANKRD17 (6×A, Fig. S8D). After normalization to the amount of ANKRD17 recovered, all seven CCR4–NOT subunits examined were less abundant in 6×A than in WT immunoprecipitates (Fig. S8E). Although no individual difference met the 5% false discovery rate threshold, this concordance suggested that the PIGTER motif contributes to the association of full-length ANKRD17 with CCR4–NOT. The 6×A mutant partially restored rapid BFB mRNA decay. Relative to depletion alone, WT addback reduced the fraction of BFB mRNA remaining 3 h after shutoff by a median of 85%, compared with 60% for 6×A (three paired harvests, Fig. S8F).

Could CCR4–NOT also help determine which mRNAs associate with ANKRD17? The *FOS* 3′-UTR ARE promotes CCR4–NOT-dependent deadenylation [9, 48], and BBF mRNA, which carries this element, continued to decay rapidly upon ANKRD17 depletion (Fig. 3A). We therefore considered whether CCR4–NOT already bound to an mRNA might recruit ANKRD17 through the PIGTER motif. If this interaction helped specify the targets of ANKRD17, disrupting the motif should alter the relative enrichment of mRNAs in ANKRD17 immunoprecipitates. The 6×A mutant, however, retained the preference of WT ANKRD17 for BFB mRNA over BBF mRNA. Moreover, across 11,014 endogenous genes, mRNA enrichment with the mutant closely paralleled that with WT ANKRD17 (Spearman ρ = 0.978, Fig. S8G). These findings favor a model in which ANKRD17 recruits CCR4–NOT to mRNAs that it has already selected.

### ANKRD17 promotes the widespread nascent-chain-dependent decay of diverse mRNAs

We asked whether nascent polypeptides help ANKRD17 distinguish among mRNAs beyond the *Fos* family. In untreated cells, RIP enrichment varied widely across the transcriptome. The mRNA encoding ALFA-tagged ANKRD17, which served as a positive control in SeRP (Fig. S7C), was among the most enriched. Releasing nascent chains with puromycin markedly reduced this variation (Fig. 6A), and spike-normalized recovery of endogenous mRNAs was low, as in ANKRD17-depleted cells (Fig. S9A). Inhibiting translation initiation with harringtonine produced changes in enrichment that closely paralleled those observed with puromycin (Spearman ρ = 0.83, Fig. S9B).

**Figure 6.**
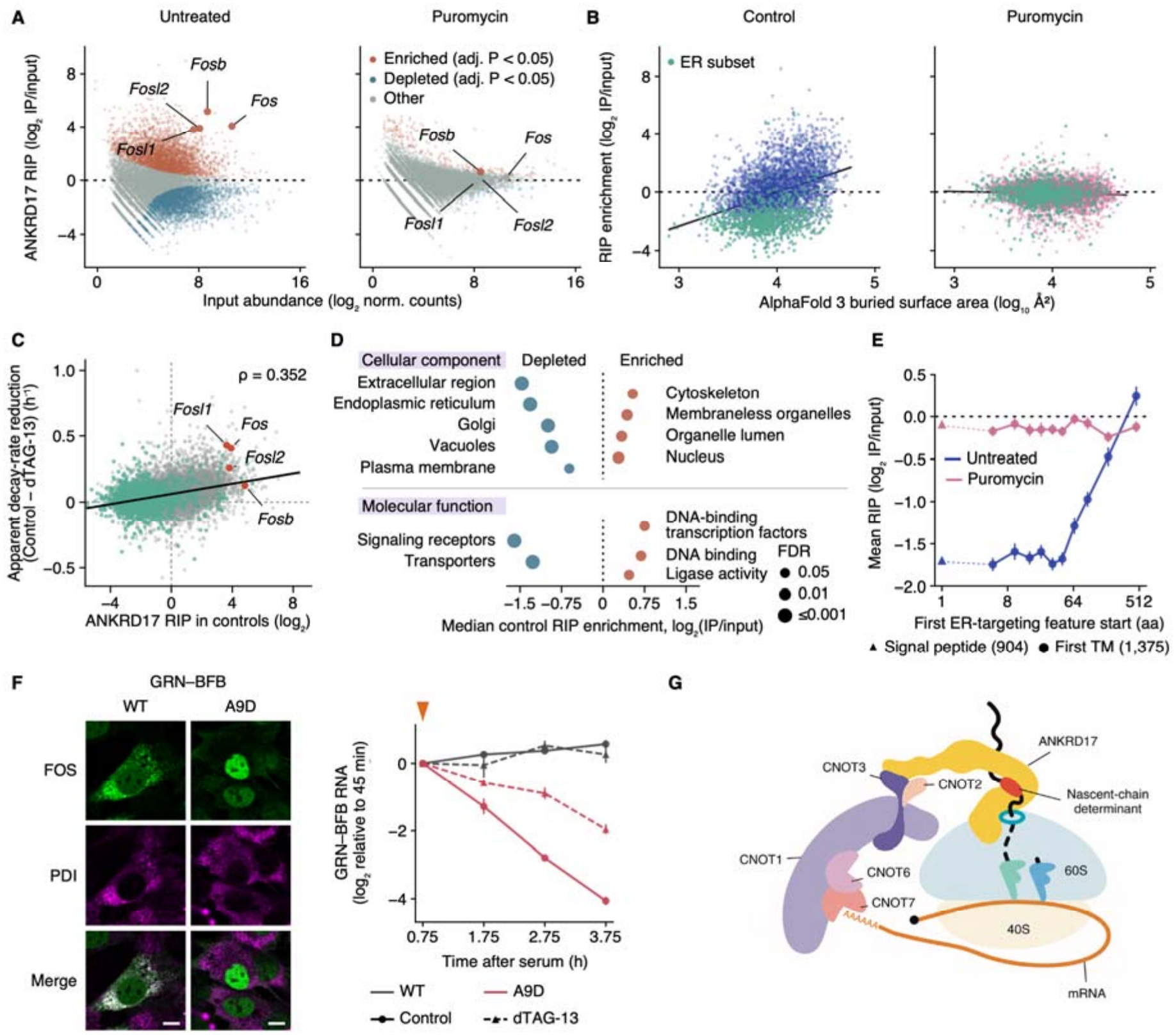
Targeting nascent FOS to the ER protects BFB mRNA from ANKRD17-dependent decay. **(A)** ANKRD17 RIP enrichment versus input abundance for 12,100 genes. (Left) ANKRD17 RIP from untreated cells (*n* = 3 matched input–IP pairs). (Right) ANKRD17 RIP from puromycin-treated cells (*n* = 2 matched pairs). Enriched and depleted RNAs (adjusted *P* < 0.05) are shown in orange and blue, respectively. Labels identify *Fos*-family transcripts. **(B)** The relationship between RIP enrichment and mean buried surface area (BSA) predicted by five AlphaFold 3 models of ANKRD17 with each encoded protein. (Left) Mean log_2_ enrichment across two controls (DMSO and untreated). (Right) Puromycin. Lines and shading show ordinary least-squares fits against log_10_(mean BSA) and pointwise 95% confidence intervals for the fitted means. **(C)** Effect of depleting degron-tagged ANKRD17 plotted as a function of ANKRD17 RIP enrichment in DMSO-treated cells for 9,892 mRNAs (*n* = 2 biological replicate time courses). Positive *y* values indicate slower decay after depletion (mean apparent rate with dTAG-NEG minus that with dTAG-13). Red marks the four *Fos*-family mRNAs. The line and shading show the ordinary least-squares fit and pointwise 95% confidence interval for the fitted mean. In (B) and (C), green marks mRNAs encoding ER-targeted proteins (761/4,058 in controls, 863/4,530 with puromycin and 1,713/9,892 in the decay assay). **(D)** Median ANKRD17 RIP enrichment in DMSO-treated control cells by GO slim annotation of the encoded protein. The plot shows the 14 cellular-component and molecular-function terms with FDR < 0.05 (paired CAMERA tests, *n* = 3 input–IP pairs). Positive and negative medians are shown in orange and blue, respectively. Point area indicates FDR (key). **(E)** Mean ANKRD17 RIP enrichment by position of the first ER-targeting feature in untreated and puromycin-treated cells. Both conditions include the same 904 genes encoding a signal peptide (triangles) and 1,375 genes lacking a signal peptide and grouped by the position of their first transmembrane segment (circles). Bars show SEM across genes. **(F)** BFB reporters with intact *FOS* exon 3 and a WT or mutant (A9D) progranulin (GRN) signal peptide. (Left) Each column shows FOS (green), the ER marker PDI (magenta) and their overlay in one field of NIH-3T3 cells. Staining can include endogenous mouse FOS. Scale bars, 10 µm. (Right) In separate chases, cells expressing degron-tagged ANKRD17 were treated with dTAG-NEG (Control) or dTAG-13 and received triptolide 45 min after serum stimulation (orange arrow). Reporter RNA was measured by RT–qPCR at 0.75, 1.75, 2.75 and 3.75 h after serum and normalized to *Malat1* and the 45-min value of each condition. Plotted are the mean and SEM of log_2_ relative abundance (*n* = 3 biological replicates). For A9D, mean decay rates across chases gave apparent half-lives of 44 min with dTAG-NEG and 97 min with dTAG-13. **(G)** Model of ANKRD17-mediated NPMD. In this model, ANKRD17 recognizes a determinant (red) in the nascent chain (black) after it emerges from the ribosomal exit tunnel (cyan). ANKRD17 recruits CCR4–NOT to the same mRNA, accelerating deadenylation and decay.

To explore the structural basis of this selectivity, we used AlphaFold 3 to model interactions between ANKRD17 and the proteins encoded by these mRNAs. In control cells, larger predicted interfaces were associated with greater enrichment of the corresponding mRNAs (4,058 genes, Spearman ρ = 0.40). After puromycin treatment, little correlation remained (4,530 genes, ρ = −0.06, Fig. 6B). These findings suggest that interactions with nascent polypeptides help determine which mRNAs associate with ANKRD17.

We next asked whether this selectivity had consequences for endogenous mRNA stability. In serum-stimulated NIH-3T3 cells, ANKRD17 depletion significantly slowed the decline of 352 mRNAs, including *Fos*, during the 2 h after transcriptional shutoff (9,927 mRNAs tested, adjusted *P* < 0.05, Methods). As in the exon 3 library (Fig. S6C), stronger enrichment with ANKRD17 correlated with a greater reduction in apparent decay rate upon its depletion (9,892 mRNAs with matched RIP measurements, Spearman ρ = 0.35, Fig. 6C). Thus, the role of ANKRD17 in promoting *Fos* mRNA decay appears to extend to many other transcripts with which it associates during their translation.

Gene Ontology (GO) analysis of the RIP data revealed a preference for mRNAs encoding nuclear proteins (Fig. 6D). In particular, the mRNAs encoding DNA-binding transcription factors, a class of proteins that includes FOS, showed the highest median enrichment of any of the 45 GO categories examined (1.7-fold over input). This preference was especially striking given that the basic domain through which FOS binds DNA also promotes the association of BFB mRNA with ANKRD17.

### ER targeting can protect mRNAs from ANKRD17-dependent decay

The GO analysis also suggested how some mRNAs might escape recognition by ANKRD17. Among the mRNAs most depleted from ANKRD17 immunoprecipitates were those encoding extracellular proteins and proteins of the endoplasmic reticulum (ER) (Fig. 6D). Despite their different destinations, many proteins in both groups are directed to the ER during translation, potentially limiting ANKRD17’s access to the nascent chain. Given the correlation between mRNA enrichment and predicted interface size (Fig. 6B), we first asked whether differences in interface size could account for the poor recovery of these mRNAs.

ER-targeted proteins did have somewhat smaller predicted interfaces with ANKRD17 than did other proteins (Fig. S9C, left). In control cells, mRNA enrichment increased with predicted interface size in both groups. Yet in every decile of interface size, mRNAs encoding ER-targeted proteins were less enriched than other mRNAs, by about fourfold on average. This difference largely disappeared after puromycin treatment (Fig. S9C, center and right).

If ER targeting restricted access to the nascent chain, ANKRD17 would have more time to bind when the targeting signal emerged later in translation. In untreated cells, enrichment was indeed low for mRNAs encoding proteins with a signal peptide or an amino-terminal transmembrane segment.

Among the 1,375 mRNAs encoding transmembrane proteins without an annotated signal peptide, enrichment increased with the distance from the amino terminus to the first transmembrane segment (Fig. 6E). For the 402 mRNAs also included in the analysis of predicted interfaces, adjusting for protein length and predicted interface size had little effect on this correlation (Methods). After puromycin treatment, the correlation was nearly absent.

These correlative relationships suggested that directing the ribosome to the ER before the basic domain of FOS emerged might protect BFB mRNA from ANKRD17-dependent decay. To test this prediction, we fused either the WT human progranulin signal peptide or its A9D variant to the amino terminus of FOS. This single substitution impairs binding of the signal recognition particle to nascent progranulin [49]. In NIH-3T3 cells expressing the WT fusion, FOS staining overlapped that of the ER marker protein disulfide isomerase (PDI), whereas in cells expressing the A9D mutant, FOS was predominantly nuclear (Fig. 6F, left). As predicted, the WT reporter mRNA was substantially more stable than its A9D counterpart. In control cells, the WT reporter mRNA showed no net decline over the 3 h following transcriptional shutoff, whereas the A9D reporter mRNA decayed rapidly (Fig. 6F, right). Both reporter mRNAs peaked in heavy polysome fractions (Fig. S9D), arguing against poor ribosome loading as an explanation for the stability of the WT reporter.

Impaired signal peptide recognition can itself trigger mRNA decay [49, 50], raising the possibility that the faster decay of the A9D reporter mRNA was entirely independent of ANKRD17. If ER targeting protected the WT reporter from ANKRD17-dependent decay, however, depleting ANKRD17 should preferentially stabilize the A9D reporter. Indeed, ANKRD17 depletion more than doubled the apparent half-life of the A9D reporter mRNA, from 44 to 97 min, with little effect on the WT reporter mRNA (Fig. 6F, right).

The progranulin signal peptide thus protected BFB mRNA despite an intact exon 3, whereas tethering ANKRD17 to the nascent chain accelerated decay in the absence of exon 3. Together with our mutational analysis and selective ribosome profiling, these findings support a model for NPMD in which ANKRD17 recognizes the exposed basic domain of nascent FOS and recruits CCR4–NOT to the mRNA being translated (Fig. 6G). Thus, even before it is fully synthesized, FOS helps set the lifetime of its own message.

## Discussion

*FOS* mRNA carries two destabilizing elements: an ARE in its 3′ UTR and a determinant within its coding region. Here, we showed that this determinant is a nascent peptide element, the basic domain of FOS, which recruits ANKRD17 to the mRNA encoding FOS and accelerates its decay. The same residues form the DNA-binding surface of the mature protein [30], so the determinant acts at least twice in the life of FOS — first in the cytoplasm, to regulate its own production in *cis*, and later in the nucleus, to regulate the expression of other genes in *trans*.

RNA recognition may contribute more to decay when only a fragment of the coding region is present. Depleting CSDE1 slowed decay of a β-globin mRNA carrying the 87-nt segment of *FOS* exon 3 that CSDE1 binds in vitro [17, 18], whereas targeting *Csde1* had little effect on the decline in BFB mRNA, which carries the entire coding region (Fig. S1N). Even maximal synonymous recoding of exon 3 in BFB increased the apparent half-life only modestly, from 48 min for WT to a mean of 57 min across the 1,000 recodes (calculated from the rates in Figs. 1D and S2A).

These recodes alter the RNA sequence but preserve the spacing of the basic residues, and that spacing appears to matter. Inserting two alanines between the basic residues nearly halved the apparent decay rate without changing net charge (Fig. S2D). A helical nascent chain would account for the result, since two additional residues would rotate the downstream sequence by roughly 200° about the helical axis. Inserting two prolines, which could disrupt the helix, had much the same effect (Fig. S2D). Thus, both the net charge of the peptide and the arrangement of its basic residues appear to influence decay.

What might stabilize a helix in the basic domain of nascent FOS? DNA binding increases the α-helical content of FOS–JUN [51] and of the basic domain of the yeast transcription factor GCN4 [52]. ANKRD17 might act as a surrogate for DNA, stabilizing the same helical conformation in nascent FOS. Arg140 and Arg146 approach DNA phosphates in the FOS–JUN crystal structure [30] and are predicted to form salt bridges with ANKRD17 (Figs. 4C and S6F, right). Arg155 reads the central guanine in one orientation of the complex [30], yet substitutions at this position had smaller average effects on mRNA recovery and decay than did substitutions at Arg143 or Arg146 (Fig. 4D). A structure of ANKRD17 bound to a ribosome–nascent chain complex displaying this domain would help establish whether the peptide is folded when bound and how closely its contacts resemble those with DNA. Many of the mRNAs enriched in ANKRD17 immunoprecipitates encode transcription factors other than FOS (Fig. 6D), raising the possibility that other positively charged DNA-binding domains are likewise recognized by ANKRD17 and act as determinants of decay in the mRNAs that encode them.

Within the ribosomal exit tunnel, the basic domain might slow elongation, as do certain combinations of bulky and basic residues [53]. To make the predicted contacts with ANKRD17, however, it must first emerge. On all four *Fos*-family mRNAs, footprint enrichment with ANKRD17 rose sharply about 30 codons beyond the bZIP domain (Fig. 5A,B), by which point the basic domain should be fully exposed [43]. Footprints were already weakly enriched over exon 2 of *Fos* and BFB mRNAs, so this rise need not mark the onset of binding. Whether the slower decay of BFBΔ2 mRNA reflects reduced recruitment of ANKRD17 remains open (Figs. S7E,F and 1B).

As a nascent chain emerges from the ribosome, other factors may compete with ANKRD17 for access to it. Transcripts encoding ER-targeted proteins were, as a class, depleted from ANKRD17 immunoprecipitates (Fig. 6D,E), and routing nascent FOS to the ER with a signal peptide stabilized BFB mRNA to the point that ANKRD17 depletion had little further effect (Fig. 6F). This protection could reflect capture and insertion of the nascent chain or the localization of the mRNA to the ER.

The effect of ER targeting could depend on which regions of the nascent chain remain exposed to the cytosol. For example, unspliced *XBP1* mRNA is recruited to the ER during translation [54]. The hydrophobic segment responsible lies near the carboxyl terminus, so the bZIP domain emerges well before targeting, and the amino-terminal domain remains exposed to the cytosol even when XBP1u inserts into the ER membrane [54, 55]. In our RIP and decay assays, which measured both splice forms together, *Xbp1* mRNA was among the most highly enriched transcripts in ANKRD17 immunoprecipitates and was stabilized upon ANKRD17 depletion (data underlying Fig. 6A,C). Finding ANKRD17 associated with the unspliced transcript after ER targeting would argue that localization to the ER alone cannot account for the poor recovery of most mRNAs encoding ER-targeted proteins.

Competition for the nascent chain could also help explain why signal peptide mutations that impair binding by the signal recognition particle (SRP) can destabilize an mRNA [49]. If SRP normally shields the nascent chain from ANKRD17, failure to engage SRP could hasten decay of the mRNA and limit synthesis of a protein in the wrong compartment. An importin could similarly shield the nuclear localization signal in the basic domain of FOS [56, 57] if it bound its cargo during translation, as some yeast importins do [58].

For proteins that assemble during translation [43], competition for the nascent chain could help limit the production of unassembled subunits [59]. If one subunit masked a site on its nascent partner that ANKRD17 would otherwise recognize, a shortage of the first subunit could hasten decay of the mRNA encoding the second.

ANKRD17 might itself link nascent chain recognition to mRNA decay, combining the functions of TTC5 and SCAPER in tubulin autoregulation [14, 15]. In our model, the ankyrin repeats of ANKRD17 recognize nascent FOS and the PIGTER motif helps recruit CCR4–NOT [47] (Fig. 6G). As expected if the two functions are separable, the PIGTER mutant (6×A) largely retained the RNA selectivity of WT ANKRD17 (Fig. S8G) but was less effective than WT at restoring rapid BFB mRNA decay (Fig. S8F).

Of the two signals that promote deadenylation of *FOS* mRNA [9], only the coding-region determinant requires translation [11]. Synthesis of FOS could thus limit how long its mRNA remains available for further rounds of translation. The coding region also helps explain why *FOS* mRNA still decayed rapidly upon deletion of the 3′ AU-rich element (ARE) [7]. Conversely, the ARE appears to mask part of the effect of targeting *Ankrd17* on endogenous *Fos* mRNA decay (Fig. 3C).

Dependence on ANKRD17 might therefore be most apparent when the ARE is less active. Neuronal stimulation, for example, stabilizes *Fos* mRNA and some reporters bearing AU-rich sequences [38]. In one time course, *Ankrd17* knockdown slowed *Fos* mRNA decay in depolarized mouse cortical neurons (Fig. S5E). This observation raises the question of whether *FOS* and other activity-induced mRNAs persist longer in neurons from individuals with Chopra–Amiel–Gordon syndrome, which results from heterozygous loss of *ANKRD17* function [60].

The range of mRNAs affected by an ANKRD17 variant might depend on which function it impairs. In our models, FOS contacts only part of the first ankyrin-repeat array (Fig. S6G). A substitution at this interface might therefore impair recognition of FOS while sparing mRNAs whose nascent chains bind elsewhere. A defect in CCR4–NOT recruitment, by contrast, could leave target recognition largely intact yet impair the decay of many of these mRNAs. Alleles that independently impair recognition of the nascent chain, engagement of the ribosome, or recruitment of CCR4–NOT would help distinguish these possibilities.

Few examples are known in which recognition of a nascent polypeptide directs degradation of the mRNA that encodes it [12]. In the best understood of these, recognition of a conserved amino-terminal motif by TTC5 allows cells to coordinately regulate the abundance of mRNAs encoding α- and β-tubulins [13–15]. In yeast, the availability of dedicated chaperones for nascent Rpl3 and Rpl4 similarly influences the abundance of their respective mRNAs [61]. What distinguishes ANKRD17 is the remarkable diversity of nascent polypeptides it appears to recognize.

In serum-stimulated fibroblasts alone, ANKRD17 depletion significantly stabilized 352 of the 9,927 mRNAs tested (Methods), preferentially affecting those that associated most strongly with it (Fig. 6C). The strength of this association could in turn be predicted in part from the size of the interface modeled between ANKRD17 and the protein encoded by each mRNA, a relationship that was largely lost upon release of the nascent chain (Fig. 6B). Thus, through NPMD, a single factor may exploit the transient physical association between an mRNA and its translation product to select hundreds of different mRNAs for decay on the basis of the proteins they encode.

## Methods

### Reporters and measurement of RNA decay

#### Cells and experimental design

NIH-3T3 fibroblasts and their derivatives were used for experiments with the indicated reporters, guide RNAs or inducible transgenes.

#### Quantification and statistical analysis

For comparative RT–qPCR, ΔCq was calculated as target Cq minus reference Cq, assuming 100% amplification efficiency for both assays. RNA abundance was expressed as the log_2_ fold change from baseline (−ΔΔCq) [62]. For each time course used to estimate a decay rate, ln(normalized RNA abundance) was regressed on time in hours by ordinary least squares with a free intercept. The apparent decay rate (h^−1^) was calculated as minus the fitted slope. Signed rates were averaged across repeats.

#### *FOS* coding-region reporters and RNA measurements

In the wild-type (WT) BFB reporter [7], four human *FOS* coding exons are transcribed from the *FOS* promoter and flanked by the human *HBB* 5′ and 3′ untranslated regions (UTRs). In hairpin–BFB, the hairpin is located upstream of the *HBB*-derived sequence in the 5′ UTR. The two BFBΔ3 constructs, which carried blasticidin or puromycin resistance markers, lacked the same 87 bp of the 108-bp third coding exon. Splicing was assessed in two samples from cells expressing the construct conferring blasticidin resistance. Random-primed cDNA was synthesized with VILO and amplified between the *HBB* UTRs for 28 cycles with KAPA. Of 857 reads assigned to the expected mutant products by exact 18-nt flanks, 853 spanned the exon 2–4 junction and four retained the residual 21 nt. Only classifiable products spanning both primer sites were counted.

BFB, BFBΔ2 and the BFBΔ3 construct conferring blasticidin resistance were expressed in separate cultures. In BFBΔ2, 450 bp were deleted, including the 252-bp second coding exon and flanking intronic DNA. Total reporter RNA was measured every 45 min from 45 to 225 min after serum stimulation. Within each of three independent harvests, abundance was normalized to *Malat1* and each reporter’s 45-min value. Means and SEMs were calculated on the log_2_ scale. Actinomycin D (ActD) was added 45 min after serum stimulation in all three experiments.

For BFB, hairpin-BFB and the matched β-globin control (BBB), one RNA sample per reporter was collected at ActD addition (45 min after serum stimulation) and every 45 min for 3 h thereafter. Reporter RNA was measured by RT–qPCR, normalized to *Malat1* and each reporter’s 45-min baseline, and plotted as the log_2_ fold change. With the baseline held fixed, 95% technical intervals were calculated from the standard error of ΔCq across duplicate target and reference wells (Student’s t, 2 degrees of freedom).

In a separate experiment, BFB and a BFBΔ3 construct carrying a puromycin resistance marker were expressed individually or together in NIH-3T3 cells. ActD was added 45 min after serum stimulation. Samples were collected before serum addition and at 45-min intervals through 3.75 h. Reporter RNA was normalized to *Malat1* and to the pre-ActD sample. For coexpression, cells were stimulated with 20% calf serum (CCS) in DMEM. WT and exon-skipped RNA were distinguished by RT–qPCR across the exon 2–3 and exon 2–4 junctions, respectively.

Five variants were compared with 3×FLAG–BFB. In one, all nine arginines encoded by exon 3 were replaced with lysine. In each of the other four, all nine arginines were encoded by the same synonymous codon (CGG, CGA, CGU or AGA).

WT BFB was also compared with the single-substitution variants R143A and N147R. For both sets of variants, reporter RNA was normalized to *Malat1* and to each reporter’s abundance at shutoff, then expressed on the log_2_ scale. For the single-substitution comparison, four points were plotted through 2.25 h after ActD (0.75–3 h after serum). For the 3×FLAG–BFB variants, all five points from 0 to 3 h after ActD were plotted. One time course was collected per construct, with duplicate target and reference wells.

The 95% technical limits are shown on the log_2_ scale.

#### Serum stimulation and classification of immediate-early and late-response genes

RNA was collected from serum-starved NIH-3T3 fibroblasts before stimulation and at 30 min and 4 h after addition of serum alone, serum with 240 µM emetine or serum with 100 µM anisomycin. Six post-serum conditions and one shared prestimulation sample were assayed per biological replicate (three replicates, 21 libraries).

Median-ratio size factors were estimated from the full matrix of strand-specific counts generated by featureCounts [63]. Fractional assignments were retained for multimapping reads. The 15,310 genes with at least 10 counts in three or more libraries were tested with DESeq2 1.50.2 [64] and glmGamPoi 1.22.0 [65]. For each contrast, the full model, with terms for biological replicate and treatment-by-time group, was compared by likelihood-ratio test with a model lacking the corresponding coefficient. *P* values were adjusted across genes within each contrast by the Benjamini–Hochberg procedure [66]. An adjusted *P* < 0.05 was considered significant.

Genes were classified by the timing of RNA induction and its sensitivity to inhibition of protein synthesis, following Tullai et al. [20]. At least one count per million was required in each of the three serum-alone replicates at the class-defining time point. Induction was classified as suppressed if RNA abundance was significantly lower with each drug than with serum alone and neither drug-treated group differed significantly from prestimulation at that time.

At 30 min, 169 genes were significantly induced by serum alone, with an estimated fold change ≥2 from prestimulation. None met the suppression criterion, and all 169 were classified as immediate-early genes. The 533 late-response genes were defined by significant induction at 4 h in serum alone relative to both prestimulation and 30 min, with suppression by both inhibitors at 4 h. The twofold cutoff was applied only at 30 min. For each class, treatment and time point, log_2_ fold changes from prestimulation were summarized by the median and interquartile range (IQR). *Fos* was included in the immediate-early summary and is also shown separately.

#### Endogenous *Fos* RNA after translation inhibition

ActD was added with or without anisomycin 30 min after serum stimulation of starved NIH-3T3 cells. Endogenous *Fos* RNA was measured by RT–qPCR before serum addition, at drug addition and every 30 min through 3 h after serum stimulation.

#### Transcriptome-wide RNA loss after translation inhibition

Counts for 10,126 genes were normalized to *Malat1* within each library. Separate fits for ActD alone and ActD plus anisomycin used measurements at 0, 0.5, 1 and 1.5 h after shutoff (0.5–2 h after serum). Within each series, the same shutoff sample was used for both arms.

A fit was retained only if ≥5 counts for the gene and a positive *Malat1* count were observed at all four time points. Rates were averaged across the two series. By mouse Ensembl gene ID [67], 80 of the 169 immediate-early genes, including noncoding genes, were identified among the 10,126 genes with decay measurements. The remaining genes were classified with the RefSeq release used for read counting (GCF_000001635.27-RS_2023_04) [68] as 7,959 protein-coding genes, 1,909 long noncoding RNAs and 178 genes of other biotypes.

#### Poly(A)-tail length distributions

PAL-seq [69] and immediate-early gene records were matched by mouse Ensembl gene ID after removal of version suffixes. Of 169 genes, 118 were detected in at least one sample (107 before serum, 117 at 30 min, 116 at 60 min with ActD alone and 115 at 60 min with ActD plus anisomycin). For each length from 0 to 255 nt, the fraction of reads with tails of that length or shorter was calculated both from pooled reads and as the unweighted mean of the fractions for individual detected genes.

The two 60-min libraries (one per condition) were compared by the maximum absolute difference between cumulative distributions. For pooled reads, treatment labels were permuted at fixed library totals. For both weighting schemes, labels were also permuted within genes at fixed read counts per gene and library. Each test was based on 100,000 permutations with a plus-one correction [70].

All 93 immediate-early genes with ≥20 tail reads in each 60-min library also had ≥20 reads at 30 min. For the matched comparison, these genes were weighted equally in all three distributions, and the 60-min libraries were compared by the within-gene permutation test.

For each gene meeting the same coverage threshold, median tail length with ActD alone was subtracted from median tail length with ActD plus anisomycin at 60 min. By Ensembl ID, 93 genes were assigned to the immediate-early class and 267 to the late-response class. Other genes were required to have a unique, overlapping same-strand RefSeq match supported by gene or transcript identifiers or by an exact gene symbol and a shared exon or splice junction. These criteria identified 7,262 other protein-coding genes and excluded 32 genes without a unique match. For each class, the fraction of genes in each 5-nt bin was calculated. Values outside the plotted range were included in medians and quartiles.

### Pooled reporter assays and genetic screening

#### Massively parallel reporter assay (MPRA) of *FOS* exon 3 variants

NIH-3T3 cells were transfected with a transposase plasmid and a *FOS* promoter-driven piggyBac [71] library in which the 108-nt third coding exon was varied. For the library, 1,000 whole-exon recodes with the maximum synonymous Hamming distance from WT (49 of 108 nucleotides) were selected to span a range of GC and purine contents. On each of two days, two cultures were starved in serum-free DMEM and stimulated with 20% CCS. Samples were collected before serum addition, at ActD addition (5 µg/mL, 30 min after serum) and 0.5, 1, 1.5 and 2 h later.

Purified RNA (5 µg) was supplemented with 1 µL of a 1.66 pM synthetic RNA spike. After cDNA synthesis with SuperScript IV and RNA hydrolysis, cDNA was purified with P30 and amplified with KAPA using staggered forward and indexed reverse primers. Samples collected before, at and after shutoff were amplified for 25, 22 and 23 cycles, respectively. Amplicons were gel-purified and pooled for sequencing.

Reporter reads had to match the designed insert and the expected exon 3–exon 4 splice junction. Spike counts included all exact matches to the spike sequence. Because the spike was added after extraction, abundances are relative to purified RNA mass.

At least 10 qualifying reads were required in each culture 30 min after shutoff. After exclusion of the spike and two custom variants (a reverse complement and a swap of lysine and arginine stretches), 6,606 variants of 108 nt passed this initial filter. All 140 di-alanine and 144 di-proline insertions passed the same count threshold, with reads required to match the full 114-nt insert and at least five bases beyond the splice junction.

For each reporter and culture, ln(reporter reads/spike reads) was regressed on time using measurements from ActD addition through 2 h. The prestimulation sample was excluded, and the four rates were averaged with equal weight.

Excluding four 108-nt variants with zero counts at one or more fitted times left 6,886 reporters, including WT (6,602 with 108-nt inserts and 284 with 114-nt inserts). Signed rates were retained for analysis. The 198 negative mean rates were plotted at zero.

##### Variant effects within the exon 3 library

For each WT contrast, the WT rate was subtracted from the variant rate within each culture, and the four differences were averaged. The median and IQR were calculated separately for the 102 synonymous and 2,057 missense single-codon variants. Fold changes for R143A and N147R were calculated from the mean apparent rates across the four cultures (WT/R143A and N147R/WT, respectively).

Apparent decay rates were compared with WT on both experimental days (Fig. 1D). For each day, the two within-culture rate differences were tested against zero by two-sided moderated *t* tests (limma 3.66.0) [72]. Day-specific variances were estimated by robust empirical Bayes moderation against log_2_ effective read depth [73, 74]. Inverse effective depth was calculated from the sum of the inverse variant and WT counts, weighted at each time point by its squared distance from the mean sampling time and averaged over the two cultures. For concordant effects, the larger of the two *P* values was used to assess replication [75]. For opposite effects, P was set to 1. Benjamini–Hochberg correction was applied once across all 6,885 non-WT variants, with significance defined as adjusted *P* ≤ 0.05 [66].

The 102 single-codon and 1,239 window recodes comprised 1,341 distinct RNAs. Excluding the 36 with changes to the terminal codon left 1,305 non-WT sequences, each assigned to all compatible three-codon windows (1,727 assignments at start positions 132–164). The mean and sample SD were calculated across distinct designs at each start. WT contrasts were summarized by the median and IQR across 102 single-codon, 1,239 three-codon window and 1,000 whole-exon recodes. The terminal G was changed in all whole-exon recodes. Apparent half-life in minutes was calculated for each reporter as 60 ln(2) divided by its positive mean rate in inverse hours, then averaged within each recode class.

Of 2,268 possible single-codon substitutions, 2,266 passed the count filters. Including WT once at each of 36 positions gave 2,302 assignments for 2,267 distinct RNAs.

At each of residues 132–167, the mean difference from WT was calculated for each amino acid and for stop codons. Within each of the 756 position-by-outcome combinations, the one to six codons were weighted equally. For the WT amino acid, the mean included zero for the WT codon and the measured differences for synonymous variants. Stops were analyzed separately from missense substitutions.

Each of the 621 distinct non-WT frameshift RNAs was assigned to every compatible −1 or +1 start, yielding 861 assignments. Terminal-base changes, stop repairs and composite designs were retained. The mean apparent rate and sample SD were calculated across compatible RNAs at each position.

The alanine scan comprised 36 single GCT substitutions and 630 pairs, representing 631 distinct RNAs. Sequences assigned to other classes in Fig. 1D were included here if they also encoded an alanine-scan design. Mean differences from WT were plotted on the diagonal for singles and in mirrored off-diagonal cells for pairs. Nonadditivity was calculated within each culture as the paired rate minus both single rates plus the WT rate, then averaged across cultures.

For 1,306 RNAs encoding WT residues 132–167 and retaining the terminal G, including WT, signed mean rates were grouped by the combined number of in-frame CGG, CGA and AGG codons or by the number of AGA codons. The median and IQR were reported for each group. Four AGA codons were present in only one RNA. Pearson’s correlation was calculated between the combined count and the mean apparent decay rate. For each codon grouping, apparent rate was regressed on count within each culture. For each grouping, the four culture-level slopes were tested against zero with a two-sided one-sample *t* test, with Holm correction [76] across the two tests.

For each of the 284 distinct 114-nt RNAs, a rate was fitted once per culture and the rates were averaged across cultures. From 288 compatible assignments, means and sample SDs were calculated across four synonymous designs per insertion type and position. Fewer staggered amplicons could be used to resolve the downstream junction for 114-nt inserts than for WT.

Charge was scored as (K + R) − (D + E) across 36 residues, omitting terminal charges and pH-dependent ionization. For this analysis, the custom reporter with the two basic segments exchanged was included, giving 4,250 stop-free non-WT reporters that retained the terminal G. Mean rates were regressed on charge for this set and separately for the 296 shuffled or random reporters. For these 296 reporters and WT, the median R^2^ across 1,188 fits of log RNA abundance against time was 0.43.

For the long reporters studied by Wellington et al. [16], the original-frame (BFB*) and +1-frame (BFBfs) protein sequences were reconstructed from the published mutations and reporter junction. The same charge score was calculated in complete 21-residue windows centered at successive residues. Positions 134–237 delimit the interior of the fragment tested separately in β-globin reporters.

#### Massively parallel assay after ANKRD17 depletion

One transfected population expressing ALFA- and FKBP12(F36V)-tagged ANKRD17 [44] was split into two plate series per treatment (dTAG-13 [31] or inactive dTAG-NEG). Each series was sampled at 0, 0.75, 1.5, 2.25 and 3 h after triptolide. Eligibility was assessed separately from the ActD experiment.

An exact insert match followed by ≥5 bases of the canonical exon 3–4 junction was required. Each 150-nt R1 read was counted at most once, without deduplication by unique molecular identifier (UMI). The di-alanine and di-proline insertions lengthened exon 3 from 108 to 114 nt. For these reporters, only reads from the three shortest of the nine staggered amplicons extended far enough to verify the junction.

As in the ActD assay, 1 µL of nominally 1.66 pM spike was added to 5 µg purified RNA before reverse transcription. Counts were divided by each library’s spike size factor, the ratio of its canonical spike count to the geometric mean across all 20 libraries. At least 10 canonical reads were required in each of the four shutoff libraries and positive counts in all 20. For each 0–3 h series, ln(spike-normalized abundance) was regressed on time. The two signed rates per treatment were averaged.

The triptolide series yielded paired rates for 6,606 non-WT reporters with 108-nt inserts and 284 with 114-nt inserts. Only the former are plotted in Fig. 3D. Slowing after depletion was defined as the dTAG-NEG rate minus the dTAG-13 rate in h^−1^. Spearman’s correlation was calculated between mean treatment rates. To avoid correlating a rate with a difference calculated from that same measurement, control rates in one series were correlated with slowing in the other, then the roles of the series were reversed.

#### Reporter induction and washout controls

After 90 min of doxycycline induction in separate clones expressing BFB or BFBΔ3, the ratio of reporter to *Malat1* fluorescence was measured by Flow-FISH [35] at 0, 1.5 and 3 h of chase. Each distribution was scaled to its peak. The BFB clone was also assayed without induction.

Prescreen RT–qPCR measurements were normalized to *Gapdh* and to the 45-min value. In a separate experiment with ActD or doxycycline washout, reporter abundance at 4 h was compared with abundance at 45 min by RT–qPCR and Flow-FISH. Both measurements were normalized to *Malat1*.

#### Genome-wide BFB RNA screen by Flow-FISH

The Brie library [37] was introduced into Cas9-expressing cells carrying inducible BFB and the reverse tetracycline transactivator. On days 5 and 7, the reporter was induced for 90 min and doxycycline was washed out. Four hours later, cells were fixed in 3.7% formaldehyde for 10 min at room temperature and washed three times in PBS. At 40 °C, BFB and *Malat1* probes were hybridized for 16 h, followed by preamplifier, amplifier and label probes for 1.5 h, 1.5 h and 1 h, respectively.

Cells were passed through a 70-µm filter, and BFB (Alexa Fluor 647) and *Malat1* (APC-Cy7) signals were measured. Cells with the highest and lowest BFB-to-*Malat1* signal ratios were collected by sorting (10% in each fraction). On day 5, one collection tube from the bottom 10% was excluded because it contained unsorted cells.

Figure 2B shows the gates for a representative sort.

Guide DNA was amplified with KAPA for 25 cycles at a 65 °C annealing temperature, using staggered forward primers and a distinct index for each upper and lower fraction from days 5 and 7. The day-5 amplicons were pooled, gel-purified and sequenced. The day-7 high and low libraries were sequenced in separate MiSeq runs. Guide counts were kept separate by fraction and day.

The two BFB-high samples were compared with the two BFB-low samples by MAGeCK test (v0.5.9.4) [36], with normalization to 1,000 nontargeting guides. For all 19,674 entries, log_2_(BFB-high/BFB-low) was plotted against the MAGeCK positive-selection rank. Selection was based on reporter abundance at the chase endpoint.

### Affinity purification and mass spectrometry

#### Capture of tagged BFB and BFBΔ3 nascent chains

Doxycycline-inducible ALFA–XTEN80–BFB or ALFA–XTEN80–BFBΔ3 was expressed in cells with catalytically inactive CNOT7. Lysates were separated on 10–50% sucrose gradients. Heavy polysome fractions containing translating reporter RNA were collected, pooled and concentrated over a 1 M sucrose cushion. Pellets were resuspended in 500 µL of RNC buffer (20 mM HEPES pH 7.5, 100 mM KCl, 5 mM MgCl_2_, 2 mM DTT). ALFA-tagged nascent chains were captured on ALFA Selector ST beads for 2 h at 4 °C, and the beads were washed four times in RNC buffer. Four matched BFB and BFBΔ3 pulldown pairs were analyzed by tandem mass tag (TMT) proteomics [77]. After three PBS washes, bound protein was digested overnight at 37 °C in 200 mM EPPS with trypsin (Thermo Scientific 90305, 1:50 enzyme:substrate). The supernatant was pooled with one EPPS wash.

Peptides were labeled with TMT (Thermo Scientific 90406), pooled and desalted. Tandem mass spectra were acquired on an Orbitrap Eclipse with FAIMS and searched with Comet [78] against mouse UniProt [79], reversed sequences and contaminants, allowing two missed cleavages and variable methionine oxidation. Peptide-spectrum matches were filtered at a 1% false discovery rate (FDR) by target–decoy [80] and linear discriminant analysis. Proteins were retained at <1% FDR, and peptides with summed signal-to-noise >90 were quantified.

Signal-to-noise was summed for groups with ≥2 peptides. For each sample, the reference was the mean signal across 70 cytosolic structural ribosomal proteins. Intensities were multiplied by the mean of the eight references divided by the sample’s reference. Mitochondrial ribosomal proteins, RACK1, DAP3 and ribosome-binding or biogenesis factors were excluded from the reference.

Of 284 proteins quantified in all four pairs, the 70 ribosomal references, the bait and the anti-ALFA nanobody were excluded from testing. For the remaining 212 proteins, limma (3.66.0) [72] was used to fit log_2_ intensities with terms for reporter and experiment. Two-sided moderated *t* tests used default empirical Bayes settings and Benjamini–Hochberg correction across the 212 proteins (adjusted *P* < 0.05). For ANKRD17, the adjusted *P* was 0.308 without normalization and 0.082 after normalization to the FOS bait. The day-5 and day-7 MAGeCK log_2_ fold changes were averaged and matched to proteins by case-insensitive gene symbol. Proteins without a score were retained.

Four plates per construct were used for the anti-FLAG M2 pulldown and eight for the ALFA pulldown. RNA was extracted from each fraction with TRIzol for sequencing. Log_2_ RNA counts were compared across cytoplasm, IP input and captured material (FLAG-peptide eluate for 3×FLAG or bead-bound material for ALFA) without normalization to input.

#### Affinity-purification proteomics of ANKRD17 and BFP

Three eluates per group were analyzed for BFP–ALFA, WT ALFA–ANKRD17 and two mutant ALFA–ANKRD17 groups sorted for low or high mCherry expression. In the short linear motif (SLiM) mutant, PIGTER (residues 2426–2431) in human ANKRD17 was replaced with six alanines, with the adjacent SAR sequence retained. Only mouse protein entries with ≥2 unique peptides in at least one eluate were tested.

The log_2_ summed intensities were fitted with proDA [81]. Candidates were required to have greater recovery with WT than with BFP at FDR < 0.05 in the four-group fit and < 0.10 in the WT–BFP fit. Fifteen sets containing ≥3 of 627 eligible genes were tested by directional, rank-based cameraPR (limma 3.66.0, intergene correlation 0.01) [82], with each gene represented by its largest-magnitude signed statistic. Benjamini–Hochberg correction was applied across sets. Eight CCR4–NOT protein entries, including a CNOT11 fragment, were detected across the 12 eluates. Missing intensities were not imputed.

Detected intensities were summed per eluate for the 60S (45 assignments) and 40S (33 assignments) subunits. For each subunit, the WT–BFP difference in mean log_2_ summed intensity was calculated with a standard error derived from both group variances. The log_2_(60S/40S) ratio was tested by a two-sided Welch *t* test, with Benjamini–Hochberg correction across four contrasts.

For the high-mCherry SLiM mutant versus low-mCherry WT comparison, sample median offsets were estimated from 373 shared proteins, excluding cytosolic ribosomal proteins, ANKRD17 and PRPH. Offset-adjusted log_2_ summed intensities were fitted with two-group proDA (1.24.0), with missing values retained. Bait and trypsin were excluded. Benjamini–Hochberg correction was applied across 761 mouse prey proteins with ≥2 unique peptides and ≥2 measured intensities. FDR < 0.05 and an absolute log_2_ difference ≥ 1 were required.

Eluate log_2_ prey-to-bait ratios were modeled separately, with correction across the same 761 prey proteins. Seven CCR4–NOT estimates are reported with one model SE each. The CNOT11 fragment was excluded because at most one unique peptide was detected per eluate. Induction differed, and ∼5.8-fold more bait was recovered in mutant-high than in WT-low eluates. Eluates were compared without matched input-proteome or nuclease controls.

### Perturbation and rescue of RNA decay

#### Endogenous tagging and acute depletion of ANKRD17

An N-terminal 2×HA–FKBP12(F36V) tag was introduced at *Ankrd17* in NIH-3T3 cells. A repair donor carrying a P2A-linked puromycin resistance cassette [83] (2 µg) and two PX459 guides [84] (1 µg each, TCTTCCCGCGGGGATGGAGA and CGTCGCCTTCTCCATCCCCG) were delivered with Lipofectamine 2000. Cells were replated after 24 h and placed under puromycin selection the next day. Resistant cells were seeded at a mean of 0.3 cells per well. Clones were screened by immunoblotting with and without dTAG-13, and one clone was selected as the ANKRD17-degron line.

The region spanning the intended insertion site was amplified. Nanopore reads were classified against WT and knock-in sequences as WT, indel, intended knock-in, structurally abnormal or unclassified.

Recurrent nonreference products were identified in matched parental samples. Because the donor also contained the full 1,280-bp knock-in amplicon, the fraction of amplified molecules carrying the insertion could be estimated, but not the genomic copy number of the tagged allele.

Before stimulation, serum-starved cells of the selected clone were left untreated or exposed to dTAG-13 for 0.5, 1 or 2 h. Whole-cell lysates were probed for tagged ANKRD17 and vinculin.

In BBF, the *HBB* 5′ UTR and coding sequence are followed by *FOS* 3′ sequence encompassing the AU-rich element (ARE). In these cells, BFB RNA was measured within the human *FOS* coding region and BBF RNA within the *FOS* 3′ UTR. dTAG-13 or dTAG-NEG was added 30 min before serum, and triptolide was added 30 min after serum. Reporter RNA sampled at 30-min intervals from shutoff through 2 h was normalized to *Malat1* and to each reporter’s abundance at shutoff.

One five-point chase was collected per reporter and treatment. Technical SD was propagated from duplicate target and reference wells and is reported on the log_2_ scale.

#### ANKRD17 transgene rescue

BFB RNA was measured in ANKRD17-degron cells expressing doxycycline-inducible WT or 6×A human ANKRD17. Both rescue lines were sorted for high mCherry fluorescence. Control cultures and cultures treated with dTAG-13 alone or with doxycycline were sampled at shutoff (45 min after serum) and hourly for 3 h. Within each harvest and treatment, RNA was normalized to *Malat1* and its shutoff value. The mean and SEM of log_2_ relative abundance were calculated across three paired harvests. For each line and harvest, the fraction of BFB mRNA remaining at 3 h with dTAG-13 plus doxycycline was divided by that with dTAG-13 alone. Ratios were plotted on a log_2_ scale. The median percentage reduction was calculated as 100 × (1 − median ratio). The WT measurements in Fig. S8F are the same as those in Fig. 3B.

#### Allele-specific *Fos* mRNA decay

In *Fos* clones 1–6, genomic PCR products spanning the edited locus were sequenced. Separate RT–qPCR assays measured transcripts retaining the ARE or carrying the 133-nt deletion. One cDNA sample per clone and guide (*Rosa26*, *Ankrd17* or *Cnot1*) was assayed at 0, 30, 60 and 90 min after triptolide. RNA was normalized to *Malat1* and the matched 0-min value. For each clone and allele, 90-min retention with the *Ankrd17* guide was divided by that with the *Rosa26* guide. Technical SD was propagated from duplicate wells on the log_2_ scale and converted to ratio limits. Clone 6 lacked an ARE-retaining allele. Clone 2 had the median response of the deleted transcript among clones 1–5.

#### Nanobody tethering and T2A reporter assays

In cells with endogenous ANKRD17 tagged with ALFA and FKBP12(F36V), BFB or BFBΔ3 was expressed as a fusion to WT or binding-deficient NbALFA. In one experiment, three series were collected per treatment (dTAG-NEG or dTAG-13), with different wells harvested at each time (BFBΔ3 shown in Fig. 5C). Within each series, RNA from reporters fused to WT or binding-deficient nanobodies was normalized to *Malat1* and the corresponding baseline.

Harvest times were 0, 1, 2 and 3 h after triptolide addition. The mean and SEM of −ΔΔCq were calculated across series.

In a separate experiment with cells expressing ALFA-tagged ANKRD17 (Fig. S8A), NbALFA was fused to the C terminus of intact BFB, or active or mutant T2A (GP→AA) [83] was placed between N-terminal NbALFA and BFBΔ3. Each reporter was paired with a binding-deficient control carrying S57A, E58S, R59G, R65D and D112V. At 0, 1, 2 and 3 h after triptolide, RNA was normalized to *Malat1* and the matched baseline. The mean and SEM were calculated across wells in one experiment (*n* = 3 biological replicates per condition and time point). Ribosome skipping at the T2A site was not quantified.

#### Signal-sequence reporters and fluorescence imaging

In ANKRD17-degron cells expressing GRN–BFB with the WT or A9D progranulin signal peptide [49], the reporter’s *HBB* 3′ UTR was quantified at 0, 1, 2 and 3 h after triptolide under dTAG-NEG or dTAG-13.

Reporter RNA was normalized to *Malat1* and the matched baseline.

Triplicate wells were averaged within each experiment. The mean log_2_ abundance across the three independent chases was back-transformed to obtain the geometric mean. SEMs were calculated across chases on the log_2_ scale. For A9D GRN–BFB, decay rates were fitted per chase using all four time points (0–3 h). The apparent half-life was calculated from the mean of the three rates per treatment.

FOS, PDI and F-actin were imaged in NIH-3T3 cells with a 63×/1.40 oil objective. Maximum-intensity projections of three consecutive planes were cropped identically across channels. The 10-µm scale bars were calibrated from image metadata. FOS and PDI display limits and actin gain were adjusted for qualitative comparison. Because the A9D reporter lacked an independent marker, localization was assessed from the distribution of total FOS staining relative to PDI.

#### Reporter and endogenous RNA after CNOT1 depletion

An NIH-3T3 clone bearing FKBP12(F36V)-tagged CNOT1 coexpressed BFB and BFBΔ3. Cells were treated with DMSO or dTAG-13, and ActD was added 45 min after serum stimulation. Each reporter was measured separately by RT–qPCR in technical duplicate every 45 min from shutoff through 3.75 h after serum. Measurements were normalized to *Malat1* and expressed as the log_2_ fold change from the shutoff value for the same reporter and treatment.

In three independent chases of endogenous *Fos* in the same clone, DMSO or 500 nM dTAG-13 was added 30 min before serum and ActD was added 30 min after serum. Within each experiment and treatment, *Fos* RNA was normalized to *Malat1* and to its value at ActD addition. The mean and SEM of the log_2_ fold change were calculated at 30-min intervals from 0.5 to 2.5 h after serum.

Lysates from this clone were collected under each treatment from 0 to 2.5 h after serum and analyzed by immunoblotting. CNOT1 and vinculin were blotted on separate gels from different chases. Vinculin therefore does not serve as a lane-matched loading control for CNOT1.

#### *Csde1* interference in fibroblasts

NIH-3T3 ZIM3–dCas9 [85] cells carrying a control guide or a guide targeting *Csde1* were treated with ActD with or without anisomycin 1 h after serum stimulation. *Fos* RNA was measured at drug addition and 0.5, 1, 2 and 3 h later and normalized to *Gapdh* and the common pre-inhibitor sample for each guide. In companion wells, CSDE1 and β-actin were probed at 0, 1, 2, 3 and 4 h after serum with Abcam rabbit and mouse antibodies, respectively (1:1,000 each).

BFB-expressing CRISPRi cells carrying a control guide or a piggyBac-delivered guide targeting *Csde1* were sampled before serum addition and every 45 min through 3.75 h. Drug treatment began at 45 min. These time courses were used to compare RNA abundance between guides without estimating decay rates. BFB and endogenous *Fos* RNA were measured in the same samples and normalized to *Malat1* and to each transcript’s 45-min value for the same guide.

Each guide experiment included one time course per condition. Values are shown on the log_2_ scale with error limits estimated from duplicate wells.

#### RNA decay in cells expressing catalytically inactive CNOT7

BFB and BFBΔ3 RNA were measured at 45-min intervals from 45 to 225 min after serum stimulation in ActD-treated reporter clones. In cells expressing catalytically inactive CNOT7, RNA was sampled at the same intervals after doxycycline washout (Fig. S4C). In each series, reporter RNA was normalized to *Malat1* and to the 45-min sample.

Two NIH-3T3 lines carrying a construct encoding catalytically inactive CNOT7 were assayed in parallel with and without doxycycline induction (Fig. S4B). ActD was added 30 min after serum stimulation.

Endogenous *Fos* RNA was measured in duplicate at shutoff and every 30 min for 2 h. Abundance was normalized to *Malat1* and to the matched shutoff sample. For each induction condition, the mean and range of log_2_ fold changes across the two chases are shown.

#### Polysome fractionation

BFB and hairpin-BFB were compared in serum-stimulated NIH-3T3 cells. Lysates were fractionated on sucrose gradients, absorbance was monitored at 260 nm, and reporter RNA was assayed in each fraction. The share of total reporter RNA recovered in each of the 12 fractions was plotted, with fractions 9–12 marked as heavy polysomes.

Cells of the CNOT1-tagged clone coexpressing BFB and BFBΔ3 were treated with DMSO or dTAG-13 and harvested 2 h after serum stimulation. For each reporter and for endogenous mouse *Fos* RNA, the signal in each fraction was divided by the sum of the signals in all 12 fractions. Fractions were located on the absorbance trace by elution volume.

In ANKRD17-degron cells treated with DMSO or dTAG-13, absorbance profiles were recorded at 0, 1 and 2 h after serum. Profiles from a separate series are shown alongside anti-HA ANKRD17 blots of fractions 1–8.

GRN–BFB reporters carrying the WT or A9D progranulin signal peptide were analyzed on separate gradients. For each of the 12 fractions, the percentage of recovered reporter RNA was plotted at the marked elution volume.

### RNA immunoprecipitation (RIP) and transcriptome sequencing

#### Native RNA recovery by bait and treatment

ALFA–ANKRD17 or BFP–ALFA was expressed in the *Ankhd1*-knockout derivative of the ANKRD17-degron line treated with dTAG-13. BFB was quantified by transcript-specific reads and endogenous *Fos*, *Fosb*, *Fosl1* and *Fosl2* by mouse gene ID. Standard size factors were estimated from endogenous counts across all 18 libraries, including six from the ALFA–ANKHD1 group. Three matched input–eluate pairs per bait were analyzed by negative-binomial regression with pair intercepts and bait-specific eluate coefficients. Enrichment is reported as log_2_(eluate/input) with 95% Wald intervals. Bait differences were tested by two-sided Wald tests with Holm correction across five RNAs.

In a separate RIP experiment, ALFA-tagged WT ANKRD17 or its six-alanine SLiM mutant was expressed in the same cell line treated with dTAG-13. Matched input and eluate were collected from three independent cultures per construct. Enrichment, log_2_(eluate/input), was estimated in a DESeq2 model of 24 libraries from four rescue groups, with pair intercepts and group-specific eluate coefficients. Luciferase counts were divided by the relative spike amount (1 for input and 0.1 for eluate), and size factors were scaled to a geometric mean of one. Spearman’s ρ was calculated across 11,014 mouse genes with finite estimates and a mean input count of at least 10 in each group after median-ratio normalization. BFB and BBF were plotted separately.

In one native ALFA–ANKRD17 RIP experiment, dTAG-13 was compared with DMSO. In a separate experiment, cells treated with harringtonine for 20 min or puromycin for 5 min were compared with a shared untreated control. Reads were uniquely aligned with Subjunc 2.1.1 [86] to Ensembl GRCm39 release 115 plus luciferase and deduplicated by UMI. Strand-specific exonic reads were counted by Ensembl gene ID with featureCounts. Reporter transgenes were excluded from the reference.

For each experiment, a DESeq2 1.50.2 model was fitted with treatment–fraction coefficients and no intercept. At least 10 counts in ≥2 libraries and ≥50 counts in total were required per gene. Three DMSO input–eluate pairs were used for the dTAG-13 comparison. Three unpaired high-salt eluates and their wash fractions were modeled separately with regular control inputs. Control log_2_(eluate/input) was subtracted from the corresponding treated value.

Each library’s spike size factor was its luciferase count divided by the geometric mean luciferase count across the experiment. High spike fractions and low RNA counts in the eluates limited interpretation to relative recovery. With standard endogenous normalization, 12,595 finite contrasts were matched by Ensembl ID. Harringtonine effects were regressed on puromycin effects by ordinary least squares.

Spearman’s ρ and Pearson’s *r*^2^ were also calculated. Untreated samples were shared between contrasts. For *Fos*, *Fosb*, *Fosl1* and *Fosl2*, spike-normalized log_2_ treatment-by-fraction contrasts (β) and their 95% Wald limits were converted to percentages of control recovery (100 × 2^β^). Three matched input–eluate pairs per arm were used for depletion. Two treated pairs and three untreated pairs were used for puromycin.

For WT BFB at 1 h after serum, counts were pooled across three RIP–MPRA replicates. Within each fraction, 0.5 was added to the exact WT canonical-junction count before division by the spike count. Normalized IP/input was expressed as a percentage of untreated recovery. The spike was added after fractionation, so these values compare treatments and do not measure the fraction of total input RNA captured.

For the library-wide comparison at 1 h after serum, 108-nt designs were retained if the exon 3–4 junction was matched exactly, ≥2 counts per million were observed in at least two of three inputs per arm, and at least one read was detected in an untreated IP (6,586 reporters). Within each lysate, IP/input was calculated after both counts were normalized to the synthetic spike. Ratios were averaged across three independent lysates per treatment, and each treated mean was divided by the untreated mean. The log_2_ recovery ratio was plotted against the mean spike-normalized count on a log_10_ scale.

Reporters without treated IP reads were counted as zero for median recovery and omitted from the logarithmic plot (661 after dTAG-13 and 260 after puromycin).

For gene-wise comparisons of RIP with input, counts from the five input–eluate pairs were modeled with standard endogenous size factors, pair intercepts and separate eluate coefficients for untreated and puromycin-treated cells. The 12,100 genes with ≥10 counts in ≥2 of the ten libraries and ≥50 counts in total were retained. Unshrunken log_2_(eluate/input) was plotted against mean log_2_(normalized input count + 0.5), with enrichment or depletion highlighted at Benjamini–Hochberg adjusted *P* < 0.05.

For the within-treatment comparisons in Fig. S9A, ≥50 total reads per mouse gene across the run and ≥10 reads in at least two libraries were required. Each library was scaled to 10,000 luciferase spike reads. The mean eluate count was divided by the mean input count across the three dTAG-13 pairs or the two puromycin pairs. The log_2_ ratio was plotted against log_2_ mean abundance across both fractions. Input reads were detected for all eligible genes. Genes with no eluate reads were plotted separately without a pseudocount (4,166 of 13,441 after dTAG-13 and 946 of 12,595 after puromycin).

For Gene Ontology (GO) slim analysis [87], each category was compared with other annotated mouse genes in the same aspect. Unambiguous assignment, finite standard-normalized enrichment and an available adjusted *P* value were required. Median log_2_(eluate/input) was plotted for DMSO controls from the eight-group model. Competitive voom–CAMERA [82, 88] tests were based on 24 libraries, eight treatment–fraction effects and two terms for the three matched DMSO input–eluate pairs. Standard DESeq2 normalization ratios were used, and the intergene correlation was estimated separately for each category. Benjamini–Hochberg correction was applied across 45 prespecified tests. Of the 17 terms meeting the 5% FDR threshold, the 14 in the cellular component and molecular function categories are shown.

#### Comparing reporter decay with ANKRD17 RNA immunoprecipitation

For untreated reporter RIP at 1 and 2 h after serum stimulation, log_2_(eluate/input) was estimated with DESeq2 using positive-count size factors. At each time, ≥2 counts per million in at least two of three inputs and ≥10 reads in at least two of three eluates were required. The matched WT enrichment was subtracted from each reporter’s enrichment at each time point, and the two differences were averaged. Of the 6,606 non-WT reporters with 108-nt inserts in the triptolide assay, 6,502 met the RIP criteria. All 284 variants with 114-nt inserts also qualified, giving 6,786 variants. WT was plotted separately.

Across 12 overlapping design classes, RIP enrichment was compared with dTAG-NEG rates and with slowing after ANKRD17 depletion in the separate triptolide chase. For the positional analysis, all codon variants encoding Lys or Arg at the varied site were excluded, including 48 synonymous variants. This left 1,880 of 2,156 sense-codon variants. At each of 36 positions, RIP enrichment and slowing were summarized by their respective medians and IQRs across eligible codons. Spearman’s correlation between treatment rates was calculated across 6,606 reporters. Each RIP correlation was calculated across 6,786 reporters, excluding the separate WT reference.

For comparison with ActD rates, exact canonical counts from three matched input–eluate pairs were fitted with terms for pair and fraction. Positive-count size factors were estimated with the WT reporter excluded. The eluate-count threshold was selected after inspection of the scatterplots. WT enrichment was subtracted within each fit before the 1- and 2-h differences were averaged.

ActD rate differences from WT were averaged across four cultures. For Fig. 4D, Lys and Arg were retained, but stops and substitutions encoding the WT amino acid were excluded. Codon eligibility was assessed separately for RIP and decay, and contrasts for eligible codons were averaged within each amino-acid substitution. At each FOS position, the mean and IQR were calculated across the 19 equally weighted replacements.

#### Transcriptome-wide RNA loss after ANKRD17 depletion

Fibroblasts expressing 2×HA–FKBP12(F36V)-tagged ANKRD17 were treated with dTAG-NEG or dTAG-13 before and throughout the triptolide chase. Triptolide was added 30 min after serum stimulation. Two wells per treatment were harvested at each time point in one experiment (0, 0.5, 1, 1.5 and 2 h after shutoff), yielding 20 libraries. Luciferase RNA was added after total RNA extraction.

For each well series, ln(UMI-deduplicated exonic counts/luciferase counts) was regressed on time across all five harvests by ordinary least squares with a free intercept.

A total of 9,927 nuclear protein-coding genes with at least 20 unique counts in each of the four baseline libraries and positive counts in all 20 libraries were included. The two signed rates were averaged per treatment. Slowing was defined as the mean apparent rate under dTAG-NEG minus that under dTAG-13.

Of these, 34 lacked matched RIP estimates. Excluding the engineered *Ankrd17* locus left 9,892 genes with finite ANKRD17 RIP estimates in DMSO-treated cells. Spearman’s correlation was calculated across all 9,892 genes, and slowing was regressed on RIP enrichment without weighting. A pointwise 95% confidence band for the fitted mean was calculated using HC3 standard errors [89].

Restricting the comparison to the 4,595 mRNAs that declined measurably in controls gave Spearman’s ρ = 0.382. For this analysis, mean log_2_ abundance across the two dTAG-NEG series had to fall by ≥0.50 units from 0 to 2 h with a fitted slope of ≤−0.15 log_2_ units/h. When the criteria were applied to one control series and slowing was estimated in the other, ρ was 0.318 or 0.317, depending on which series was used for selection.

For gene-level tests, negative-binomial models were fitted to the deduplicated counts in DESeq2 1.50.2 with size factors proportional to luciferase counts. Dispersions were estimated across nuclear protein-coding genes with at least 10 counts in three or more libraries. A separate mean was fitted for each treatment and harvest. Control RNA decline and slower loss with dTAG-13 were tested by one-sided Wald tests of the linear trends through the five harvest means. The larger of the two *P* values for each gene was adjusted across all 9,927 genes by the Benjamini–Hochberg procedure (adjusted *P* < 0.05). Of the 352 genes meeting both criteria, 351 are shown in Fig. 6C. The remaining gene was the engineered *Ankrd17* locus.

#### RNA recovery by position of the first ER-targeting feature

For unfractionated native RIP, standard DESeq2 estimates of log_2_(eluate/input) were matched between untreated and puromycin-treated cells. Finite estimates were available in both conditions for 904 genes encoding proteins with a signal peptide and 1,375 encoding proteins with a transmembrane segment but no signal peptide. The latter genes were grouped by the start position of the first transmembrane segment. Decile boundaries were determined before restricting the analysis to genes with finite estimates in both conditions. Means and SEMs were calculated across genes, with the same genes and median positions used in both conditions.

### Selective ribosome profiling

For selective ribosome profiling [42, 43] in NIH-3T3 cells, ALFA-tagged human ANKRD17 was compared with a BFP–ALFA control. In experiment 1, lysates were digested with micrococcal nuclease, and the 80S monosome and disome peaks were collected from sucrose gradients. For each construct, an aliquot of the pooled fractions was retained as input. Tagged complexes were captured on anti-ALFA resin, and RNA was extracted from the input and eluate. RNA between the 25- and 133-nt markers was selected on a 10% denaturing polyacrylamide gel (250 V, 55 min).

In experiment 2, two input–eluate pairs were collected for each of BFP–ALFA, ALFA-tagged human ANKRD17 and ALFA-tagged human ANKHD1. The first set of pairs was excluded because of low footprint recovery. Transgene-specific reads distinguished the ANKRD17 and BFP libraries in experiment 1 and the ANKRD17 and ANKHD1 eluates retained in experiment 2.

For mouse *Fos*, *Fosb*, *Fosl1* and *Fosl2*, footprint enrichment in the ANKRD17 eluate relative to input was calculated separately for each experiment (Fig. 5A,B). Sense fragments of 31–135 nt were retained if uniquely positioned on the spliced transcript. In experiment 2, endogenous *Fos* was distinguished from BFB by RNA-specific fragments. Each fragment was assigned to the codon containing its midpoint, calculated by adding half the fragment length, rounded down, to its 5′ position on the transcript.

Fragment midpoints were counted in complete 31-codon windows centered on successive codons, requiring ≥20 fragments per library. Profiles were aligned to the final codon of the basic leucine zipper (bZIP) domain. Counts were divided by each library’s total for 31–135-nt nuclear coding-sequence fragments, and enrichment was calculated as normalized eluate divided by normalized input. For endogenous transcripts, the geometric mean and range of the two estimates were plotted at each position. BFB coverage was sufficient only in experiment 2. The bracket from −10 to +30 codons marks the approximate length of nascent chain accommodated by the exit tunnel.

For the gene-level comparison, ≥64 ANKRD17 input fragments per gene were required in each experiment (Fig. S7A). The log_2_ IP/input ratios were averaged across experiments and matched by Ensembl gene ID to the consensus from three native ANKRD17 RIP experiments. The median log_2_ RIP enrichment across genes was subtracted before plotting (Fig. S7B).

For positional profiles (Fig. S7C–G), midpoint assignments and 31-codon windows were defined as in Fig. 5B, except that windows were truncated at coding-sequence ends. At least 20 footprints per window were required in each contributing input and IP library. In C, E and F, counts were normalized to nuclear coding-sequence library depth before IP/input was calculated. In C and E, coverage was required in both experiments, and the two ratios were summarized by their geometric mean and range at each position. Dotted profiles in E and F are geometric means across eligible endogenous genes at each position. In E, the geometric mean of the two experiment-specific means was used.

Only experiment 2 was used for panels D and G. Counts were normalized to the geometric mean number of spike-in reads per fmol in each library before IP/input was calculated. These ratios are relative to the material loaded for sequencing. In D, genes were aligned by start or stop codon. At least 100 genes with sufficient coverage in all four libraries were required at each position. The same genes were used for both captures. The mean and the 25th and 75th percentiles were calculated across genes on the log scale and then back-transformed.

In panel F, coverage was sufficient only in experiment 2, at codons 1–380 for BFB and 13–147 for BBF. For each reporter and window, a 95% Agresti–Coull interval [90] was calculated for the fraction of IP reads among all IP and input reads. The limits were converted to odds and scaled by the ratio of input to IP library depths. The pointwise intervals reflect read-sampling uncertainty at the observed library depths.

### Protein structure and predicted interfaces

#### AlphaFold 3 models of ANKRD17 and FOS

Five AlphaFold 3 models [41] of full-length mouse ANKRD17 (2,603 residues) and FOS (380 residues) were analyzed. Residue pairs were counted as contacts if interchain heavy atoms were within 5 Å, each residue had a mean predicted local distance difference test score (pLDDT) ≥50 and predicted aligned error (PAE) was ≤15 Å in both directions. For candidate salt bridges, an Asp/Glu side-chain oxygen was also required within 4 Å of a Lys/Arg side-chain nitrogen. The top-ranked model is shown in Fig. 4C. The larger directional value was used for each pair in the local PAE map.

Cβ proximity within 8 Å (Cα for glycine) was also scored without confidence filtering. For each pair of 25-residue ANKRD17 and 10-residue FOS windows, the number of models supporting each contact class is represented by square area. For each of the 30 pairs of six basic FOS residues and five ANKRD17 glutamates, the number of models meeting the salt-bridge criteria was recorded, including zero.

#### Electrostatic surface of the first ankyrin-repeat array

In ChimeraX [91], Coulombic potential (−10 to +10 kcal mol^−1^ e^−1^) was mapped onto mouse ANKRD17 residues 229–721 with a 1.4-Å offset and a distance-dependent dielectric coefficient of 4. The surface was generated on a 0.24-Å grid with a 1.4-Å probe and one smoothing pass (0.012). FOS residues 131–160 are shown in cartoon representation at the same scale in two views rotated 180° apart.

#### Predicted buried surface area and RNA enrichment

Buried surface area was calculated with FreeSASA 2.2.1 [92] (Lee–Richards [93], 20 slices, 1.4-Å probe, ProtOr [94]). For each model, the solvent-accessible area of the complex was subtracted from the summed areas of the two chains in their modeled conformations. The five estimates were averaged for each pair.

Of 4,974 pairs with control RIP measurements and Ensembl protein lengths, 4,058 met the mean normalized input count threshold of ≥5 in both control groups and 4,530 met this threshold after puromycin treatment. For the control comparison, log_2_(IP/input) was averaged across DMSO-treated and untreated cells. The puromycin comparison was restricted to the experiment with the untreated control. For each condition, RIP enrichment estimated with standard DESeq2 normalization was regressed on log_10_(mean buried surface area) by ordinary least squares. Spearman’s ρ was calculated separately for each condition. Restricting both analyses to the same 4,056 genes gave similar results (ρ = 0.40 in controls and −0.08 with puromycin).

#### ER targeting and predicted interactions with ANKRD17

Proteins with a signal peptide or transmembrane segment were selected from reviewed mouse UniProt entries. Ambiguous annotations and mitochondrial, peroxisomal and putative tail-anchored proteins were excluded. Putative tail anchors were defined by the absence of a signal peptide and a single transmembrane segment starting after residue 80 and ending within 40 residues of the C terminus.

Further evidence of ER targeting was required from UniProt localization or topology annotations for mouse or a one-to-one human ortholog, a curated mouse Gene Ontology cellular component annotation, or Sec61β proximity-specific ribosome profiling of the human ortholog [95] (at least twofold enrichment and ≥100 input reads). The 5,284 mouse genes meeting these criteria defined the reference set used to identify ER targets in Figs. 6B,C, S8G and S9C.

For Fig. S9C, 4,056 genes were retained that met the input threshold in both control datasets and after puromycin treatment. For each gene, log_2_(IP/input) was averaged across the DMSO-treated and untreated controls. The 760 genes encoding ER-targeted proteins and the other 3,296 genes were grouped together into deciles of mean predicted buried surface area, keeping ties together. The same deciles were used in both conditions. For each group and condition, mean log_2_(IP/input) was plotted at the median interface size of each decile. Within each decile and condition, the geometric mean RIP enrichment of the ER targets was divided by that of the other genes. The ten ratios were summarized by their geometric mean for each condition.

Of the 1,375 genes in Fig. 6E encoding proteins with a transmembrane segment but no signal peptide, 402 were included in the ER subset in Fig. S9C. Within this subset, Spearman’s ρ was calculated between the start position of the first transmembrane segment and RIP enrichment separately for each condition. For partial correlations, each set of ranks was regressed on the ranks of modeled protein length and predicted interface size, and the residuals were correlated.

The 95% percentile intervals were estimated from 10,000 bootstrap samples of genes, with both conditions kept together. For Fig. S9C, genes were resampled within each group and decile. For the correlations, all 402 genes were resampled together and ranks were recalculated in each sample.

### Additional analyses

#### Animal ethics and primary cortical neuron cultures

All animal procedures were approved by the Harvard Medical Area Standing Committee on Animals (protocol no. IS00000074-9).

Primary cortical neurons were prepared from C57BL/6 mouse embryos at embryonic day 16.5 (E16.5) essentially as described previously [96]. Neurons from 10 embryos of both sexes were pooled. [Cortical dissection and dissociation, plating substrate and density, culture medium and maintenance conditions.]

#### Neuronal RNA time courses

The neuronal time-course comparison included a scrambled shRNA and two shRNAs targeting *Ankrd17* (sh5 and sh6). At 10 days in vitro, mouse cortical neurons were stimulated with KCl for 1 h before triptolide addition. RNA was collected at 0, 1.5, 3 and 4.5 h (one library per construct and time point, without an external spike-in). Reads were trimmed with fastp [97] (≥50 nt) and uniquely aligned with Subjunc 2.1.1 to Ensembl GRCm39 release 115 plus construct sequence. Automatic adapter detection was disabled for one sh5 library to avoid trimming endogenous *mt-Atp6* sequence. After deduplication of 14-nt UMIs by UMIcollapse directional adjacency [98, 99], strand-specific exonic reads were counted. DESeq2 median-of-ratios size factors were used for knockdown estimates and *Fos* time courses. Normalized *Fos* counts were expressed as log_2_ fold changes from triptolide addition.

## Acknowledgments

We thank Lianne W. Blodgett, Eric C. Griffith, G. Jordan Ray, Daniel H. Lin, Jingjie Hu, Glenn W. Li, and Jimmy Ly for scientific discussions and comments on the manuscript, Mohamed A. El-Brolosy for advice on Flow-FISH, and J. Bruno Gegenhuber, Joshua C. Tycko, and Xiaoli Wu for experimental advice and reagent sharing. At the Whitehead Institute for Biomedical Research, we thank the Genome Technology Core for sequencing, Heather R. Keys and the Functional Genomics Platform for assistance with the CRISPR screen, and Patrick Autissier of the Flow Cytometry Core Facility for assistance with cell sorting. We also thank the Taplin Biological Mass Spectrometry Facility and the Thermo Fisher Scientific Center for Multiplexed Proteomics at Harvard Medical School for proteomic analyses.

## Funding

This work was supported by grants from the National Institutes of Health (R35NS143029 to M.E.G.). C.Y.S. was supported by NIH training grant T32NS007473 and is a Merck Fellow of the Helen Hay Whitney Foundation. A.L. was supported by NIH award K00CA234921.

D.P.B. is an investigator of the Howard Hughes Medical Institute.

## Author contributions

All authors conceived the project. C.Y.S. and A.L. designed and performed the experiments and analyzed the data. D.P.B. and M.E.G. supervised the project. All authors wrote and edited the manuscript.

## Supplementary information

**Figure S1.**
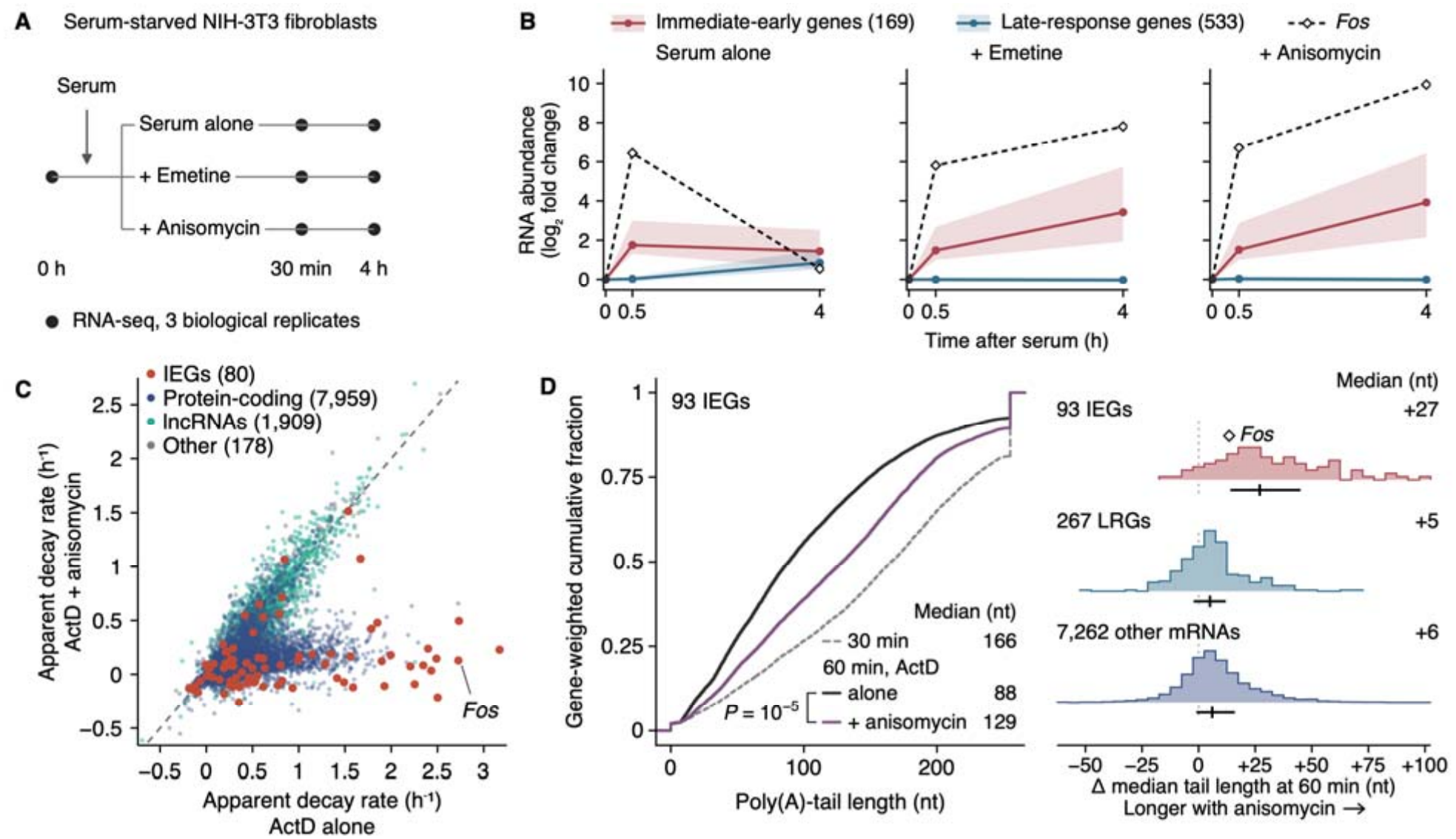
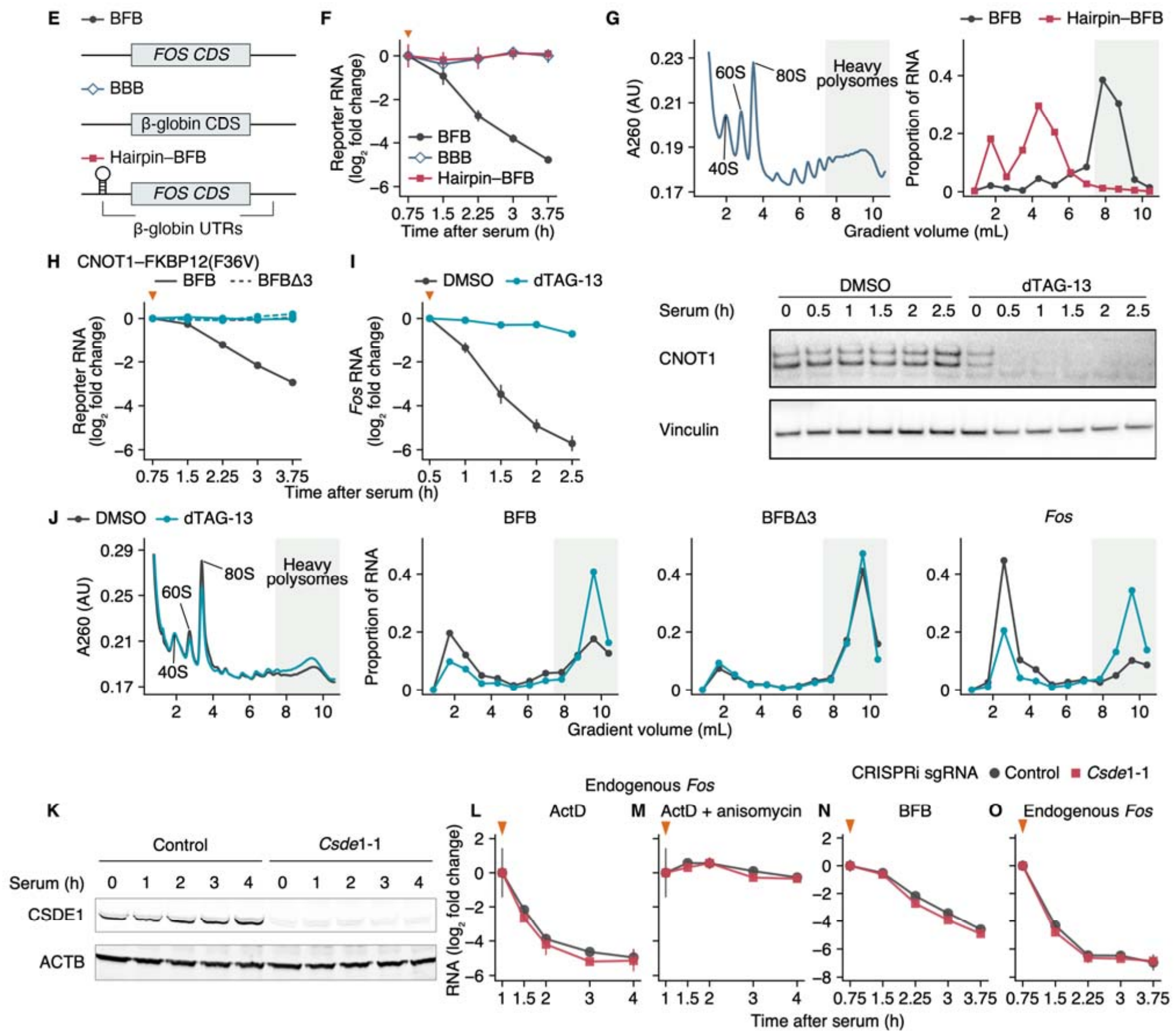
Serum induction and translation-dependent decay of *Fos* mRNA. **(A)** Serum-starved NIH-3T3 fibroblasts were sampled for RNA-seq at baseline and 30 min and 4 h after adding serum alone or with emetine or anisomycin (*n* = 3 biological replicates). Within each replicate, the three treatments shared one prestimulation sample. **(B)** Median log_2_ fold change in RNA abundance from prestimulation for 169 immediate-early genes (IEGs) and 533 inhibitor-sensitive late-response genes (LRGs). Shading spans the interquartile range across genes. Open diamonds joined by a dashed line show *Fos*, one of the IEGs. **(C)** Apparent RNA decay rates for 10,126 genes in NIH-3T3 cells treated with actinomycin D (ActD) alone or with anisomycin. Red marks the 80 IEGs with decay measurements. Blue marks other protein-coding genes, teal long noncoding RNAs and gray other biotypes. With anisomycin, the long noncoding RNA group showed a smaller median decrease in apparent decay rate than the protein-coding group. Points show the mean of separately fitted rates (*n* = 2 time courses) based on *Malat1*-normalized RNA measured at 0, 0.5, 1 and 1.5 h after shutoff. **(D)** Poly(A)-tail lengths measured by PAL-seq after serum stimulation. (Left) Cumulative distributions give equal weight to the 93 IEGs with at least 20 tail reads in each 60-min library. All met this cutoff at 30 min. The maximum absolute difference between the two 60-min curves was tested by permuting treatment labels among reads within each gene (one library per condition, two-sided *P* = 1.0 × 10^−5^). (Right) Change in each gene’s median tail length at 60 min (ActD plus anisomycin minus ActD alone). Histograms show the fraction of genes per 5-nt bin for 93 IEGs, 267 LRGs and 7,262 other protein-coding genes meeting the same cutoff. Medians (ticks) and interquartile ranges (bars) include values outside the plotted range. The diamond marks *Fos*. **(E)** BFB and BBB carry the human *FOS* and β-globin coding regions, respectively, between β-globin UTRs. In hairpin–BFB, a hairpin precedes the β-globin sequence in the 5′ UTR. **(F)** Reporter mRNAs in serum-stimulated NIH-3T3 cells. RT–qPCR measurements were normalized to *Malat1* and each reporter’s abundance at ActD addition, 45 min after stimulation (arrow). *n* = 1 biological replicate per reporter and time point. Bars show 95% technical intervals (Methods). **(G)** (Left) Absorbance at 260 nm after fractionation of lysates from serum-stimulated cells on 10–50% sucrose gradients. (Right) Distribution of each reporter mRNA across 12 fractions, expressed as a proportion of its total. Shading marks heavy polysomes (fractions 9–12). **(H)** BFB and BFBΔ3 were coexpressed in cells bearing degron-tagged CNOT1 (*n* = 1 biological replicate per treatment). In H and I, cells received DMSO or dTAG-13. Curves show log_2_ fold changes in *Malat1*-normalized RNA relative to each treatment’s value at ActD addition (arrows), 45 min after serum stimulation in H and 30 min in I. **(I)** (Left) Endogenous *Fos* mRNA in the same cell line. Points and bars show the mean and SEM (*n* = 3 biological replicates). (Right) CNOT1 and vinculin immunoblots from different chases. **(J)** Cells bearing degron-tagged CNOT1 were treated with DMSO or dTAG-13 and harvested 2 h after serum stimulation. (Left) Absorbance at 260 nm. (Right) Distribution of BFB, BFBΔ3 and endogenous *Fos* mRNAs across fractions. Normalization and shading as in G. **(K)** CSDE1 and β-actin (ACTB) immunoblots from companion wells of serum-stimulated NIH-3T3 cells expressing a control CRISPRi guide or one targeting *Csde1*. **(L–M)** Endogenous *Fos* mRNA in cells expressing the guides in K. ActD alone (L) or with anisomycin (M) was added 1 h after serum stimulation (arrows). RT–qPCR values were normalized to *Gapdh* and each guide’s 1-h sample, shared between treatments. In L–O, points show log_2_ fold changes (*n* = 1 biological replicate per guide and condition). Bars show technical relative-quantity limits from duplicate target and reference wells, scaled to the matched baseline. **(N–O)** In a separate experiment with the same guides, full-length BFB (N) and endogenous *Fos* (O) mRNAs were measured by RT–qPCR in the same samples and normalized to *Malat1* and each guide’s 45-min value. Arrows mark drug addition 45 min after serum stimulation.

**Figure S2.**
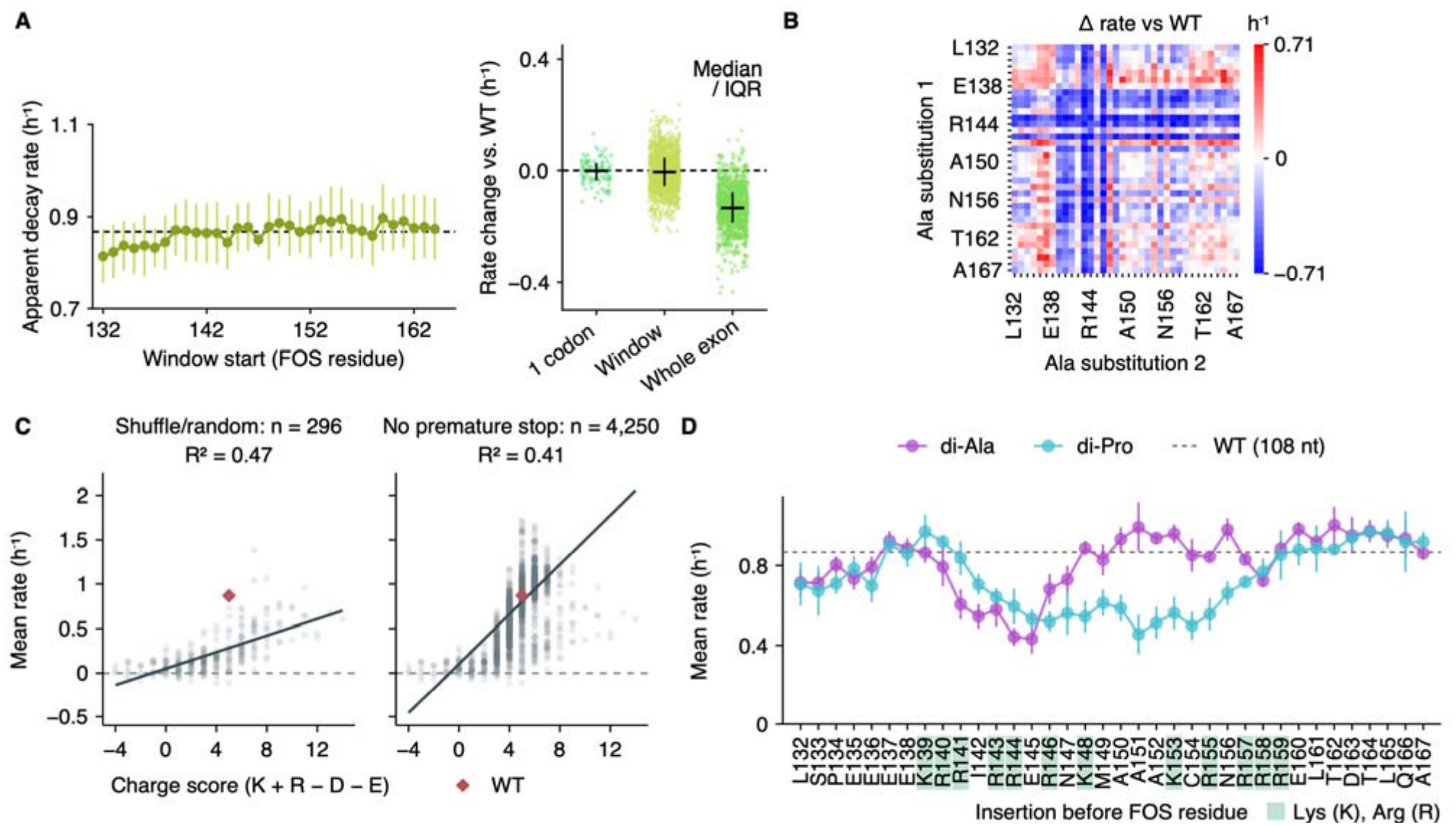
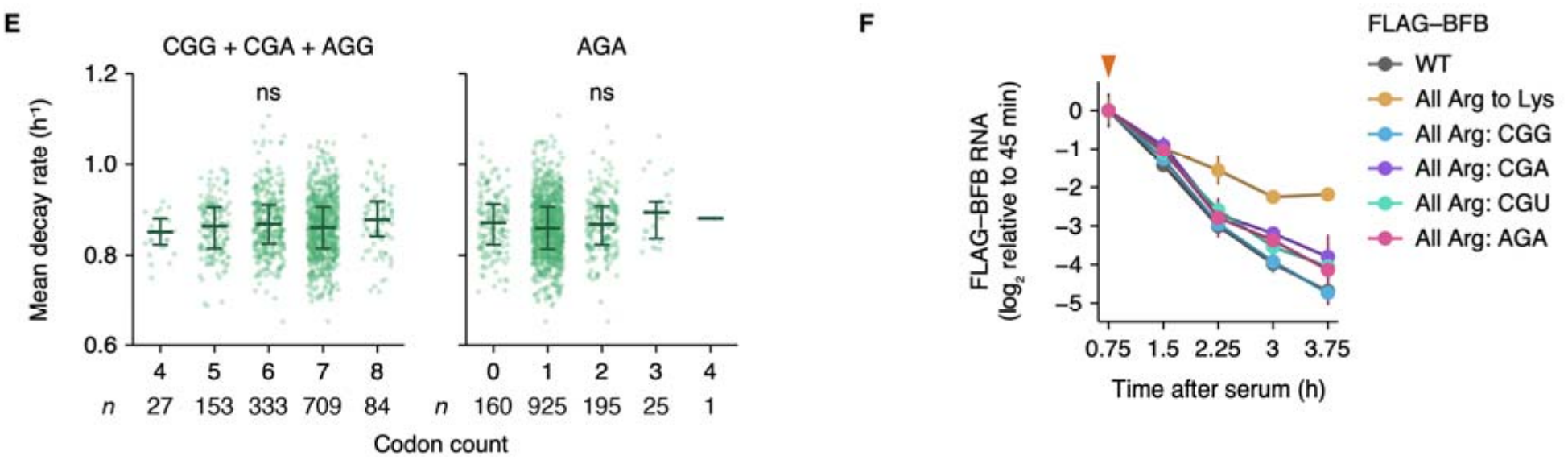
Effects of codon choice, peptide charge and dipeptide insertions on BFB mRNA decay. **(A)** Synonymous recoding of *FOS* exon 3. (Left) Mean and sample SD of apparent decay rates at 33 of the 34 three-codon windows. The dashed line marks WT. Each of 1,305 non-WT sequences retaining the terminal G was included in every compatible window. The window spanning the terminal codon was excluded (Methods). (Right) Median and interquartile range of rate changes from WT for 102 single-codon, 1,239 three-codon window and 1,000 whole-exon recodes. All whole-exon recodes changed the terminal G, so its effect cannot be separated from that of internal recoding. Only RNAs with the expected exon 3–exon 4 splice junction were counted. Continued splicing after shutoff could therefore affect the apparent decay rates. **(B)** Change in apparent RNA decay rate relative to WT for alanine substitutions across FOS residues 132–167. Single alanine substitutions lie on the diagonal and paired substitutions are mirrored across it. The 666 substitutions and pairs represent 631 distinct reporters with the expected splice junction. Color saturates at the 99.5th percentile of absolute changes. **(C)** Mean apparent decay rate versus the charge score of the 36-residue insert, (K + R) − (D + E). (Left) 296 shuffled or random sequences. (Right) 4,250 non-WT sequences without a premature stop codon. All inserts were 108 nt long, ended in G, had the expected splice junction and met the coverage criteria described in Methods. Lines and R^2^ values refer to the linear regressions of mean decay rate on charge score across reporters. WT (diamond) was excluded from both fits. **(D)** Apparent RNA decay rates after inserting di-alanine or di-proline before each indicated FOS residue. Points and bars show the mean and sample SD across four synonymous designs per site and insertion type. The 288 assignments represent 284 distinct 114-nt RNAs. For these longer inserts, only reads that extended across the downstream splice junction were counted. The dashed line marks the 108-nt WT reporter. **(E)** Apparent decay rates of 1,306 RNAs encoding the WT FOS exon 3 peptide and retaining the terminal G. (Left) Rates versus the combined number of CGG, CGA and AGG codons. (Right) Rates versus the number of AGA codons. Each point shows the mean rate for one RNA. Bars show the median and interquartile range for each group of *n* RNAs. Two-sided one-sample *t* tests compared culture-specific slopes with zero (*n* = 4 biological replicates, Holm-adjusted *P* = 0.356 and 0.0517, respectively). ns indicates adjusted *P* ≥ 0.05. **(F)** RT–qPCR time courses for six FLAG–BFB reporters. Four use a single codon (CGG, CGA, CGU or AGA) at all nine arginine sites. The other two retain the WT sequence or replace all nine arginines with lysine. Curves show log_2_ fold changes in *Malat1*-normalized RNA relative to the sample at ActD addition, 45 min after serum stimulation (arrow). *n* = 1 biological replicate per reporter. Bars show 95% technical intervals from duplicate wells scaled to the fixed baseline estimate.

**Figure S3.**
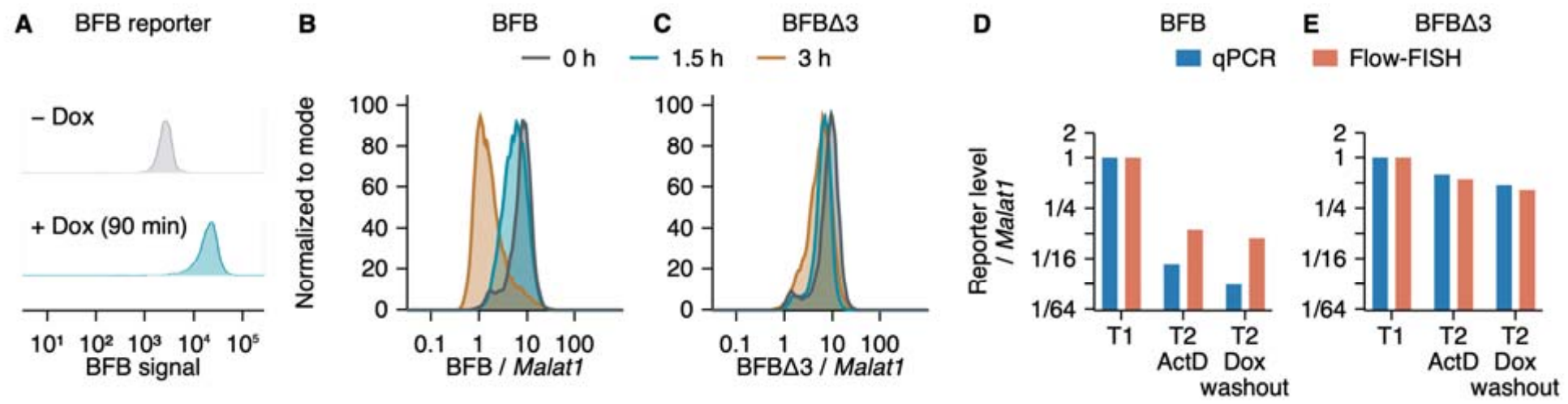
Validation of the Flow-FISH assay. **(A)** Flow-FISH measurements of BFB mRNA with or without 90 min of doxycycline (Dox) induction. Histograms are offset vertically. **(B–C)** Flow-FISH distributions of reporter RNA relative to *Malat1* in separate clones expressing BFB (B) or BFBΔ3 (C) after 90 min of doxycycline induction and 0, 1.5 or 3 h of chase. Histograms are scaled to their peaks. **(D–E)** BFB (D) and BFBΔ3 (E) mRNA measured by RT–qPCR and Flow-FISH after actinomycin D (ActD) addition or doxycycline washout. In each assay, *Malat1*-normalized RNA at 45 min after stimulation (T1) was set to one. T2 was 4 h after stimulation.

**Figure S4.**
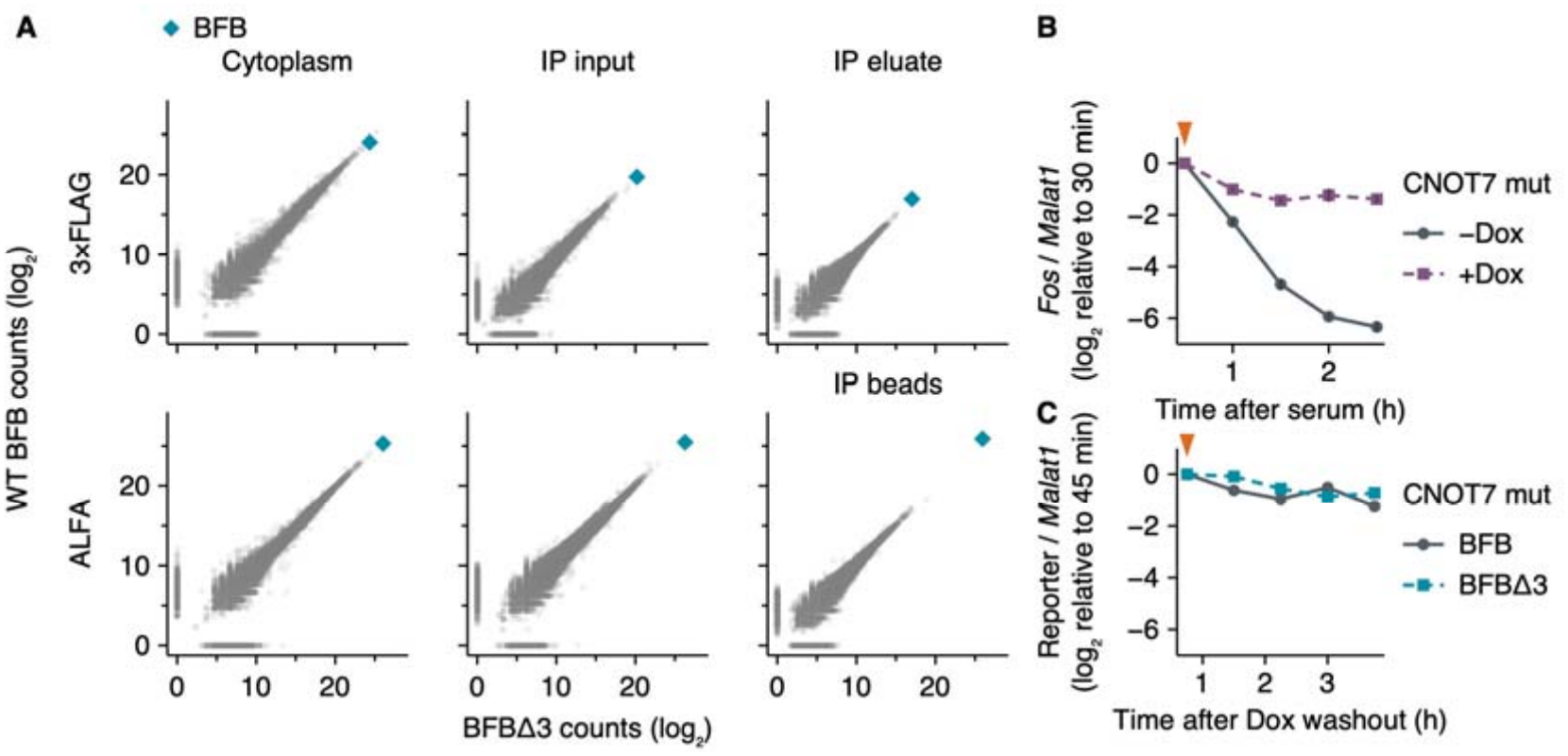
Controls for nascent-chain capture and effects of catalytically inactive CNOT7 on mRNA decay. **(A)** Log_2_ RNA counts for tagged WT BFB (y axis) and BFBΔ3 (x axis) in the cytoplasm, immunoprecipitation (IP) input and captured material. Diamonds mark the reporter. The final fraction is the FLAG-peptide eluate for 3×FLAG and the beads for ALFA. The counts do not establish the fraction of input RNA recovered. **(B)** Endogenous *Fos* RNA with or without doxycycline (Dox) induction of catalytically inactive CNOT7 (CNOT7 mut). Actinomycin D was added 30 min after serum stimulation (arrow). Points show the mean log_2_ fold change in *Malat1*-normalized RNA from the matched 30-min sample. Whiskers show the range (*n* = 2 parallel time courses in one experiment). **(C)** BFB and BFBΔ3 mRNAs after Dox washout in cells expressing CNOT7 mut. Each series shows *Malat1*-normalized RNA relative to the first sample, collected 45 min after washout (arrow).

**Figure S5.**
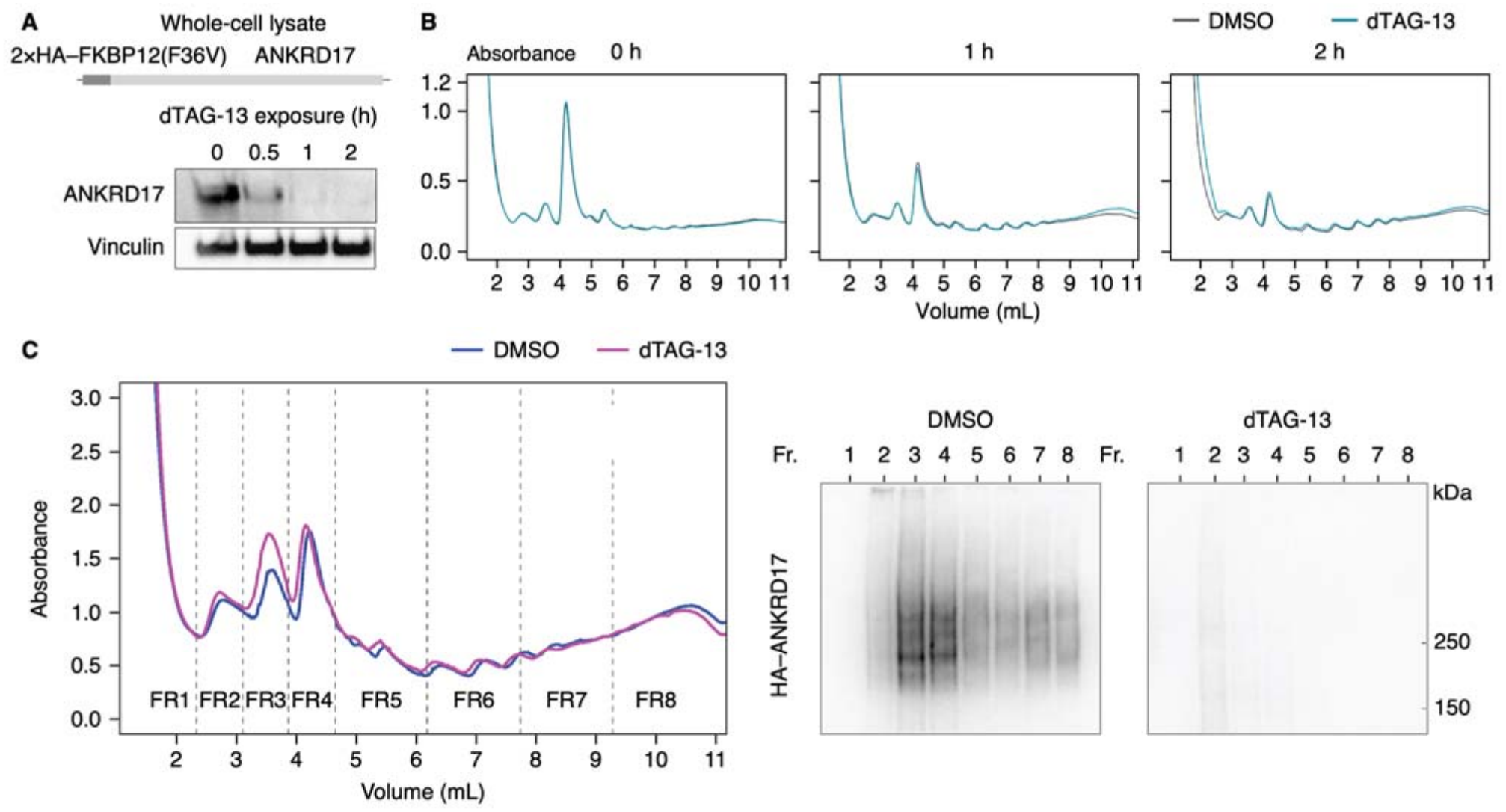
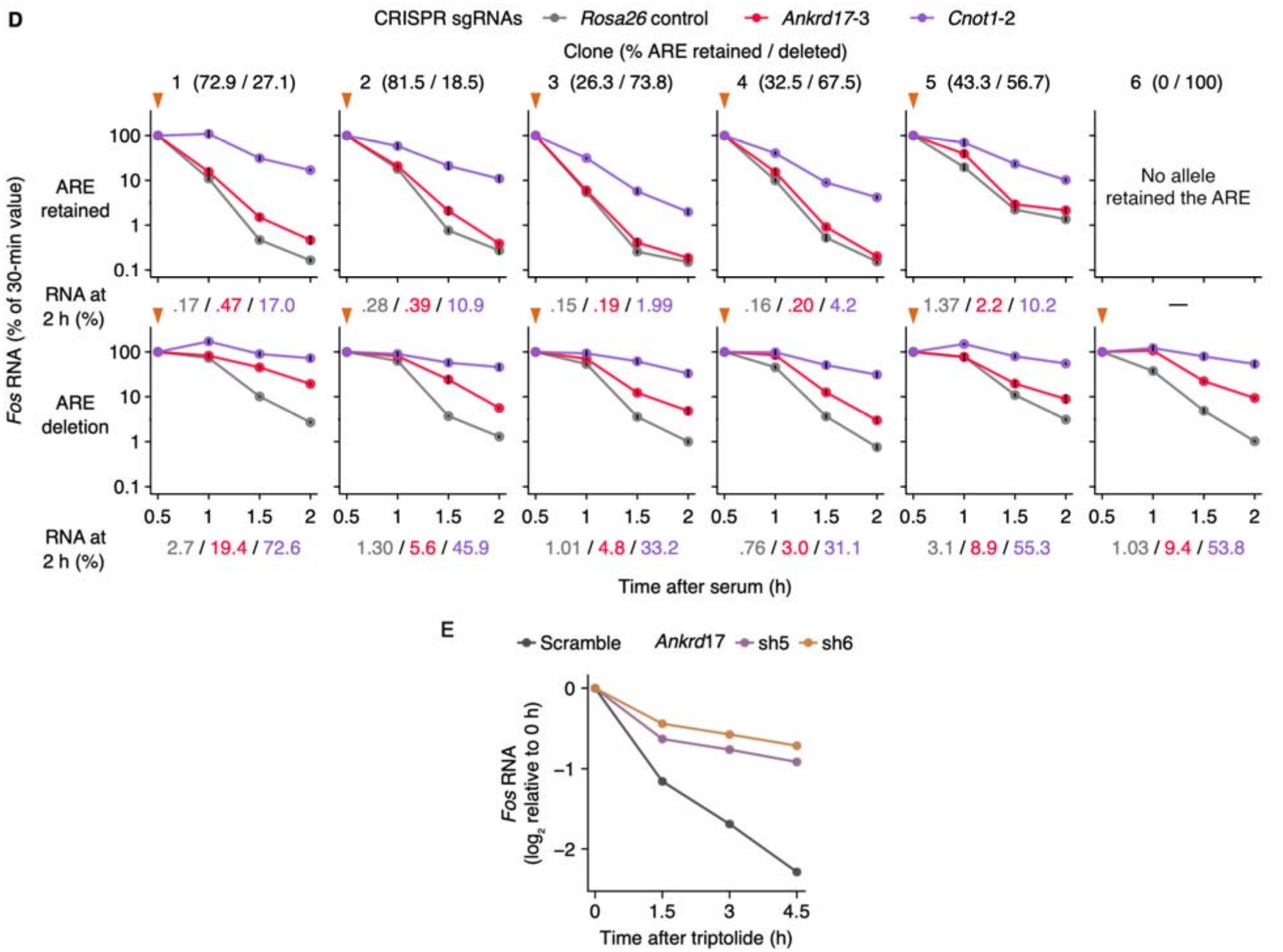
ANKRD17 depletion and the decay of endogenous *Fos* mRNA. **(A)** Depletion of endogenous ANKRD17 bearing an N-terminal 2×HA–FKBP12(F36V) tag in the NIH-3T3 cells used in Fig. 3A. Whole-cell lysates from serum-starved cells exposed to dTAG-13 for the indicated times were immunoblotted for ANKRD17 and vinculin (loading control). **(B)** Polysome profiles at 0, 1 and 2 h after serum stimulation of cells treated with DMSO or dTAG-13. **(C)** (Left) Polysome profiles with dashed lines delimiting fractions 1–8. (Right) Anti-HA immunoblots of the gradient fractions from DMSO- and dTAG-13-treated cells. The first absorbance peak exceeds the plotted range in B and C. **(D)** Allele-selective RT–qPCR of endogenous *Fos* RNA retaining or lacking the AU-rich element (ARE) in the six clones numbered as in Fig. 3C. In addition to the *Rosa26* (control) and *Ankrd17* guides, a guide targeting *Cnot1* served as a positive control expected to stabilize both transcripts. RNA was normalized to *Malat1* and to the value at triptolide addition, 30 min after serum stimulation (orange arrows). Bars show technical SD propagated from duplicate target and reference wells, including baseline uncertainty (*n* = 1 biological replicate per clone, guide and time point). (Above each column) Percentages of informative reads retaining or lacking the ARE, determined by sequencing genomic PCR products spanning the edited *Fos* locus. (Below each plot) Percentage of RNA remaining 90 min after triptolide relative to shutoff, in the order shown in the key. In clone 6, all informative reads carried the deletion (—, no ARE-retaining allele detected). **(E)** Endogenous *Fos* RNA in primary mouse cortical neurons expressing a scrambled shRNA or either of two shRNAs targeting *Ankrd17*. At 10 days in vitro, neurons received KCl for 1 h before triptolide addition. *n* = 1 time course per shRNA. Normalized counts are plotted as log_2_ fold changes from triptolide addition for each shRNA.

**Figure S6.**
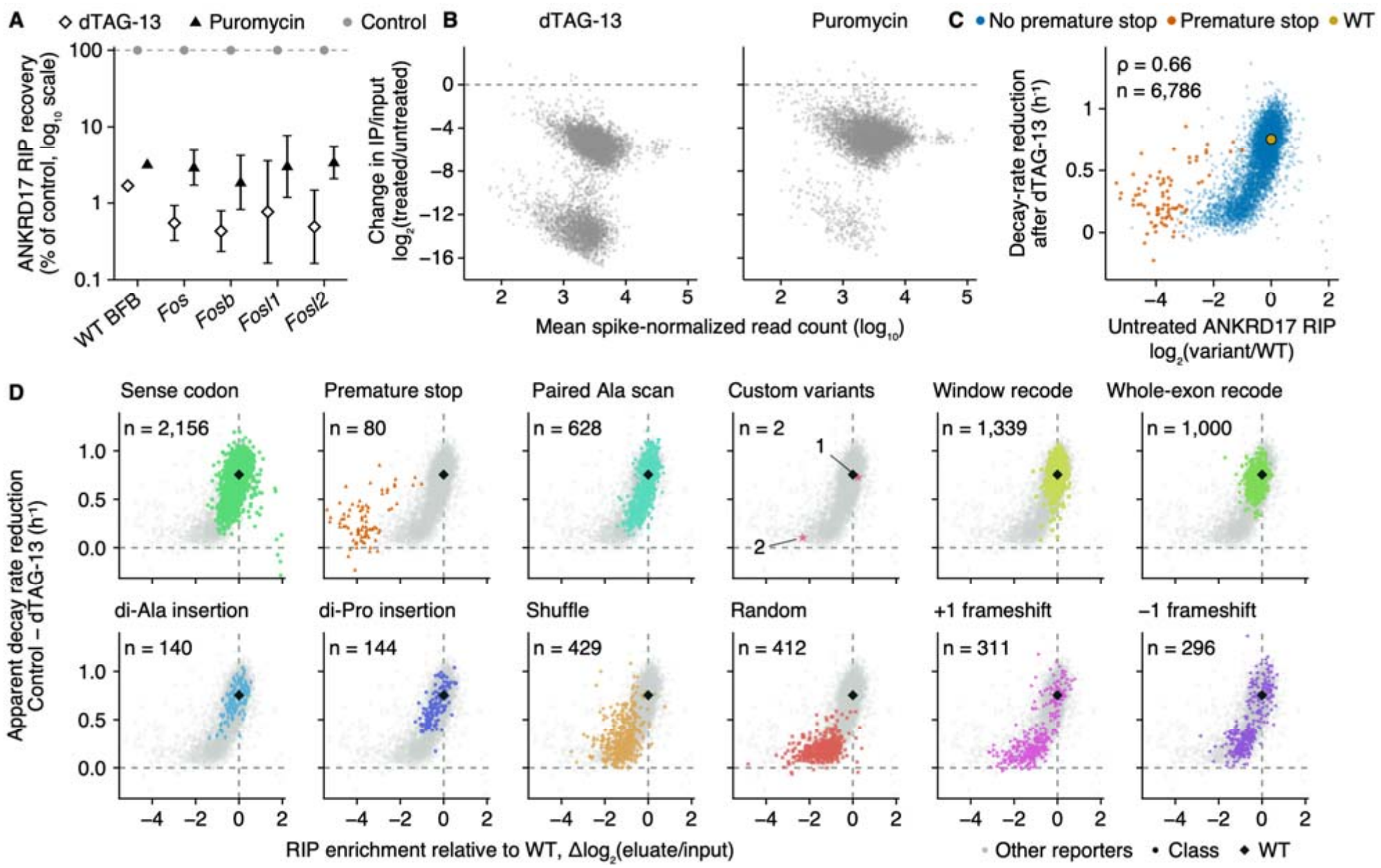
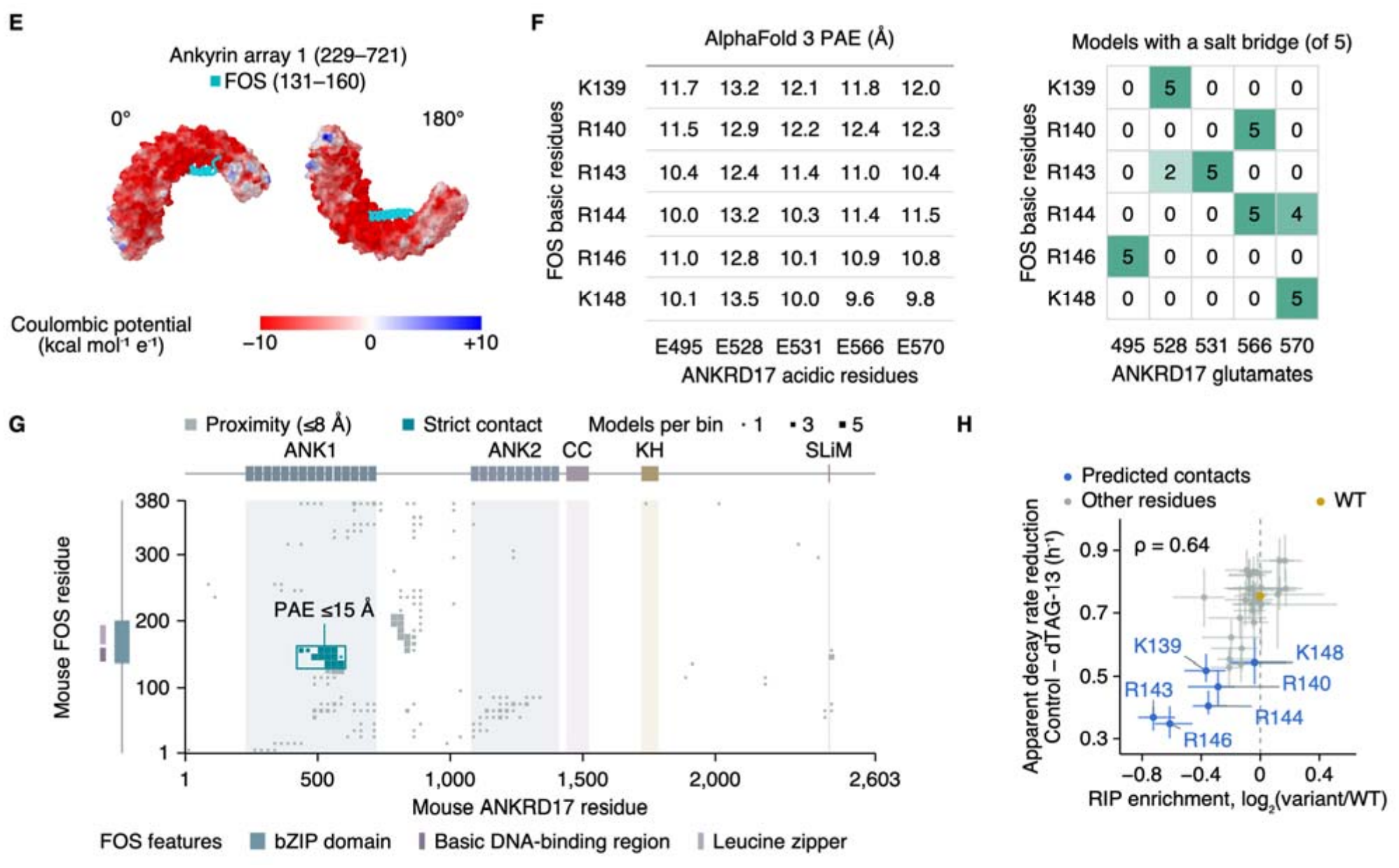
Association of ANKRD17 with translating mRNAs and mutational analysis of the predicted FOS–ANKRD17 interface. **(A)** Recovery of WT BFB and four endogenous *Fos*-family mRNAs in ANKRD17 immunoprecipitates after ANKRD17 depletion with dTAG-13 (open diamonds) or nascent-chain release with puromycin (filled triangles). Spike-normalized IP/input is expressed as a percentage of control (gray circles and dashed line, log_10_ scale). For WT BFB, counts at 1 h after serum stimulation were pooled before spike normalization (*n* = 3 biological replicates per condition). Recovery after dTAG-13 and puromycin was 1.7% and 3.2% of untreated recovery, respectively. For endogenous RNAs, separate native RIP experiments compared dTAG-13 with DMSO (*n* = 3 matched input–eluate pairs per condition) and puromycin with untreated cells (*n* = 2 treated pairs and *n* = 3 untreated pairs). Whiskers show 95% Wald confidence intervals for treatment-by-fraction contrasts. After depletion, each eluate yielded only 18–22 deduplicated *Fos* reads and 5–11 reads per paralog. **(B)** Recovery of *FOS* exon 3 reporters in ANKRD17 immunoprecipitates 1 h after serum stimulation. Spike-normalized IP/input was calculated for each lysate (*n* = 3 biological replicates per condition). (Left) ANKRD17 depletion with dTAG-13. (Right) Nascent-chain release with puromycin. The y axis shows the log_2_ ratio of mean treated to mean untreated recovery. The x axis shows the mean spike-normalized count across input and eluate libraries (log_10_ scale). The dashed line marks equal recovery. Both comparisons include 6,586 108-nt reporters with the expected exon 3–4 junction and sufficient coverage (Methods). Reporters with no treated IP reads (661 after dTAG-13 and 260 after puromycin) contributed zero to the medians and were omitted from the log plots. The lower clusters represent reporters with few reads in treated IPs. Median recovery was 1.1% of untreated recovery after dTAG-13 and 3.4% after puromycin. **(C)** Slowing of RNA decay after ANKRD17 depletion versus untreated ANKRD17 RIP enrichment for 6,786 reporter variants. Mean log_2_ enrichment relative to WT was calculated across 1 and 2 h after serum stimulation. Slowing is the apparent decay rate with dTAG-NEG minus that with dTAG-13 (h^−1^). Rates were fitted to ln(spike-normalized RNA abundance) over 0–3 h after triptolide and averaged (*n* = 2 biological replicates per treatment from one transfected population), as in Fig. 4B. The 80 variants with a premature stop codon are shown in orange, the other variants in blue and the separate WT reference in gold. Spearman’s ρ = 0.66 across variants. **(D)** Each plot highlights one of 12 overlapping design classes in C. Other reporters are gray. Diamonds mark WT. Custom variant 1 swaps the lysine and arginine stretches. Variant 2 is the reverse complement. **(E)** Opposing views of the predicted complex of the first ANKRD17 ankyrin-repeat array (residues 229–721) and FOS (residues 131–160, cyan). The ANKRD17 surface is colored by calculated Coulombic potential. **(F)** (Left) Predicted aligned error (PAE, Å) for pairs of basic FOS and acidic ANKRD17 residues in E. Each cell gives the larger of the two directional values. Lower values indicate greater confidence in relative position. (Right) Number of the five models in which the same residue pair met both the strict contact criteria in G and the salt-bridge criterion (side-chain N–O distance ≤4 Å). **(G)** Predicted contacts between full-length mouse ANKRD17 and FOS in five AlphaFold 3 models. For each pair of windows (25 ANKRD17 and 10 FOS residues), square area shows how many models met each criterion. Residue pairs with Cβ separations ≤8 Å (Cα for glycine) are shown in gray. Strict contacts (teal) required a heavy-atom distance ≤5 Å, mean pLDDT ≥50 for each residue and PAE ≤15 Å in both directions. The box encloses all 13 bins with strict contacts between FOS residues 131–160 and the first ankyrin-repeat array. The FOS basic leucine zipper (bZIP) spans residues 137–200 and includes the basic DNA-binding domain (139–159) and leucine zipper (165–193). In mouse ANKRD17 (Q99NH0), repeats in the two ankyrin-repeat arrays (ANK1 and ANK2) are shown in blue. CC, KH and SLiM mark the coiled coil, KH domain and PIGTER motif (2,426–2,431), respectively. **(H)** Median RIP enrichment and slowing of decay from C by FOS position. Excluding variants encoding lysine or arginine at the substituted position left 1,880 of 2,156 sense-codon variants. Bars span the interquartile ranges across eligible codons at each position. The six predicted contact residues in Fig. 4D are shown in blue, the other positions in gray and WT in gold. Across the 36 medians, Pearson’s *r* = 0.79 and Spearman’s ρ = 0.64.

**Figure S7.**
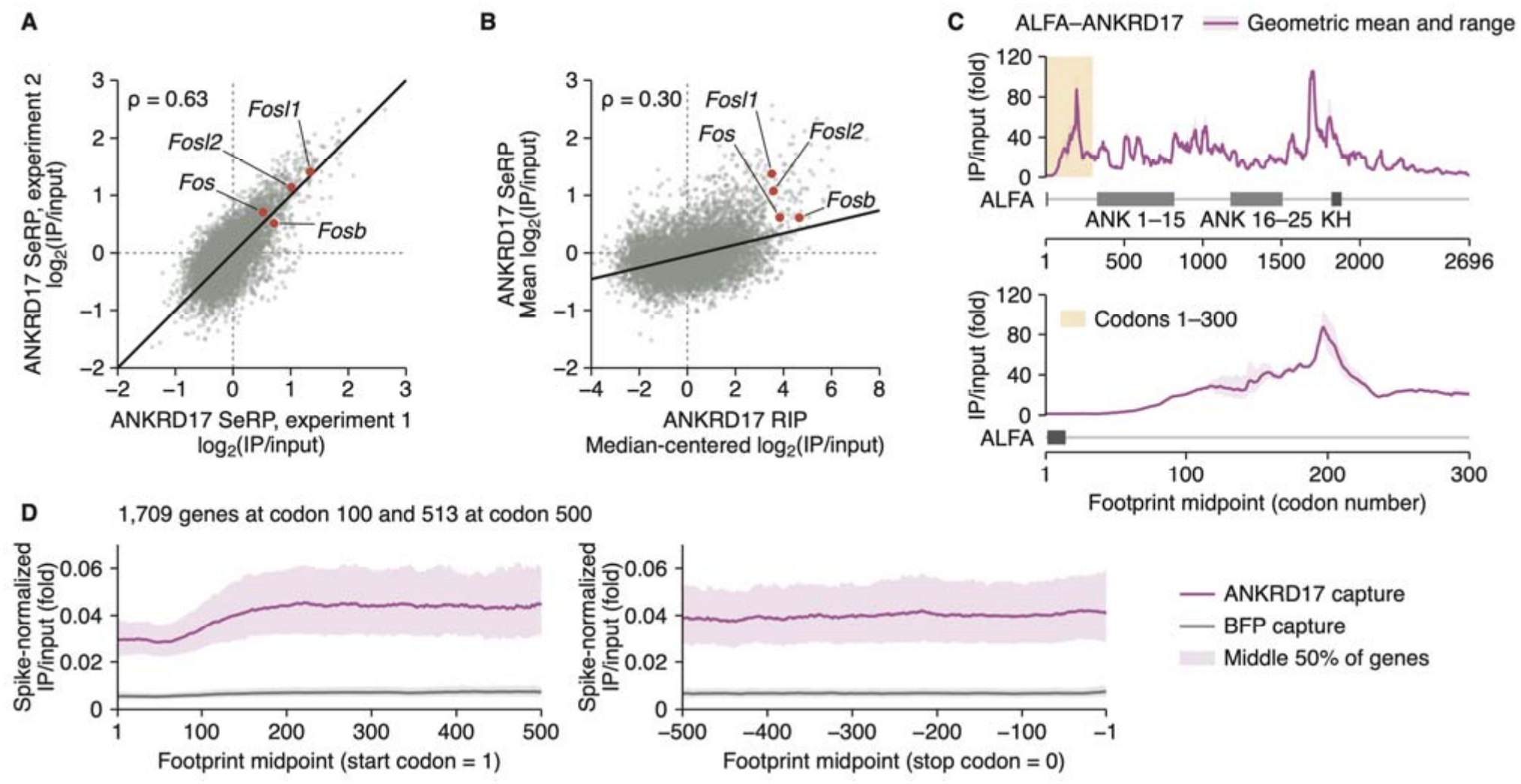
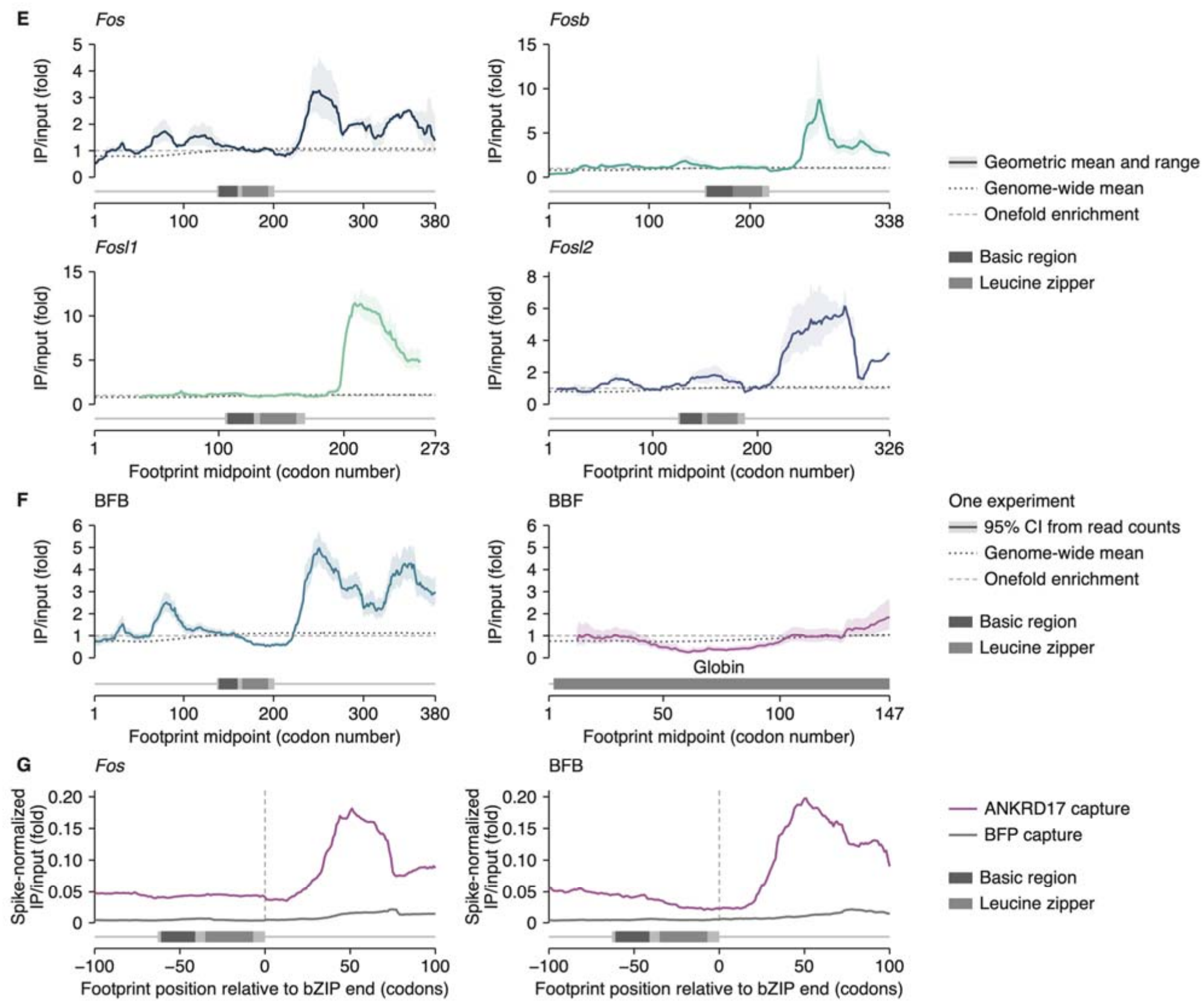
Selective profiling of ribosomes associated with ANKRD17. **(A)** Log_2_ enrichment of ribosome footprints in ANKRD17 immunoprecipitates relative to input in two selective ribosome profiling (SeRP) experiments. Each point represents one of 7,008 genes. The diagonal marks equal enrichment. **(B)** Mean log_2_ SeRP enrichment versus median-centered log_2_ enrichment in native ANKRD17 RNA immunoprecipitation (RIP) across 6,965 genes. The line shows the least-squares fit. In A and B, the four *Fos*-family genes are shown in red and ρ denotes Spearman’s rank correlation coefficient. **(C)** (Top) Footprint enrichment along the mRNA encoding ALFA-tagged human ANKRD17. (Bottom) Expanded view of codons 1–300 (gold). In C and E, curves and bands show the geometric mean and range at each position (*n* = 2 biological replicates). **(D)** Spike-normalized footprint recovery in ANKRD17 and BFP captures. (Left) Profiles aligned at the start codon. (Right) Profiles aligned at the stop codon. Lines and shading show the geometric mean and interquartile range across genes at each position. **(E)** ANKRD17 enrichment along the coding regions of the four endogenous *Fos*-family mRNAs. The basic DNA-binding domain (dark gray) and leucine zipper (light gray) are positioned approximately in FOSL2. **(F)** ANKRD17 enrichment along BFB and BBF mRNAs (*n* = 1 biological replicate). Shading shows pointwise 95% confidence intervals from IP and input footprint counts in each 31-codon window. In E and F, dotted curves show the genome-wide geometric mean at each position and dashed lines mark onefold enrichment. **(G)** Spike-normalized recovery of *Fos* and BFB footprints in ANKRD17 and BFP captures, aligned at the last bZIP codon (dashed line). D, F and G show experiment 2. Positions in C–G are footprint midpoints.

**Figure S8.**
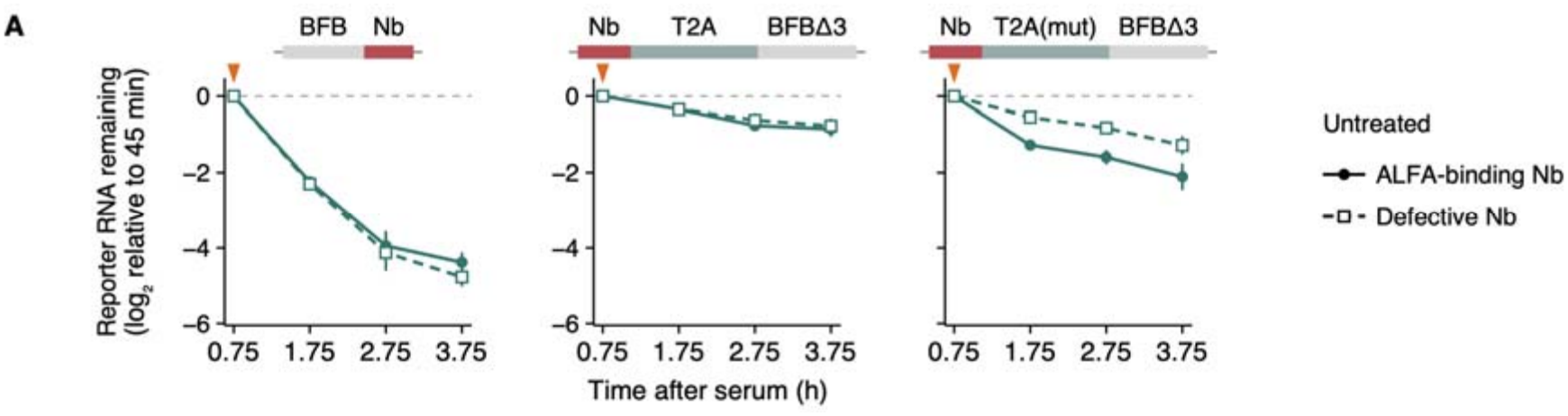
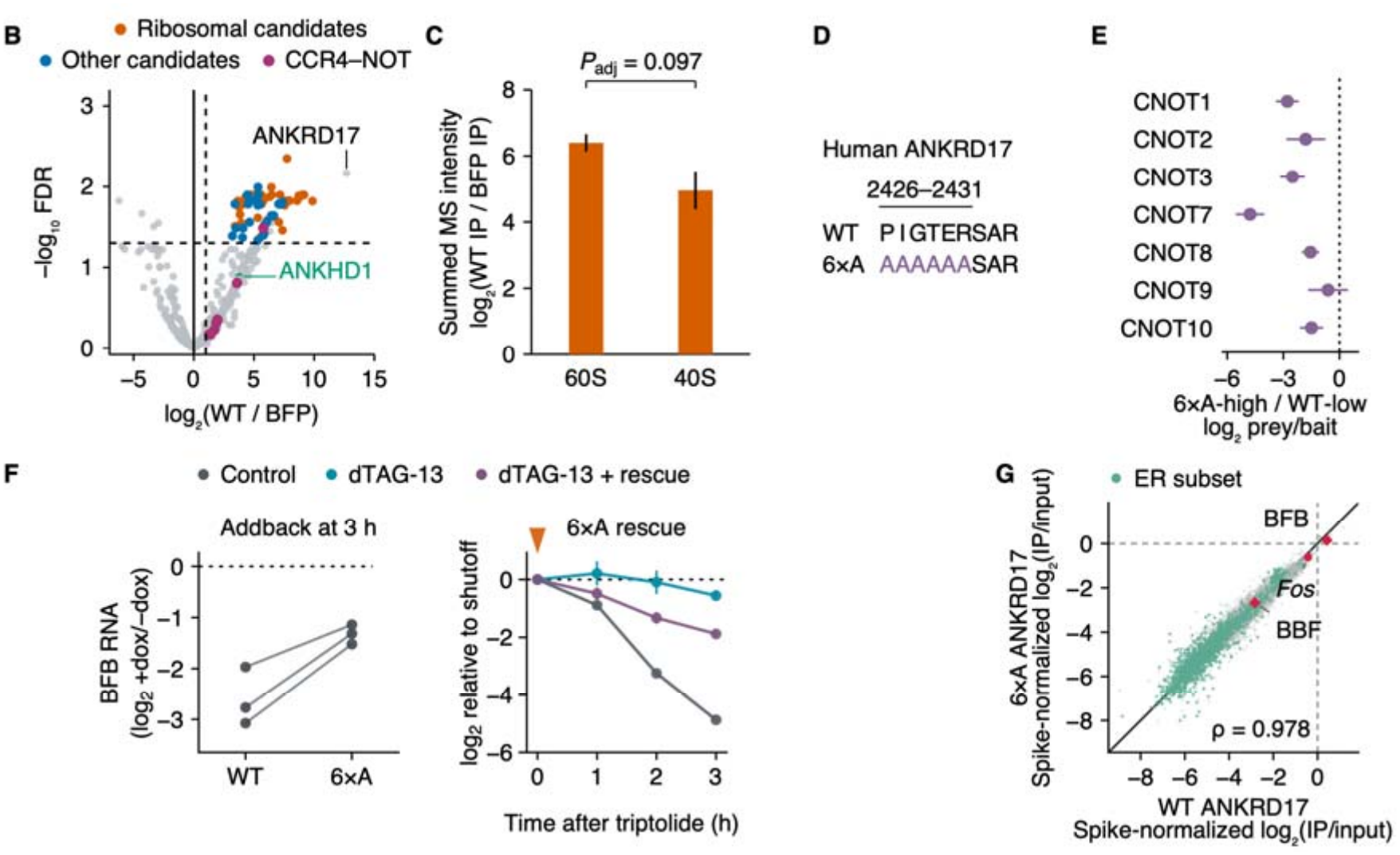
Nascent-chain tethering and the association of ANKRD17 with CCR4–NOT. **(A)** Reporter RNA in cells expressing ALFA-tagged ANKRD17. Each reporter carried an ALFA-binding or binding-defective nanobody, C-terminal in BFB and N-terminal in BFBΔ3. In BFBΔ3, T2A or T2A(mut) separated the nanobody and reporter coding sequences. T2A(mut) carries a GP→AA substitution at the ribosome-skipping junction. Orange arrows mark triptolide addition 45 min after serum stimulation. Reporter RNA at 0.75, 1.75, 2.75 and 3.75 h after serum stimulation was normalized to *Malat1* and each series’ 45-min sample. Points and bars show mean log_2_ RNA remaining and SEM (*n* = 3 biological replicates). These controls were performed separately from the chases in Fig. 5C. **(B)** Proteins recovered with WT ALFA–ANKRD17 versus BFP–ALFA (*n* = 3 eluates per group). Of 629 entries, 74 showed greater recovery with WT at FDR < 0.05 in the four-group analysis and < 0.10 in the WT–BFP comparison. No protein met FDR < 0.05 in the two-group fit. Dashed lines mark twofold enrichment and four-group FDR = 0.05. Colors distinguish ribosomal and other candidates and highlight ANKHD1 and seven CCR4–NOT subunits, some of which did not meet both FDR criteria. **(C)** Cytosolic ribosomal proteins recovered in B. Bars show the difference in mean log_2_ summed MS intensity (WT minus BFP, ± SE) for 45 detected 60S and 33 detected 40S proteins. The log_2_ 60S:40S intensity ratios per eluate were compared by a two-sided Welch *t* test (2.72-fold higher with WT, *P* = 0.024, Benjamini–Hochberg adjusted *P* = 0.097 across four subunit-ratio contrasts). **(D)** The 6×A mutant replaces the PIGTER short linear motif (SLiM, residues 2,426–2,431) in full-length human ANKRD17 with six alanines and retains the adjacent SAR sequence (2,432–2,434). **(E)** CCR4–NOT recovery per unit of ANKRD17 bait in high-expression 6×A versus low-expression WT cells. Points and bars show log_2_ fold changes in prey/bait ratio and one standard error (*n* = 3 eluates per group). Induction differed and 6×A bait recovery was 5.8-fold higher. None of the seven subunits met the 5% FDR threshold. Only one high-expression mutant eluate yielded CNOT7. **(F)** WT and 6×A ANKRD17 addback in rescue lines sorted for high mCherry fluorescence. (Left) Log_2_ ratio of BFB mRNA remaining 3 h after triptolide with dTAG-13 plus doxycycline to that with dTAG-13 alone. Lines connect the three matched harvests. The WT values are from Fig. 3B. (Right) BFB mRNA in the 6×A line after triptolide (orange arrow). For both plots, BFB mRNA was normalized to *Malat1* and its level at shutoff in each harvest and condition. For the 6×A time course, points and bars show the mean and SEM of log_2_ relative abundance (*n* = 3 biological replicates). Control cultures received neither dTAG-13 nor doxycycline. **(G)** RNA enrichment with ALFA-tagged WT or 6×A ANKRD17 in *Ankhd1*-knockout cells pretreated with dTAG-13. Matched inputs and eluates were compared (*n* = 3 biological replicates per construct). Enrichment was normalized to the luciferase spike, accounting for the amount added to each fraction. Spearman’s ρ includes 11,014 mouse genes that met the input-coverage threshold in both groups. Green marks the 1,803 genes in the ER subset defined as in Fig. 6C. The red circle marks *Fos*. Red diamonds mark BFB and BBF, excluded from the correlation. The diagonal marks equal enrichment.

**Figure S9.**
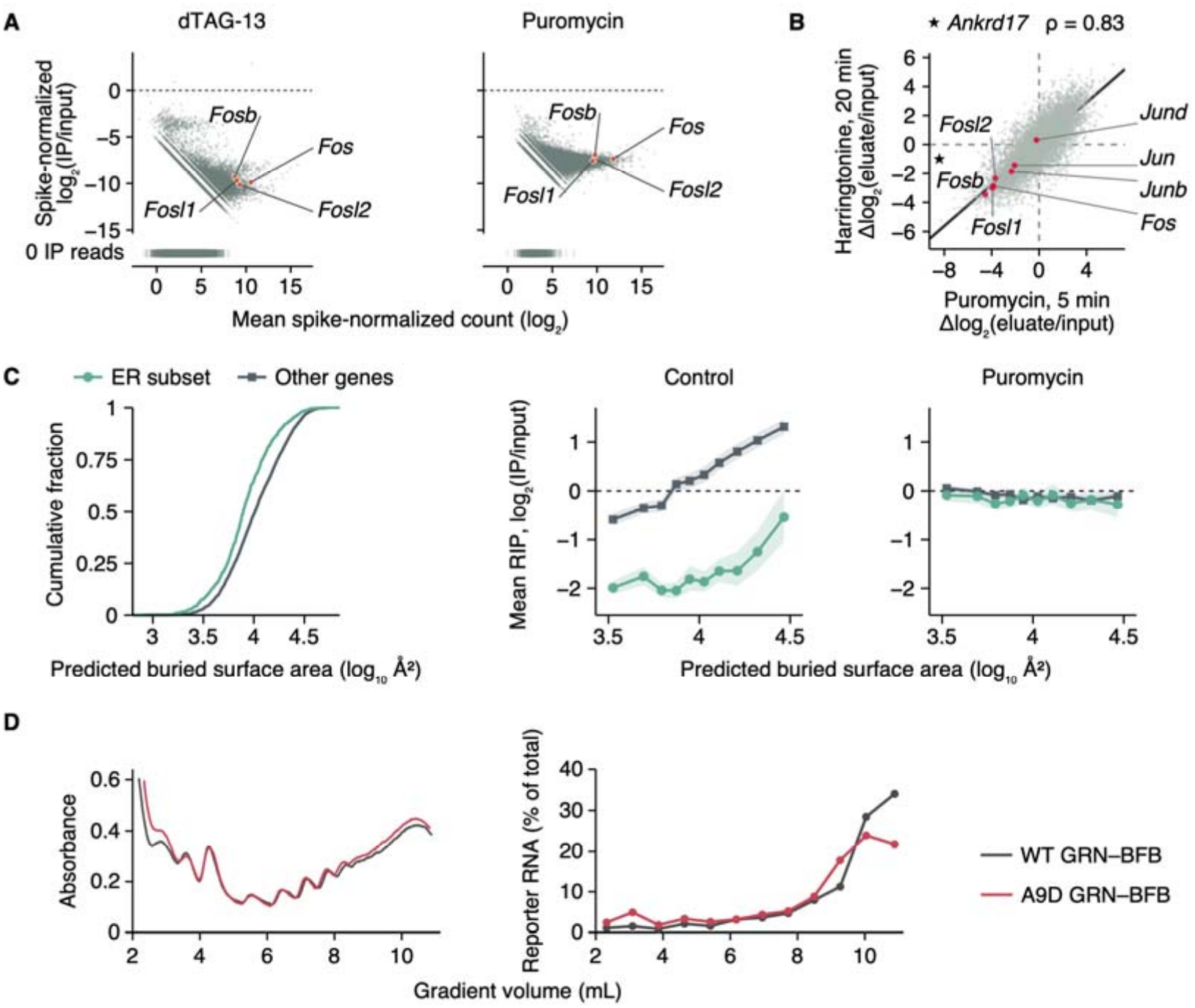
ER targeting and mRNA recovery with ANKRD17. **(A)** Native ANKRD17 RIP. (Left) dTAG-13 (*n* = 3 input–eluate pairs). (Right) Puromycin (*n* = 2 input–eluate pairs). Each point represents one mouse gene. The axes show the ratio of mean IP to mean input (*y*) and the mean count across libraries (*x*) within each treatment, both on a log_2_ scale. Counts were normalized to the luciferase spike and expressed per 10,000 spike reads. Strips mark genes with no IP reads (4,166 of 13,441 after dTAG-13 and 946 of 12,595 after puromycin). *Fos*, *Fosb*, *Fosl1* and *Fosl2* are shown in red. **(B)** Changes in native ALFA–ANKRD17 RIP enrichment after 20 min of harringtonine or 5 min of puromycin, relative to a shared untreated control. The puromycin samples are those in A. Both log_2_(IP/input) contrasts use standard DESeq2 normalization. The line shows the linear fit across 12,595 genes. Red marks *Fos*- and *Jun*-family transcripts, and the star marks *Ankrd17*. Spearman’s ρ = 0.825 and Pearson’s *r*^2^ = 0.676. **(C)** (Left) Cumulative distributions of the predicted buried surface area between ANKRD17 and each of 760 ER-targeted proteins (green, as in Fig. 6B,C) and 3,296 other proteins (gray). All 4,056 had measurements in both conditions. (Center) Mean ANKRD17 RIP enrichment for the same mRNAs in control cells. (Right) Enrichment after puromycin treatment. As in Fig. 6B, control enrichment was averaged across the DMSO-treated and untreated samples. Points show group means within each decile of predicted interface size, plotted at the median for that decile. Shading indicates 95% bootstrap confidence intervals for the means. **(D)** Polysome profiles of cells expressing GRN–BFB with the WT or A9D progranulin signal peptide. (Left) Absorbance versus gradient volume. (Right) Percentage of recovered reporter RNA in each of 12 fractions versus gradient volume. The gradients were collected separately from the chases in Fig. 6F.

**Supplementary Note S1.**
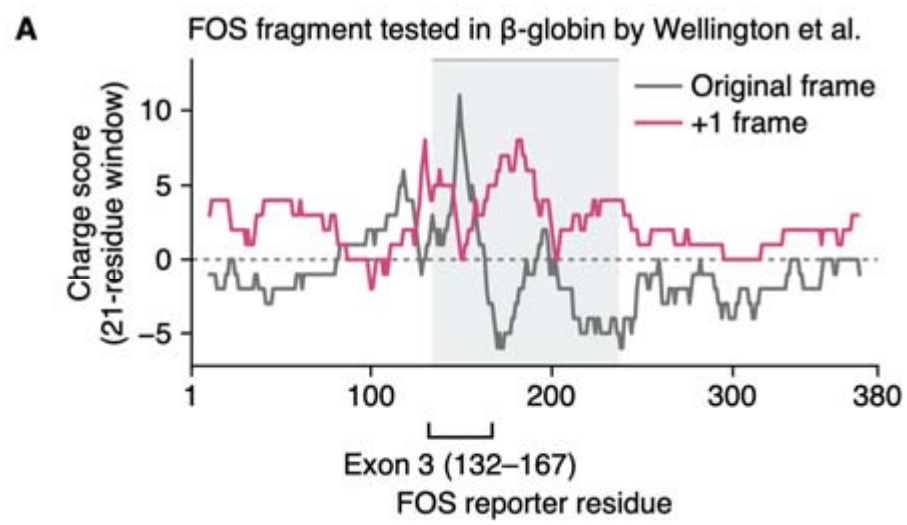
The +1 frameshift in the original *FOS* reporter creates a new cluster of basic residues. **(A)** Charge profiles of the predicted proteins encoded by the original-frame (BFB*) and +1-frame (BFBfs) reporters of Wellington et al. [16]. Both sequences were reconstructed from the published mutations and reporter junction. Each centered 21-residue window scores +1 per Lys or Arg and −1 per Asp or Glu. Shading marks the interior of the *FOS* fragment tested in β-globin reporters (residues 134–237). The bracket marks exon 3 in the original frame (132–167). The frameshift changed the score from +11 to +1 for residues 139–159 and from −3 to +8 for residues 171–191.

